# Learning each cell’s fate from unpaired single-cell snapshots with a self-coupled generative model

**DOI:** 10.64898/2026.12.20.775667

**Authors:** Mufan Qiu, Ruichen Zhang, Yinuo Xu, Konstantinos Tsingas, Genhui Zheng, Yuhang Chen, Ying Ding, Qi Long, Tianlong Chen

## Abstract

Predicting cell fate is central to biology, yet sequencing destroys cells, leaving unpaired snapshots. Generative models match populations, which stay unchanged when cells swap predicted futures, so population objectives do not identify individual cell fates. Here we introduce scCouple, a generative model whose learned dynamics take noise as input so one cell’s samples branch across fates in one step. To train it without lineage barcodes, self-coupling matches the model’s own samples to observed later cells and retrains the generator on the resulting per-cell targets. In lineage-traced haematopoiesis, equally accurate population models differed in per-cell information, and self-coupling raised calibrated information gain from −0.011 to 0.133 nats (published generative models, at most 0.067). For unseen progenitors in this cohort, scCouple followed clonal fate bias more closely than published generative models and Waddington-OT (correlation, 0.53–0.59 versus 0.29–0.38). On an independent haematopoietic cohort excluded from pretraining, scCouple surpassed every published generative model by 0.104–0.147 nats while avoiding their 83–100% single-fate collapse across all three cohorts. Predicted fate bias matched clonal gene rankings best across all external baselines (rank correlation, 0.72 versus 0.41–0.56), and in silico perturbations of all seven transcription factors with experimentally established roles shifted predicted fate bias in the established directions. Across nine time courses, pretrained scCouple predicted held-out cells at observed time points with energy distances 6- to 44-fold below the best published model. A small adapter on a frozen backbone pretrained mostly on mouse time courses surpassed the best fully trained published models on human islets and zebrafish embryos. Learning per-cell targets from unpaired snapshots could extend single-cell fate mapping to systems that cannot be barcoded.

---

Predicting which future transcriptional state and fate an individual cell will adopt is central to lineage studies and efforts to redirect differentiation^1,2^. Clonal tracking shows, for example, that whether a haematopoietic progenitor produces neutrophils, monocytes or both is partly encoded in its transcriptome before visible commitment^3^. Single-cell RNA sequencing profiles cell states at scale, yet because measurement destroys each cell, a time course consists of unpaired snapshots. Generative models of cell dynamics learn from such snapshots to map a cell’s state and an elapsed time to a distribution of future states, using neural differential equations^4–8^, learned potentials^9^ or flow matching^10–13^. These models are trained to match observed populations and are ranked by the distance between predicted and observed populations^10,14^.

Populations, however, do not record which cell became which, that is, the coupling between time points. Exchanging the predicted futures of two cells leaves the pooled predictions, and hence every marginal population-matching objective and score, unchanged (Fig. 1a). A model can thus match each later population closely while sending individual cells to the wrong fates. Consistent with this known limit of snapshot inference^15,16^, a recent benchmark found that methods with high forecast accuracy often had low lineage fidelity^17^. Lineage barcodes, heritable sequences shared by one cell’s descendants, directly record this coupling, as in LARRY for haematopoiesis^3^ and CellTag-multi for reprogramming^18^, and can be combined with expression to align cells across time points^19^. Yet they require engineered cells and exist for far fewer systems than unlabelled time courses do. A model that learns where each cell goes from unlabelled snapshots could be applied far more widely, and barcoded systems with their barcodes withheld from training can test it.

Existing snapshot methods handle the missing coupling in two ways (Supplementary Table 1). Optimal-transport methods such as Waddington-OT (WOT) and moscot couple the observed cells of consecutive time points^20,21^, and CellRank 2 computes fate probabilities from such couplings^22^. These couplings describe only the cells they were computed on; neural optimal-transport models extend them to unseen cells between unpaired conditions^23,24^. Generative models of dynamics can likewise predict unseen cells across time courses, and several, along with other trajectory methods, have been scored against LARRY’s clonal fates^4,6,7,25,26^. Still, their objectives either compare pooled populations or fix transitions by minibatch optimal transport^10,11^, rather than updating per-cell targets against observed populations. Schemes that alternate between couplings and learned dynamics offer a route towards such targets, yet they have not been tested against lineage barcodes^27,28^.

In parallel, pretraining has advanced single-cell representation learning^29–36^, perturbation prediction^37–42^, inferred-trajectory modelling^43^ and general spatiotemporal forecasting^44^. Pretraining generative dynamics directly on measured single-cell time courses and testing whether those dynamics transfer across biological systems, however, remain largely unexplored.

Here we introduce scCouple, a generative model of cell dynamics that learns per-cell information from unlabelled time courses. Its stochastic generator takes noise as an input to the learned dynamics, so that one step can branch a single cell’s predicted futures across several fates. To train it, self-coupling projects the model’s own samples onto observed later cells by unbalanced optimal transport and trains a new model on the resulting per-cell targets without lineage barcodes. A shared count-splitting encoder supplies denoised cell states for scCouple and the compared methods, and the dynamics can be pretrained on other studies’ time courses before fine-tuning.

We tested per-cell fate predictions against lineage barcodes withheld from training across three barcoded systems spanning haematopoiesis and fibroblast reprogramming (including an independent haematopoietic cohort excluded from pretraining), introducing an evaluation protocol that combines an information-gain score with a shuffle control to isolate what a prediction knows about its own cell. In LARRY haematopoiesis, self-coupling supplied per-cell information gain beyond the population composition where training on the population objective alone failed, and enabled scCouple to follow clonal fate bias more closely than published generative models and WOT. It also added per-cell information in fibroblast reprogramming. We further found that scCouple consistently predicted cell populations on nine time courses more accurately than five published models, and its frozen pretrained dynamics transferred through a small adapter.

## Results

### Overview of scCouple

scCouple maps a cell’s state *z* and an elapsed time Δ to samples of its future states in a single step (Fig. 1), combining a stochastic generator with self-coupling on states from a count-splitting encoder (Fig. 1b–d). In the stochastic generator (Fig. 1b), a transformer^45^ maps *z*, Δ and a noise sample *ε* to a potential *U* and a low-rank rotation *S*. The drift is the negative gradient of *U* plus the rotation^46^. Because each *ε* shapes its own potential, the samples of one cell can descend into different wells within a single step (Methods).

**Fig. 1.**
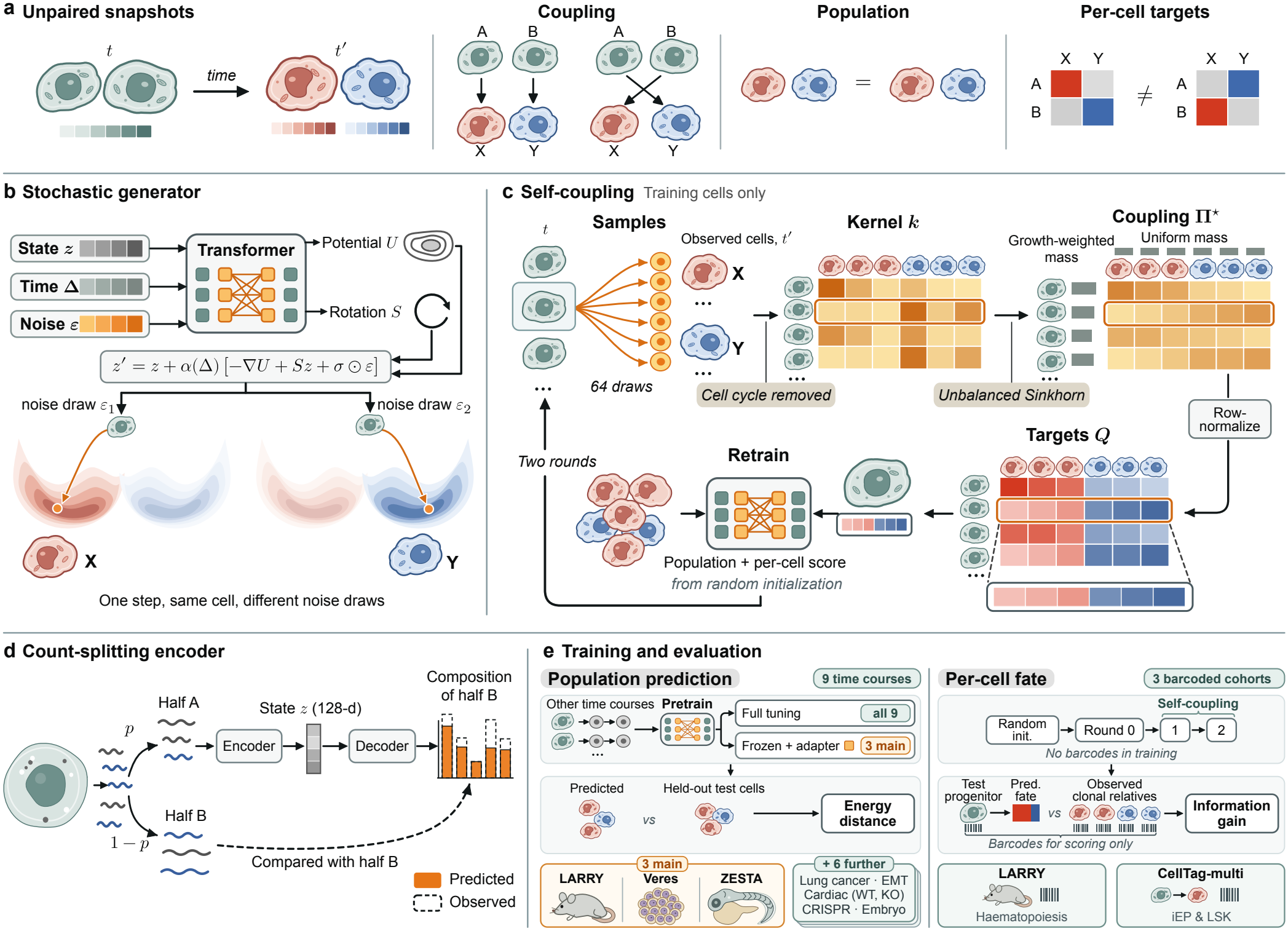
scCouple learns where each cell goes from unpaired snapshots. **a**, Cells profiled at *t* and *t*′ are unpaired. Two opposite couplings of progenitors A and B to fates X (red) and Y (blue) give the same population, so a population objective scores them equally, whereas their per-cell targets (matrices) differ. **b**, In the stochastic generator, a transformer maps the state *z*, the elapsed time Δ and a noise sample *ε* to a potential *U* and a low-rank rotation *S*, which give the next state *z*′ (box; *α*(Δ), a time gate; *σ*, a noise scale). Landscapes for two noise samples favour different wells (pale, the unfavoured well), so one cell’s samples reach both in one step. **c**, In self-coupling, each training cell’s 64 samples define a kernel *k* to the observed later cells, with the cell-cycle component removed; unbalanced Sinkhorn projects it onto growth-weighted source and uniform target masses (grey bars). The normalized rows of the coupling Π^⋆^ are the targets *Q* for retraining from random initialization on the population objective plus a per-cell score, for two rounds. Test cells never enter the training projection. **d**, Count splitting sends each molecule to half A with probability *p*, otherwise to half B. The encoder takes half A and the decoder predicts half B’s composition (orange bars; outlines, observed), so the state *z* encodes denoised expression. **e**, The population configuration pretrains dynamics on other time courses and fine-tunes them on the population objective across nine time courses (full tuning on all nine: LARRY, Veres, ZESTA and six further; frozen backbone with an orange adapter on the three main), scored by energy distance to held-out test cells. The per-cell fate configuration follows round 0 (random initialization, population objective) with two rounds of self-coupling without barcodes, scored by information gain over population composition on three barcoded cohorts (LARRY haematopoiesis, CellTag-multi fibroblast reprogramming to induced endoderm progenitors (iEP) and an independent CellTag-multi Lin^−^Sca-1^+^c-Kit^+^ (LSK) haematopoiesis cohort excluded from pretraining); barcodes never enter training.

Self-coupling derives a target distribution for each training cell from the model’s own samples without barcodes (Fig. 1c). We first train a model on the population objective alone and call it round 0. Each training cell’s samples are first scored by proximity to observed later cells after cell-cycle regression, which removes cell-cycle variation that can mask differentiation^47,48^. An unbalanced Sinkhorn projection^49^ then rebalances these weights so that each early cell contributes according to its expression-estimated growth rate and every observed later cell is matched roughly equally. Each early cell’s resulting distribution over later cells becomes its per-cell training target, combining the model’s shared dynamics with the observed populations. Retraining from random initialization on the population objective plus a per-cell score against these targets gives round 1, and repeating the step on round 1’s samples gives round 2, with every setting chosen without barcodes (Methods).

A frozen count-splitting encoder supplies the states for scCouple and every baseline retrained or fitted in this study (Fig. 1d). The encoder takes a random fraction of a cell’s molecules, and the decoder predicts the composition of the remainder. Because the two splits are independent measurements of the same cell, *z* encodes denoised expression^50,51^, giving more accurate nearest-neighbour annotation than three other encoders across sequencing depths down to 100 molecules per cell (Extended Data Fig. 1a).

We evaluated scCouple on two tasks (Fig. 1e). For population prediction across nine time courses, we fine-tuned pretrained dynamics (Extended Data Table 1) on the population objective alone, using full tuning on all nine or a small adapter on the three main time courses. We scored these predictions against held-out test cells by energy distance^52^. For per-cell fate on three barcoded systems (LARRY haematopoiesis, CellTag-multi fibroblast reprogramming and an independent CellTag-multi Lin^−^Sca-1^+^c-Kit^+^ (LSK) haematopoiesis cohort excluded from pretraining; Supplementary Fig. 1), we trained round 0 and two rounds of self-coupling from random initialization to isolate self-coupling’s effect, while also testing a pretrained start (Fig. 5b). We scored each round against the clonal relatives of test progenitors. All test progenitors and their clones were excluded from training, checkpoint selection and training projections, so every trained model predicted unseen progenitors from their states alone.

### scCouple accurately predicts cell populations on nine time courses

Only a model that fits populations well can show what that fit leaves out, so we first assessed population prediction at observed time points, generating every later time point from the test cells of the first. The main benchmark comprised three time courses: mouse haematopoietic progenitors in culture (LARRY)^3^, human stem-cell-derived islets (Veres)^53^ and zebrafish embryo sections (ZESTA)^54^. Training included disjoint cells from all time points, so this benchmark tests generalization to unseen cells. We retrained five published models on the same encoder states (Supplementary Table 2): two neural differential equation models, PI-SDE^5^ and PRESCIENT^4^, and three flow-matching models, WFR-MFM^12^, OT-MFM^11^ and OT-CFM^10^. On all three, scCouple (pretrained) substantially reduced test energy distance 16- to 22-fold relative to the best published model (Fig. 2a).

**Fig. 2.**
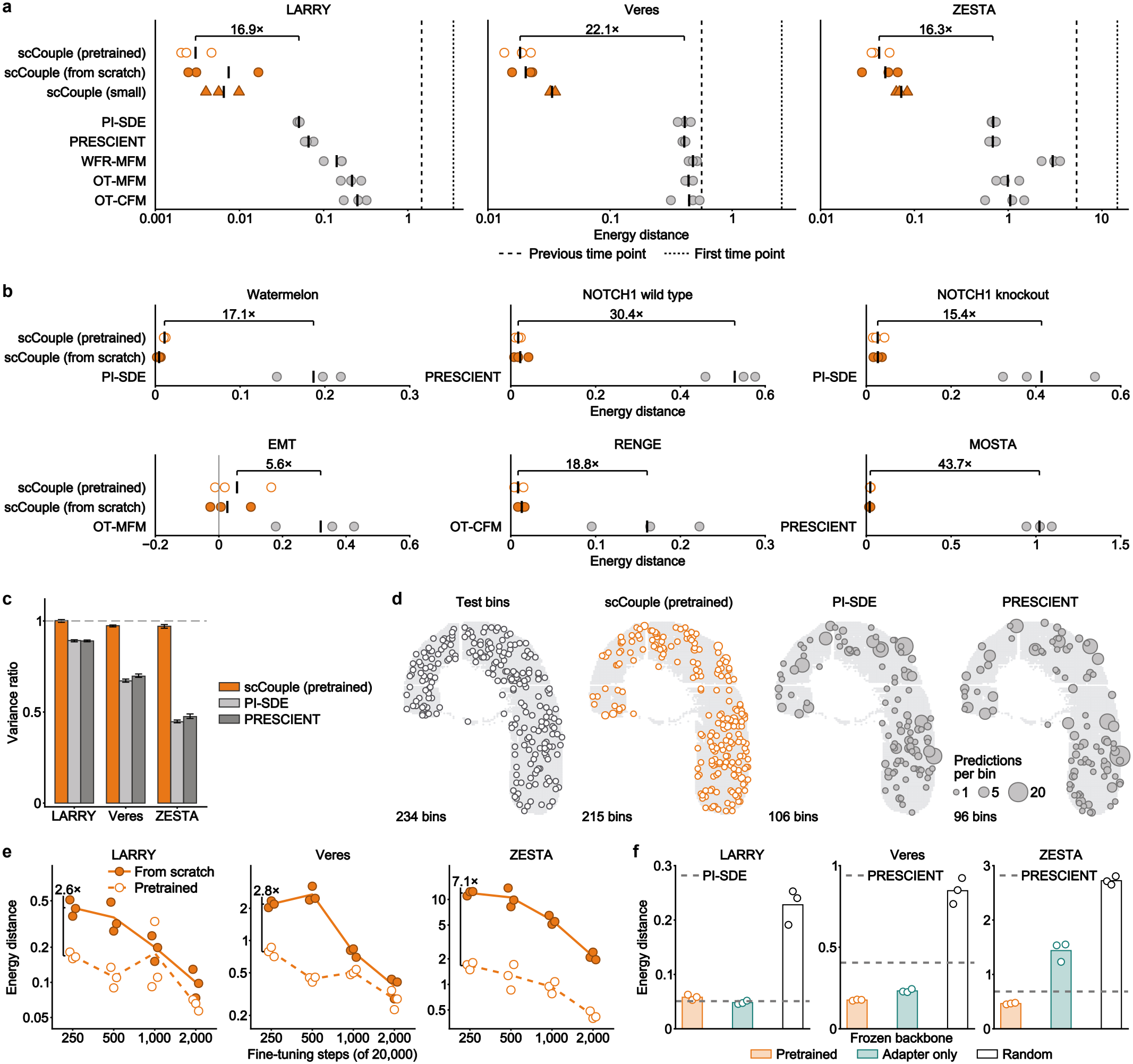
scCouple accurately predicts cell populations on nine time courses. **a**–**f**, Each later time point is predicted from the first. Symbols in **a, b, e** and **f** show *n* = 3 seeds, while lines in **e**, ticks and bars show seed means. Statistical tests are described in Methods. **a**, Mean energy distance to test cells over later times (log axes). Brackets show the fold difference between scCouple (pretrained) and the best published model (one-sided Welch *P* ≤ 0.0045 for each scCouple model against that model). Dashed and dotted lines show naive forecasts using the previous or first time point’s observed cells. **b**, As in **a** for six further time courses (linear axes; all five published models were evaluated, with only the best on each shown here; full results in Supplementary Table 3). Negative estimates are sampling noise. **c**, Variance ratio (predicted over test; dashed line, ratio 1). Error bars show the range across seeds. **d**, ZESTA at 24 hours post fertilization, showing 234 subsampled test bins and 234 predictions per model (seed 0) at their nearest observed spatial bins (all 5,271 bins in grey). Numbers indicate bins reached. **e**, Energy distance over fine-tuning steps (log axes). Brackets show the fold difference at 250 steps, where pretrained is lower on each time course (95% confidence interval excludes zero). **f**, Energy distance for an output adapter on a frozen pretrained backbone, trained alone without a backbone (adapter only) or on a frozen random backbone (three seeds each). Relative to adapter only, pretraining lowers error on Veres (24%; Holm-adjusted two-sided paired *P* = 0.034) and ZESTA (68%; *P* = 0.034; a rotation-free, noise-matched random backbone control is in Supplementary Note 3). Dashed lines mark the best fully trained published model.

We next applied the same protocol to six further time courses (Fig. 2b). These comprised drug-treated lung cancer cells (Watermelon)^55^, cardiac differentiation of wild-type and *NOTCH1*-knockout stem cells (NOTCH1 wild type and NOTCH1 knockout)^56^, an epithelial-to-mesenchymal transition (EMT)^57^, a CRISPR screen of pluripotency factors (RENGE)^58^ and mouse embryo sections (MOSTA)^59^. scCouple (pretrained) consistently achieved a lower mean energy distance than every published model across all six, with a 6- to 44-fold reduction relative to the best on each (Supplementary Table 3 and Supplementary Note 1).

PI-SDE and PRESCIENT, the two best published models on the main benchmark, trailed largely because their predictions contracted. They retained as little as 45% of the observed variance, whereas scCouple retained nearly all of it (Fig. 2c). On the ZESTA section at 24 hours post fertilization, we placed each prediction at its nearest observed spatial bin in state space. scCouple’s predictions reached more than twice as many bins as those of either model (Fig. 2d and Extended Data Fig. 2). PI-SDE and PRESCIENT outperformed scCouple only under the 2-Wasserstein distance, which favours contracted predictions (Extended Data Fig. 3a,b). Trained from scratch, scCouple (41.3 million parameters) also consistently outperformed every published model (at most 0.63 million) on all nine time courses. Even scCouple (small), with fewer parameters than the largest published model, still outperformed all five on the main benchmark (Fig. 2a and Extended Data Fig. 3c).

Forecasting a held-out time point from the previous one is harder^60^, where scCouple most often achieved the lowest error among trained models (Extended Data Fig. 3d).

Pretraining accelerated adaptation and transferred across systems. After 250 fine-tuning steps on the main benchmark, pretraining lowered the energy distance 2.6- to 7.1-fold relative to training from scratch (Fig. 2e), an advantage that narrowed with longer training (Extended Data Fig. 4b). With the pretrained backbone frozen and only an adapter of 0.06% of the network’s parameters^61,62^ trained, scCouple approached the best fully trained published model on LARRY and surpassed it on Veres and ZESTA (Fig. 2f). On these two cross-species datasets, pretraining lowered error by 24% on human islets and 68% on zebrafish embryos relative to training the adapter alone, and outperformed a frozen random backbone at every training length (Fig. 2f, Extended Data Fig. 4a and Supplementary Note 3).

### Population fit cannot reveal where each cell goes

Population scores, however, miss per-cell information. We therefore classified each cell’s samples into fates and scored the resulting distribution by its information gain^63,64^ over the population composition (Methods). This score is the mean log ratio of the probabilities that the prediction and the population’s fate shares assign to that cell’s observed fates. It equals zero when every cell receives the population composition and turns negative when predictions are worse than that constant composition. In a toy double well, a simulation of cells diffusing in a two-well potential where each start cell’s fate probabilities are known, those probabilities set an attainable ceiling of 0.200 nats (natural-log units; Fig. 3a,b). The ground-truth process and the same process with start cells shuffled produced identical populations, yet the first explained nearly all of the attainable information gain and the second none.

**Fig. 3.**
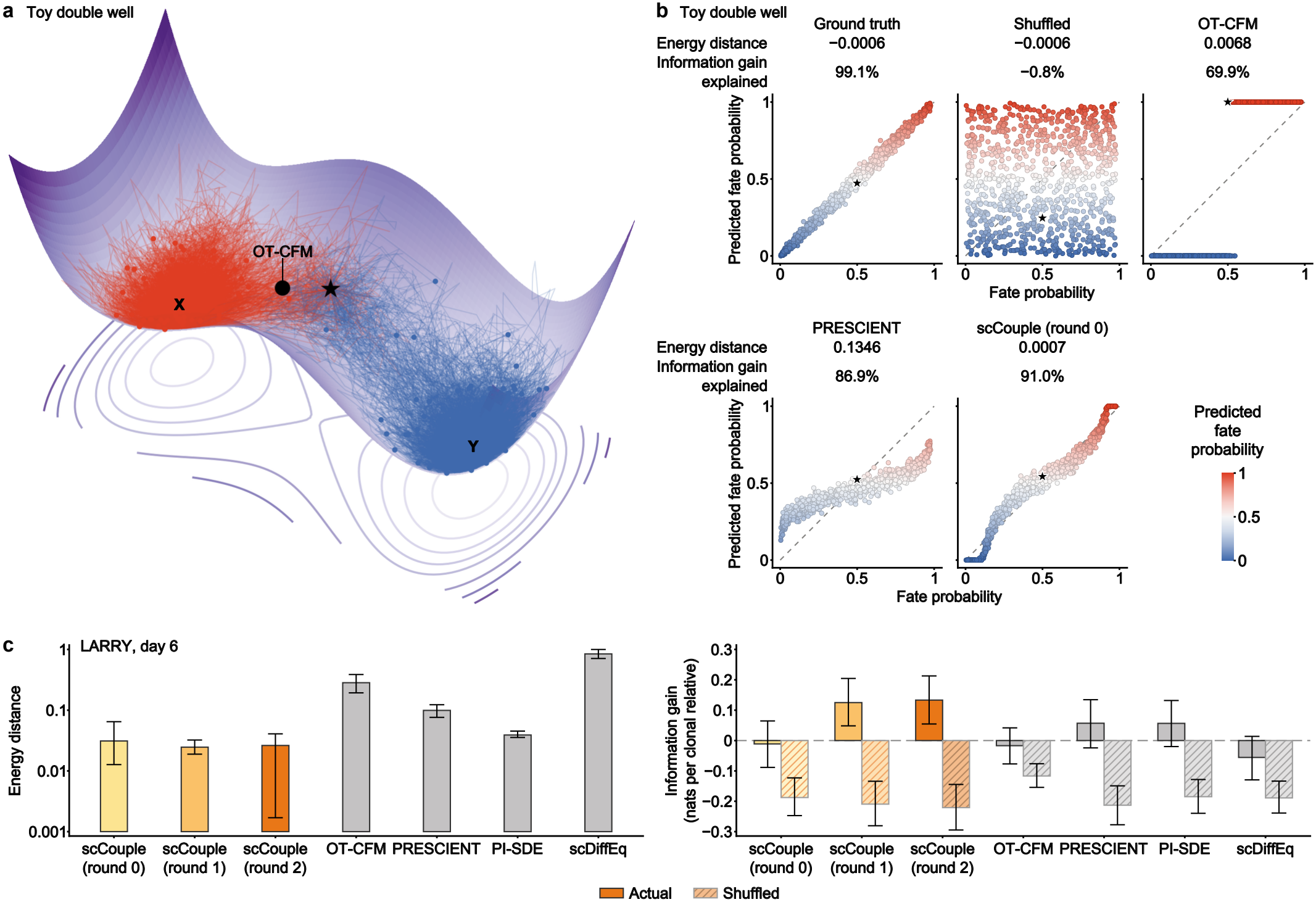
Population fit cannot reveal where each cell goes. **a**, Toy double-well potential (surface with contours below). The 256 ground-truth paths from one start cell (star) to *t* = 4 end in well X (red) or Y (blue). The black dot shows all 256 OT-CFM samples. **b**, Predicted fate probability (share of 256 samples ending in X) against ground-truth fate probability (true share ending in X across 4,000 simulated paths) for *n* = 1,000 test start cells (dashed line, equality). The star marks the start cell from **a**. Ground truth shows samples from the toy process, and shuffled permutes them across start cells. Values above each plot show seed means of the energy distance and the share of attainable information gain (0.200 nats) explained (Supplementary Note 4). Points show seed 0, and negative energy distances are sampling noise. **c**, LARRY at day 6 (*n* = 250 test progenitors in 230 clones; scCouple rounds in orange, snapshot baselines in grey). Left, energy distance to day-6 test cells (per-cell fate configuration; log scale). Bars show means and error bars show the range across three seeds. Right, information gain over the population composition (dashed line, zero). Filled bars show seed-averaged actual scores with 95% clone-bootstrap confidence intervals. Hatched bars show predictions shuffled among progenitors (mean and 2.5th–97.5th percentiles over 1,000 shuffles).

Published models trained on snapshots of this double well showed the same mismatch (Fig. 3b and Extended Data Fig. 5). OT-CFM fitted the populations closely but sent all samples of each start cell into one well, whereas PRESCIENT fitted them less well yet followed the true fate probabilities more closely. Round 0 fitted the populations most closely and explained 91% of the attainable information gain, with self-coupling remaining at 92–94% (Extended Data Fig. 5c). This exception likely reflects the fact that a gradient flow with constant noise is identifiable from population snapshots^65^, whereas real cell differentiation may lack such a guarantee.

LARRY’s lineage barcodes took this test to real cells. There the information gain compares each day-2 test progenitor’s predicted fate distribution with the observed fates of its clonal relatives (proxies for its descendants) at day 6, the pre-specified primary endpoint, or at day 4. Before scoring, we recalibrated each method’s probabilities on separate barcoded clones using a global temperature and class biases, adjusting overall confidence and class balance to a common probability scale. Alongside scCouple’s rounds, we scored four published generative models retrained on these snapshots, OT-CFM, PRESCIENT, PI-SDE and scDiffEq^6^, which we call the snapshot baselines, as well as pretrained CellTempo^43^ applied zero-shot (Extended Data Table 2). Shuffling each model’s predictions among progenitors left every population score unchanged and brought every model’s information gain below zero (Fig. 3c and Extended Data Table 2).

On LARRY, per-cell information diverged from population error, the energy distance between predicted and test cells in the per-cell fate configuration (Fig. 3c and Extended Data Table 2). At day 6, round 0 fitted the population as closely as the best snapshot baseline yet gained nothing over the population composition, while PRESCIENT had two and a half times the population error of PI-SDE at the same information gain. At day 4, round 0 had less than a third of the best snapshot baseline’s population error yet the lowest information gain of all models. Unlike in the double well, accurate population fit on real cells therefore did not determine per-cell fate predictions.

### Self-coupling learns per-cell fate from snapshots

Self-coupling supplied the per-cell information missing from the population objective (Fig. 4a). At day 6, two rounds raised information gain from −0.011 to 0.133 nats per clonal relative (95% confidence interval (CI) on the gain, 0.082 to 0.201; Extended Data Fig. 6b). At day 4, information gain rose from 0.040 to 0.228 (Extended Data Table 2). Across the two rounds, most of the recalibrated gain appeared after round 1, whereas round 2 further improved the uncalibrated fate probabilities at both days (Extended Data Table 2). Importantly, this per-cell gain did not sacrifice population accuracy: round 2’s population error stayed below that of every snapshot baseline at day 4 and matched the best one at day 6 (Fig. 3c and Extended Data Table 2).

**Fig. 4.**
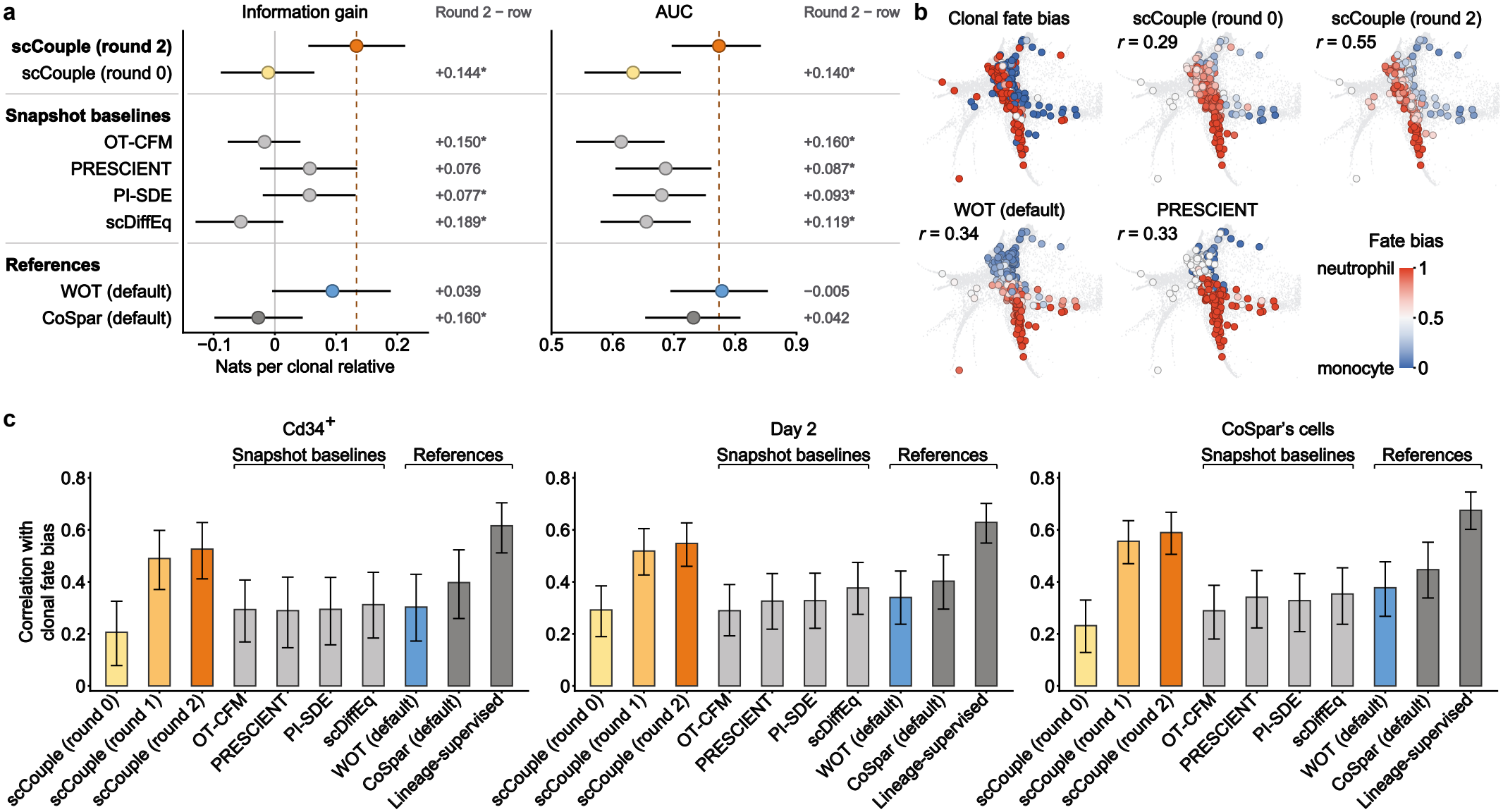
Self-coupling learns per-cell fate from snapshots. **a**–**c**, LARRY, day-2 progenitors scored at day 6. Colours indicate scCouple rounds in shades of orange, snapshot baselines in light grey, WOT (default) in blue and other references in dark grey. Intervals are two-sided 95% clone-bootstrap confidence intervals (CIs), and *P* values are one-sided (Methods). **a**, Information gain (*n* = 230 test clones) and area under the receiver operating characteristic curve (AUC) for neutrophil- versus monocyte-biased clones (*n* = 168 progenitors). Dashed vertical lines mark round 2, and numbers on the right show round 2 minus each row, with an asterisk where the 95% CI excludes zero. In information gain, one-sided *P* ≤ 0.030 for round 2 against round 0 and each snapshot baseline (PRESCIENT’s 95% CI includes zero; with KEGG growth weights, PRESCIENT reaches 0.067, one-sided *P* = 0.040, Supplementary Note 3). **b**, Clonal and predicted fate bias of *n* = 331 day-2 progenitors on the SPRING layout (all cells in grey), with their Pearson *r*. **c**, Pearson correlation with clonal fate bias on Cd34^+^ (*n* = 204) and day-2 (*n* = 331) progenitors and CoSpar’s cells (*n* = 252, resampled by cell). *P* ≤ 7.1 *×* 10^−4^ for round 2 against WOT (default) and each snapshot baseline.

**Fig. 5.**
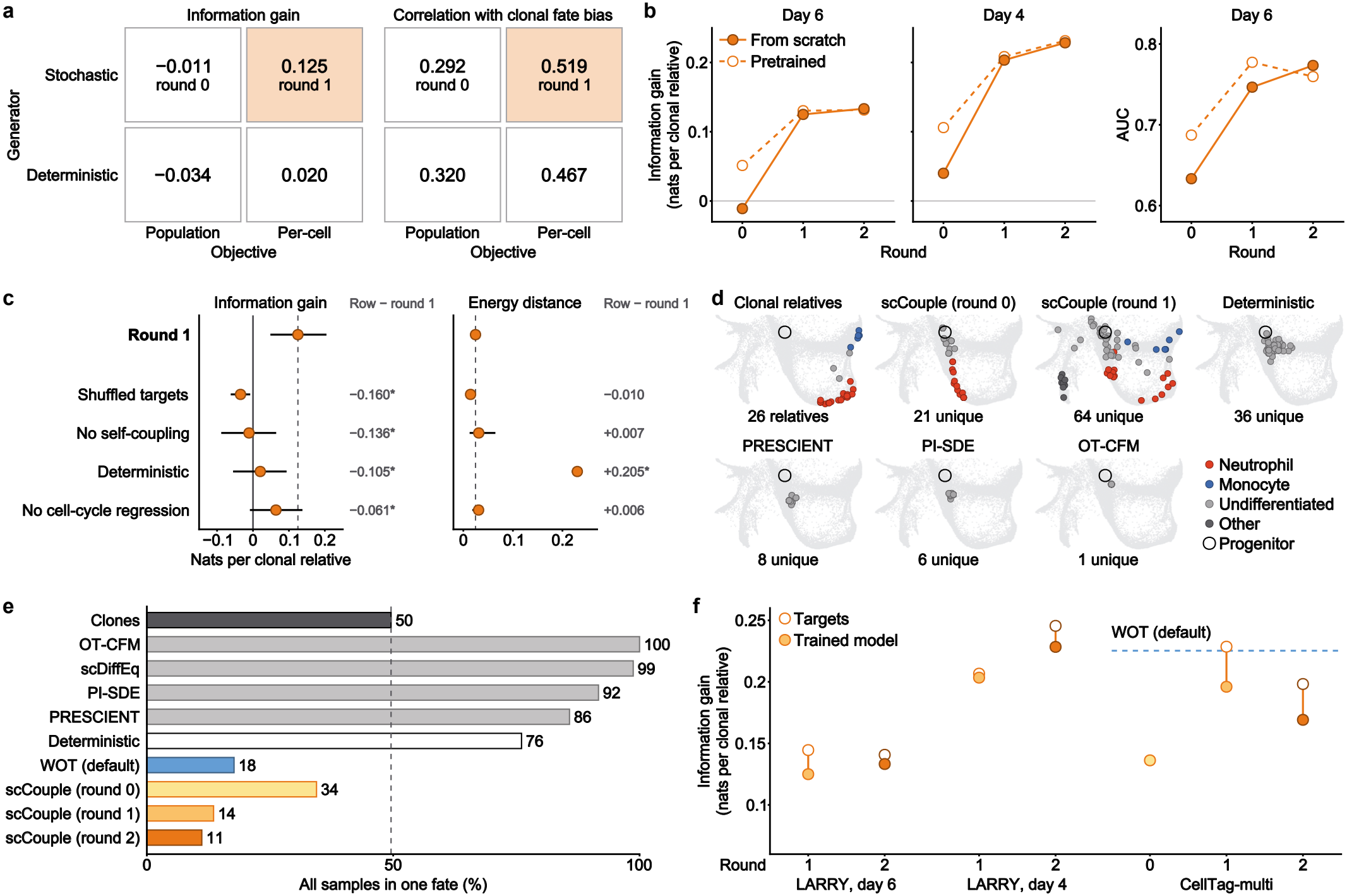
Per-cell gains arise from a stochastic generator trained on per-cell targets. **a**–**f**, LARRY at day 6 (*n* = 230 test clones), with intervals and *P* values as in Fig. 4, unless stated. **a**, Information gain and Pearson correlation with clonal fate bias (*n* = 331 day-2 progenitors) for each generator–objective pair, shown as means of *n* = 3 seeds (CIs for three pairs in Extended Data Fig. 7c). **b**, Information gain at days 6 and 4 (*n* = 283 clones at day 4) and day-6 AUC (*n* = 168 progenitors) by round (seed means). At round 0, *P* = 0.0027 (day 6) and 9.0 *×* 10^−4^ (day 4) for pretrained versus from scratch. **c**, Comparison of round 1 with single-component ablations. Dots show seed means, dashed vertical lines mark round 1, and horizontal lines show 95% confidence intervals (CIs) for information gain and the range across three seeds for energy distance. Numbers on the right show each row minus round 1, with asterisks where the 95% CI excludes zero. **d**, Day-6 relatives (*n* = 26) of one bipotent progenitor and 64 samples per model (seed 0; each sample drawn at its nearest annotated day-6 cell) on the SPRING layout (grey). Unique indicates distinct cells reached. **e**, Percentage of test progenitors whose samples (matching the clone’s number of relatives) all fall in one fate (source-weighted across the 250 test progenitors; clone-weighted and clone-size-stratified breakdown in Supplementary Fig. 2a). Clones (dashed line) shows this percentage for the clones’ own relatives. **f**, Information gain of targets (projection applied to test progenitors as a diagnostic) and trained models on LARRY and CellTag-multi reprogramming (day 21, *n* = 115 test clones).

We compared round 2 with two groups of methods: the four snapshot baselines (published generative models whose generated cells, like scCouple’s, are classified into fates) and three non-generative or barcode-supervised reference methods. Among these references, WOT^20^ and the state-only CoSpar map^66^ are non-generative: they couple each progenitor to observed later cells and take their annotations as predictions. The third reference is the lineage-supervised regression, trained on training-clone barcodes as a supervised upper reference. In information gain at day 6, round 2 outperformed every snapshot baseline (unadjusted paired one-sided *P* ≤ 0.030; 95% CI above zero for all except PRESCIENT) and the CoSpar map. It also matched non-generative WOT (default) while generating cells for unseen progenitors (Fig. 4a). At day 4, round 2’s lead over every snapshot baseline and CoSpar had a paired 95% CI above zero. These gains also held without recalibration: round 2 exceeded all of these methods, including WOT (default), on uncalibrated probabilities at both days (Extended Data Table 2). For scale against a barcode-trained upper bound, the lineage-supervised regression reached 0.323.

We next evaluated agreement with clonal fate bias, the field’s standard readout^3,4,7,66^. Clonal fate bias is the neutrophil share among a progenitor’s neutrophil and monocyte relatives, which we correlated with each model’s predicted share (Fig. 4b,c). Across three published sets of LARRY progenitors, round 2 consistently followed clonal fate bias more closely than every snapshot baseline and WOT (Fig. 4c). It reached correlations of 0.53 to 0.59, versus 0.21 to 0.29 for round 0 and 0.29 to 0.38 for the snapshot baselines and WOT. Excluding test progenitors from WOT’s transport graph to match the unseen-progenitor setting left WOT in the same range (Extended Data Fig. 6a), and only the lineage-supervised regression scored higher. On binary discrimination between neutrophil- and monocyte-biased clones measured by the area under the receiver operating characteristic curve (AUC), round 2 likewise outperformed round 0 and every snapshot baseline and matched WOT (Fig. 4a and Extended Data Table 2). Without using lineage barcodes during training, self-coupling thus turned an accurate population generator into one that predicted unseen progenitors’ fates more accurately than the snapshot baselines and matched or surpassed non-generative WOT.

### Per-cell gains arise from a stochastic generator trained on per-cell targets

To separate what the generator and the targets each contribute, we crossed the stochastic generator and a deterministic generator, which adds noise only after a deterministic map, with the population objective and one round of self-coupling’s targets (Fig. 5a). On the population objective alone, both generators stayed below zero in information gain. Adding one round of self-coupling’s targets raised the correlation with clonal fate bias under either generator, but only the stochastic generator turned them into information gain (0.125 against 0.020). These findings suggest that the targets decide which way a cell leans, whereas the stochastic generator makes each prediction a distribution over fates.

To test whether pretraining replaces self-coupling or complements it, we also ran the rounds from pretrained dynamics rather than from scratch (Fig. 5b). Starting from pretrained dynamics gave round 0 higher information gain at both days, reaching 0.051 against −0.011 at day 6. Two rounds of self-coupling still raised day-6 information gain by 0.080 (95% CI 0.029 to 0.132), and consistently improved day-4 information gain, AUC and correlation on all three progenitor sets (Extended Data Fig. 6a). After two rounds, both starts converged to the same information gain, suggesting that the final per-cell level does not depend on pretraining.

When we ablated individual components of round 1, per-cell information and population error responded to different parts of our method (Fig. 5c). Shuffling the targets, training on the population objective alone or switching to the deterministic generator each removed most or all of round 1’s information gain. Omitting cell-cycle regression from the projection removed nearly half of it, lowering correlation while leaving AUC unchanged (Extended Data Fig. 7c). Except for the switch of generator, these changes left population error unchanged, so only the per-cell evaluation revealed what was missing. In contrast, five further ablations each retained most of the information gain: dropping day-4 cells, using nearest-neighbour targets, switching to the Count VAE encoder, removing the rotation term or substituting a Sinkhorn divergence (Extended Data Fig. 7c and Supplementary Note 3). Among these five, dropping day 4 or nearest-neighbour targets lowered correlation, and Sinkhorn tripled population error.

To see why the stochastic generator was essential for information gain, we inspected how individual progenitors’ samples spread across fates (Fig. 5d,e). On a bipotent progenitor, all 64 samples from round 1 landed on distinct cells, including both neutrophils and monocytes. By contrast, the deterministic generator trained on the same self-coupling targets and all four snapshot baselines left every sample of this progenitor undifferentiated (Fig. 5d; scDiffEq and two further bipotent progenitors in Extended Data Fig. 8a). Across all test progenitors, we quantified this single-fate collapse by drawing as many samples per progenitor as its clone had relatives (Fig. 5e). For the clones’ own relatives, all cells fell into a single fate for 50% of test progenitors. By comparison, all model samples collapsed into one fate for 76% of progenitors under the deterministic generator and 86–100% under published snapshot baselines, versus 11– 14% after self-coupling and 18% under WOT (Supplementary Fig. 2a,c). On the 29 truly bipotent progenitors whose relatives took both fates, round 2’s sample composition lay closer to that of the relatives than under any snapshot baseline (total variation distance; Extended Data Fig. 8b).

The generator learned most of the information in its targets on LARRY (Fig. 5f; other projection settings and exact refits reproducing each round’s targets, Extended Data Fig. 7a,b). To test how self-coupling behaves in a second, biologically distinct lineage-traced system, we evaluated fibroblasts reprogrammed towards induced endoderm progenitors (iEP) and barcoded with CellTag-multi^18^. There, round 0 already carried substantial per-cell information (0.136 nats), leaving less for self-coupling to add than on LARRY. One round raised information gain by 0.060 (95% CI 0.012 to 0.107), a second did not improve further (−0.027; 95% CI −0.053 to 0.002), and round 1 exceeded every published generative baseline (Fig. 5f, Extended Data Fig. 6f and Supplementary Fig. 2b).

We also tested generalization on an independent lineage-traced system excluded from both encoder and dynamics pretraining: mouse haematopoietic progenitors profiled with CellTag-multi across six fates (Supplementary Fig. 1). With the frozen encoder applied without retraining and all settings fixed before scoring, scCouple reached 0.176 nats in information gain, surpassing every published generative model by 0.104 to 0.147 nats, matching WOT (default) and avoiding the published models’ single-fate collapse (Supplementary Fig. 1a–c). Together, these three lineage-traced systems show that scCouple relies on a stochastic generator paired with self-coupled per-cell targets, delivers its largest gains where matching populations alone cannot resolve individual fates, and consistently outperforms published generative models.

### scCouple recovers markers and regulators of haematopoiesis

With noise set to zero, round 2’s potential fell from the undifferentiated progenitors to the neutrophil and monocyte states (Fig. 6a). When we decoded the generated day-6 cells into gene expression, every marker gene peaked in the same fate as in observed cells (Pearson *r* = 0.98; Fig. 6b).

**Fig. 6.**
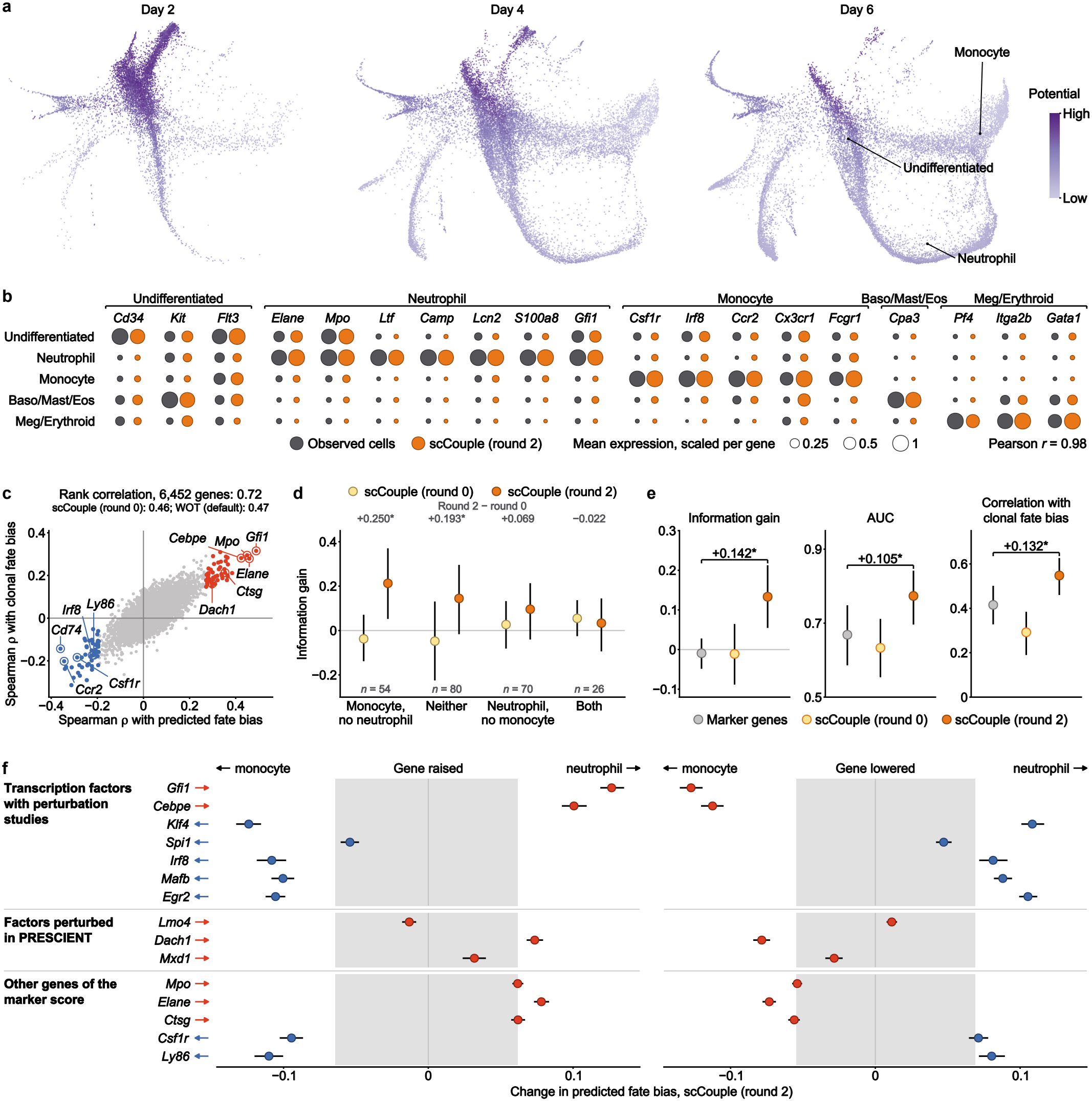
scCouple recovers markers and regulators of haematopoiesis. **a**, Round 2’s potential *U* (seed 0, 4 days ahead, zero noise) on the SPRING layout. **b**, Day-6 mean expression of 19 marker genes by fate. Pearson *r* is computed on log(1 +mean expression) across gene–fate pairs. **c**, Spearman *ρ* of day-2 expression with predicted and clonal fate bias (*n* = 331 day-2 progenitors). Red and blue mark the 50 genes with the most positive and the 50 with the most negative *ρ* with predicted fate bias; ringed points label key markers and regulators (Methods). **d**, Day-6 information gain for test clones grouped by neutrophil and monocyte relatives at day 6 (*n*, number of clones). Intervals, asterisks and one-sided *P* values are as in Fig. 4a (*P* = 1.0 *×* 10^−4^, 1.5 *×* 10^−4^, 0.10 and 0.66). **e**, Round 0 and round 2 compared with a pre-specified seven-gene marker score (*n* = 331 progenitors for correlation). Brackets and asterisks show round 2 minus marker genes as in **d** (*P* = 4.1 *×* 10^−5^, 0.015 and 8.9 *×* 10^−4^). **f**, In silico perturbation of day-2 test progenitors (*n* = 939, Methods): change in round 2’s predicted fate bias (0.61 unperturbed) when raising or lowering a gene’s decoded expression. Arrows and colours show pre-specified expected directions when raised (red, neutrophil; blue, monocyte). Lines show 95% progenitor-bootstrap CIs, and grey bands show the 5–95% range of 192 expression-matched random genes. When raised, 9 of 10 transcription factors (one-sided binomial *P* = 0.011) and 7 of 7 marker-score genes (*P* = 0.0078) moved as expected.

We ranked all 6,452 expressed genes by the correlation of their day-2 expression with round 2’s predicted fate bias, placing *Gfi1, Elane, Mpo* and *Cebpe* as the four genes most associated with neutrophil bias (Fig. 6c). The first three are early neutrophil markers^3^, and *Gfi1* and *Cebpe* encode transcription factors of neutrophil differentiation^67,68^. Those most associated with monocyte bias were led by *Cd74*, which marks the progenitors of dendritic-cell-like monocytes in these data^3^, and included *Ccr2, Csf1r* and *Irf8*. Across all 6,452 genes, round 2’s ranking matched the clonal fate-bias ranking more closely than every external baseline (rank correlation 0.72 versus 0.41–0.56; Fig. 6c, Extended Data Fig. 6h and Supplementary Note 3).

Test clones were then grouped by their day-6 relatives (Fig. 6d). Self-coupling substantially raised information gain for clones with monocyte but no neutrophil relatives and for clones with neither, whereas clones with neutrophil relatives (alone or alongside monocytes) showed little change in information gain, although bipotent clones moved closer to their relatives’ fate distribution (Extended Data Fig. 8b). We also compared scCouple with a pre-specified seven-gene marker score built from canonical neutrophil and monocyte markers (Supplementary Note 3). Round 0 did not exceed this score, whereas round 2 outperformed it in information gain, AUC and correlation with clonal fate bias (Fig. 6e), suggesting that it captures fate information missed by this linear score.

In silico perturbations shifted round 2’s predictions in the experimentally established directions for regulators of the neutrophil–monocyte choice^67–71^ (Fig. 6f). Raising the decoded expression of *Gfi1* or *Cebpe* in day-2 progenitors (by moving each cell’s latent state; Methods) shifted predicted fate bias towards neutrophils, and raising *Klf4, Spi1, Irf8, Mafb* or *Egr2* shifted it towards monocytes. Six of these seven shifts lay outside the 5–95% range of expression-matched random genes, and *Gfi1* moved predictions opposite to its antagonists *Egr2* and *Irf8*^67,71^. Lowering each gene reversed its shift. Overall, 9 of 10 pre-specified transcription factors (all but *Lmo4*) and all seven marker-score genes moved as expected, by up to 0.13. Raising each gene’s raw count before encoding likewise moved all ten factors and all seven marker-score genes as expected, with smaller shifts of at most 0.051 (Extended Data Fig. 7e). Round 0 already shifted in these directions, and self-coupling enlarged the ten factors’ mean shift by 0.016 (Extended Data Fig. 7d). Without lineage barcodes or prior regulatory graphs^72^, scCouple thus learned dynamics from unpaired snapshots that recover known haematopoietic markers, fate-associated gene programmes and perturbation directions matching known transcriptional regulators.

## Discussion

Our results show that generative models fitting cell populations equally well can differ substantially in what they learn about single cells. Trained on the population objective alone, scCouple fitted populations as accurately as any published generative model yet gained nothing over the population composition, a gap invisible to population scores. Self-coupling supplied per-cell training targets without lineage barcodes, enabling scCouple to predict unseen progenitors in lineage-traced haematopoiesis and follow clonal fate bias in LARRY more closely than published generative models and WOT. From these unlabelled snapshots, the learned dynamics also recovered lineage markers, gene rankings tied to clonal fate bias and in silico perturbation responses matching all seven transcription factors with experimentally established roles. On nine time courses, our architecture consistently outperformed published models in population prediction at observed time points. Moreover, dynamics pretrained mostly on mouse time courses transferred through a small adapter on a frozen backbone to surpass the best fully trained published models on human islets and zebrafish embryos.

Why self-coupling succeeds where the population objective fails likely reflects its inductive bias. Outside restricted dynamics such as constant-noise gradient flows^65^ or linear-drift additive-noise diffusions^73^, snapshots do not identify the coupling between time points^15,16^. Every snapshot method must therefore select among population-consistent couplings through an inductive bias: a fixed Brownian diffusion reference in WOT, minibatch optimal transport in flow matching, or smooth stochastic transitions iteratively anchored to nearby observed cells in scCouple. In this view, self-coupling replaces WOT’s fixed Brownian reference with learned transitions while distilling cell-level couplings through one shared dynamics model.

Beyond its link to WOT, self-coupling belongs to a broader family of machine-learning methods that train models on their own couplings or transport projections^27,28,74–77^, and in a limit of the projection reduces to expectation–maximization with an approximate maximization step (Supplementary Note 2). To this family, scCouple adds a branching stochastic generator, a growth-weighted projection, a per-cell energy score and a direct test against lineage barcodes.

Putting such models to a rigorous test points to two practices for evaluating generative models of cell dynamics. First, we recommend scoring population predictions with the energy distance, as perturbation benchmarks do^78^, because the 2-Wasserstein distance rewards contracted predictions (Extended Data Fig. 3b). Second, where barcodes exist, we recommend scoring per-cell fate by information gain over the population composition, after recalibration on separate clones and with a shuffle control across cells. Dominant-fate accuracy, the share of clones whose most common fate is ranked first and used previously on these data^6^, barely separated models from a constant prediction at day 4 and left top methods indistinguishable at day 6 (Extended Data Fig. 6c). Recent analyses of trajectory benchmarks and path-space divergence suggest a similar need to evaluate couplings beyond population marginals^17,79^. Together, these metrics let lineage-traced datasets directly test which method’s inductive bias best recovers true cell fates.

Our per-cell validation also defines the current scope of our evidence. We tested per-cell fate across three barcoded systems spanning distinct dynamical regimes. In LARRY haematopoiesis, where matching populations alone left individual fates underdetermined, the population objective provided no per-cell information gain and self-coupling supplied it, although all barcode-free methods remained below the lineage-supervised regression. In fibroblast reprogramming and two-time-point LSK haematopoiesis, where snapshots already constrained trajectories, round 0 already carried per-cell information, yet scCouple still surpassed every published generative model and avoided their single-fate collapse. Natural next tests are therefore lineage-traced systems with longer intervals between snapshots and experimental interventions that redirect fate^80^.

Across biology, unlabelled single-cell time courses far outnumber lineage-traced datasets, especially in human development, clinical samples and primary tissues where genetic barcoding is impractical. By deriving per-cell targets directly from unpaired snapshots with a branching stochastic generator, and transferring pretrained dynamics across species through a small adapter, our approach offers a practical route towards predictive cell-fate modelling without lineage barcodes. As unlabelled time-course atlases continue to grow, pairing such barcode-free learning with barcode-grounded evaluation could extend fate mapping to systems that cannot be barcoded.

## Methods

### Data and splits

#### Evaluation benchmarks and fate clones

We evaluated population prediction on three main time courses (Extended Data Table 1) and on six further ones (Supplementary Table 3). LARRY comprises 130,887 cells from in vitro cultures of mouse haematopoietic progenitors, profiled on days 2, 4 and 6 (Gene Expression Omnibus (GEO) accession GSE140802)^3^. Veres contains 51,274 cells of human stem-cell-derived islets profiled daily on days 0–7 (accession GSE114412)^53^, and ZESTA 13,166 Stereo-seq bins of zebrafish embryo sections at 3.3, 5.25, 10, 12, 18 and 24 hours post fertilization (hpf)^54^. Cells were split at random within each time point into training, validation and test sets (70%, 10% and 20%; in ZESTA by bin within each section), and these splits were kept throughout (Extended Data Table 1). Every method received the same encoded states, standardized with statistics fitted on the training cells.

To evaluate per-cell fate predictions, we used three lineage-traced cohorts whose barcodes identify the clonal relatives of each cell. In LARRY, we scored the day-4 and day-6 fates of day-2 cells in six classes (undifferentiated, neutrophil, monocyte, basophil/mast/eosinophil, megakaryocyte/erythroid and lymphoid/dendritic). In CellTag-multi fibroblast reprogramming (GSE216518), which traces mouse fibroblasts reprogrammed towards induced endoderm progenitors (iEP), we scored the day-21 fates of day-3 cells in three classes (reprogrammed, dead-end and transition)^18^. In CellTag-multi Lin^−^Sca-1^+^c-Kit^+^ (LSK) haematopoiesis (GSE216606; 61,662 cells, excluded from encoder and dynamics pretraining), we scored the day-5.0 fates of day-2.5 progenitors in six classes (progenitor, monocyte, neutrophil, basophil/eosinophil, megakaryocyte/erythroid/mast and lymphoid/dendritic)^18^.

LARRY’s test progenitors are the 939 day-2 cells of the test split that carry a lineage barcode. A test clone has a test-split source cell and at least two relatives with annotated fates at the later time. LARRY has 230 such clones with 250 sources (labelled Test sources in Extended Data Table 1) at day 6, the primary endpoint, and 283 clones with 315 sources at day 4; CellTag-multi fibroblast reprogramming has 115 test clones with 375 sources, and CellTag-multi LSK has 242 test clones with 260 sources. Calibration clones are disjoint from the test clones, and their barcodes serve to recalibrate the predicted fate probabilities. For LARRY and CellTag-multi LSK, they are the clones with validation-split sources (108 at day 6 and 118 at day 4 for LARRY; 110 for CellTag-multi LSK). Because CellTag-multi fibroblast reprogramming has only 38 validation clones that meet the criteria of a test clone, its calibration clones are the 147 training and validation clones that meet them (109 training and 38 validation); the 109 training clones also enter *π*_0_, which is cross-fitted in five folds when the recalibration is fitted.

Test-split cells, every cell of a clone with a test-split source and technical duplicates of either never enter the encoder corpus or any set used to train a model, select a checkpoint or build targets. These cells are likewise excluded from the reference cells of the fate classifier, and duplicates are removed from the calibration clones. Technical duplicate removal is detailed in Supplementary Note 1.

#### Pretraining corpora and exclusions

The encoder corpus contains 2,530,807 training cells from 23 datasets (Extended Data Table 1). These datasets are six time-series files from five collections, 15 lineage-tracing studies from scLTdb^81–96^ and the training splits of LARRY (84,219 cells) and CellTag-multi reprogramming (179,009 cells). The time-series files are the TOME mouse embryogenesis atlas^97^, three files of fibroblast reprogramming to induced pluripotent stem cells^20^, mouse gastrulation^98^ and pancreatic endocrinogenesis^99^. Validation cells come from each time-series file’s validation split or, for scLTdb studies, from one in eight cells of each study, withheld from training.

Including the unlabelled training cells of the two lineage-traced studies is analogous to fitting principal components or an unsupervised autoencoder to the training cells under study. No barcode, fate annotation or test cell enters the corpus. We admitted a file only if its integer molecule counts were stored or exactly recoverable. Genes are mapped by symbol and alias to a vocabulary of 16,485 mouse–human one-to-one orthologues (matching 13,715 genes on Veres and 9,547 on zebrafish ZESTA; Supplementary Note 1).

Veres and ZESTA, the two main-benchmark studies encoded zero-shot (by an encoder that never saw their cells), were excluded from the corpus entirely. To avoid study-level overlap with the two lineage-traced studies whose training cells enter the corpus, we also excluded the other sub-series of GSE140802, the haematopoietic file of the CellTag-multi study and the earlier CellTag study of the same reprogramming system^100^, together with three studies held out for zero-shot or reserved evaluation (Watermelon^55^, described in Supplementary Note 1, plus GSE275562 and ref.^101^). Five haematopoietic lineage-tracing studies remain in the corpus^83,88,91,93,94^; none contains cells of the LARRY experiment, and their barcodes are not used.

The dynamics corpus consists of the ordered pairs of time points in the six time-series files and in two scLTdb time courses, postnatal mouse brain^92^ and human breast cancer cells treated with 5-fluorouracil^89^. Capping the interval at 19 days leaves 1,835 of these 1,846 pairs. No evaluation study contributes a pair of time points.

The six additional zero-shot time courses (Supplementary Table 3) are described in Supplementary Note 1.

### Count-splitting encoder

Let *ρ* be a cell’s true expression proportions, *N* its expected total molecule count and *x*_*g*_ ~ Poisson(*Nρ*_*g*_) its counts. Assigning each molecule to half *A* with probability *p*,

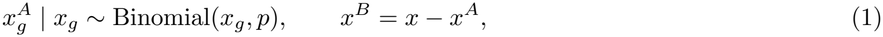

gives two independent Poisson measurements of the same cell^50,51^, 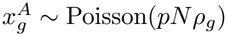 and 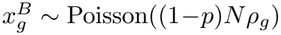, with totals 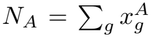 and 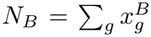 (conditioned on non-empty splits *N*_*A*_ *>* 0 and *N*_*B*_ *>* 0). The encoder *f*_*ψ*_ takes log(1 + 10^4^*x*^*A*^*/N*_*A*_) as input, and the decoder predicts 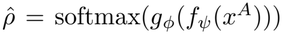. Training minimizes the multinomial log loss of the other half,

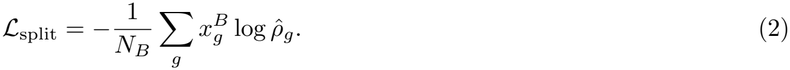

Because 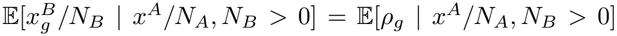, the optimal decoder output given the normalized input is the posterior mean *E*[*ρ* | *x*^*A*^*/N*_*A*_, *N*_*B*_ *>* 0], whereas a reconstruction loss is minimized by the noisy observed proportions^102,103^.

The encoder stacks three layers of width 1,024, each with LayerNorm and a SiLU activation, and outputs a deterministic 128-dimensional state; the decoder is multinomial over the 16,485 genes, a count likelihood as in other autoencoders for single-cell RNA sequencing^104^. We trained the encoder and decoder once, sampling *p* ~ *U* (0.3, 0.95) for each cell and training step. Batches of 2,048 cells were drawn from datasets weighted by the square root of their cell counts, and training ran for 6,000 steps with AdamW and a weight decay of 10^−4^. At inference, the encoder is applied to the full counts. Frozen after training and never adapted to a study, it supplies the states for population prediction, per-cell fate, dynamics pretraining and every baseline except zero-shot CellTempo (which uses its own released latent space; Supplementary Note 3).

The encoder comparison and depth-downsampling protocol (Extended Data Fig. 1) are detailed in Supplementary Note 1.

### Stochastic generator

Building on the one-step potential–rotation dynamics framework introduced for population prediction in Chreode^105^, scCouple feeds the noise sample directly into the drift: one step of the dynamics maps a state *z*, an elapsed time Δ and a noise sample *ε*_*k*_ to

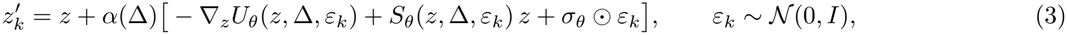

where *α*(Δ) = 1 − *e*^−Δ*/τ*^ gates the step by the elapsed time. Here *U*_*θ*_ is a scalar potential and *S*_*θ*_ a low-rank antisymmetric matrix. As in the potential landscape and flux framework^46^, the drift is the sum of the negative gradient of *U*_*θ*_ and the rotation *S*_*θ*_*z*. We initialize the learnable time scale *τ* at the median corpus interval divided by ln 2 (7.2 days) for pretraining and, when a model is trained from scratch on one time course, at the interval between its first and last time points divided by ln 2. The rotation matrix is *S*_*θ*_ = ΦΨ^⊤^ − ΨΦ^⊤^, where Φ and Ψ have *r* = 16 columns, and the noise scale *σ*_*θ*_ = softplus(*σ*_raw_) + 10^−4^ is a learnable 128-dimensional vector independent of state, time and noise.

The network that outputs *U*_*θ*_ and *S*_*θ*_ has the DiT-S architecture of the diffusion transformer (DiT)^45^, with hidden size 384, depth 12, six heads and four register tokens (41.3 million parameters). Its input sequence has six tokens: the 128-dimensional state mapped by a single linear layer, four learnable register tokens and the noise token. The elapsed time is not an input token; its embedding conditions every transformer block and the final normalization through adaptive layer normalization (adaLN-Zero). The scalar *U*_*θ*_ and the matrix factors Φ and Ψ of *S*_*θ*_ are read from the state token’s output by linear heads, and ∇_*z*_*U*_*θ*_ is obtained by automatic differentiation with respect to the input state. Elapsed times are expressed in days in every study except ZESTA, whose times enter in hours post fertilization, as given. For *U*_*θ*_, each elapsed time enters as a Time2Vec embedding^106^ of Δ*/*19 with learnable frequencies and phases, where Δ*/*19 for the studies in days is its fraction of the longest corpus interval (19 days); *S*_*θ*_ comes from a second forward pass of the same transformer conditioned on bounded low-frequency Fourier features of Δ*/*19. Each step predicts directly at the queried elapsed time Δ without enforcing multi-step composition consistency (for example, between a direct day-2-to-day-6 step and two chained steps through day 4).

The noise enters the drift. Each draw *ε*_*k*_ reaches the transformer as the token *W*_*ε*_*ε*_*k*_, and the same draw supplies the additive term. Different samples of one cell therefore follow different drifts and can descend into different wells within a single step. As in engression^107^, the generator takes the noise as an input.

Two variants of the generator serve as controls. In the deterministic generator (Fig. 5a), the noise is added after a deterministic map of the state and the elapsed time. In the model without a rotation term (Extended Data Fig. 7c), *S*_*θ*_ = 0. A proof that the potential–rotation form approximates any smooth drift uniformly on bounded sets is given in Supplementary Note 2.

### Population objective

For an ordered pair of times (*t, t*′), we draw *K* samples for each of *n* source cells from the model’s predicted distribution *q*_*θ*_(· | *z*) of a source *z*. The pooled samples, with distribution 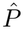, are compared with *m* cells of the observed population 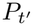 by the energy distance^52^

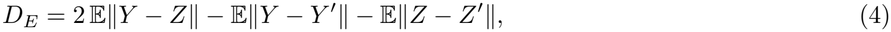

with *Y*, 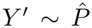 and *Z, Z*′ ~ *P*_*t′*_ independent. We estimate *D*_*E*_ by a U-statistic in coordinates standardized with training-cell statistics.

Pairs of samples from the same source cell are left out of E∥*Y* − *Y* ′∥. Including them in the all-pairs U-statistic would add 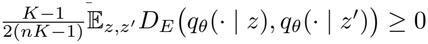 to the expected loss (approaching 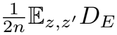 at large *K* and vanishing at *K* = 1). Because this term vanishes only when every source receives the same prediction, it would reward predictions that ignore the source cell. Without these pairs, the estimate is unbiased for 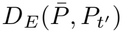 with 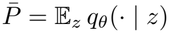.

The population-matching loss combines the energy distance with two further pooled distribution terms: a multi-scale squared maximum mean discrepancy (MMD^2^)^108^ on raw states and a drifting-field loss *L*_drift_^109^. MMD^2^ is computed with Gaussian kernels whose *σ*^2^ is 0.5, 1, 2 and 4 times the median squared distance over 512 randomly drawn predictions. Only self-pairs are removed from its prediction–prediction term, so other pairs from the same source cell remain. The drifting-field loss takes the stop-gradient form *L*_drift_ = mean ∥*φ*(*ŷ*) −sg(*φ*(*ŷ*) + *V*)∥^2^. Here *φ* standardizes states with training target statistics and scales them once at training start to mean pairwise distance 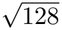. The field *V* sums drift fields at temperatures 0.2, 0.5 and 1.5 times the median pairwise distance, each normalized to unit root-mean-square. Positives are the batch’s target cells (512 per GPU) and negatives are all generated samples in the batch (4,096 per GPU, excluding each sample itself). Alongside these three population-matching terms, a downhill regularizer 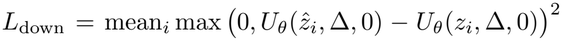 encourages the potential *U*_*θ*_ to decrease along each source cell’s zero-noise one-step state from equation (3). This state is 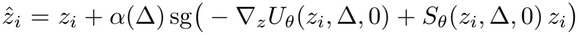. The regularizer detaches the drift residual while updating the shared backbone, potential head and time gate. We weight all four terms by learned homoscedastic uncertainties^110^ (omitting the leading 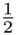 factor on the loss terms relative to ref.^110^, so each term’s stationary point satisfies 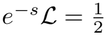),

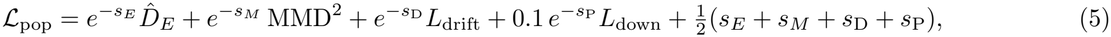

with the four log variances initialized to 0, clamped to [−5, 5] and optimized jointly with the network parameters under the same AdamW schedule (weight decay 0.01). All source cells carry equal weight, and growth enters only the self-coupling projection. The three population-matching terms depend on predictions only through their pooled distribution, so permuting predictions among source cells leaves energy distance and the drifting-field loss unchanged (and MMD^2^ unchanged in distribution under its random 512-sample bandwidth draw). The downhill regularizer pairs each source cell with its own zero-noise step 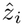 and is not permutation-invariant, but it reads no observed later cells and provides no cross-time or lineage supervision; we refer to the combined barcode-free objective *L*_pop_ as the population objective below.

### Self-coupling

#### Unbalanced transport projection and per-cell targets

Round 0 is trained on the population objective alone. Each later round begins with the current model, which draws *K* = 64 samples *ŷ*_*ik*_ for every training source cell *z*_*i*_. At each later time, we subsample 12,000 of the observed training cells *y*_*j*_ and smooth the model’s samples into a kernel on these cells, 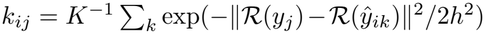, where *R* removes the cell-cycle component of the coordinates (below). We then project the kernel onto the observed populations by unbalanced optimal transport,

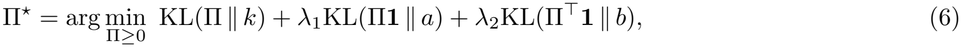

where KL is the generalized Kullback–Leibler divergence, *a* are growth-weighted source masses and *b* uniform target masses.

The projection follows WOT’s settings, an entropic regularization parameter of 0.05 and marginal penalties of 1 and 50; because equation (6) divides WOT’s objective by the entropic parameter, these correspond to (*λ*_1_, *λ*_2_) = (20, 1,000). The kernel bandwidth reuses this entropic parameter on the predicted positions, so that 2*h*^2^ equals 0.05 times the median squared distance between each source’s first sample and the observed later cells, taken over all such pairs. The source masses are 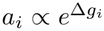, where *g*_*i*_ is the log growth rate per day estimated from proliferation and apoptosis gene scores^4,20^. We solve equation (6) with the unbalanced Sinkhorn iterations^49^ of the Python Optimal Transport library^111^.

The kernel compares cells after removing the component of their coordinates that predicts a cell-cycle score. A cell’s score *u* is the mean, over the S-phase and G2/M marker genes of Tirosh et al.^112^, of its log(1+10^4^ × count*/*total count) expression, each gene z-scored on training cells. Because generated samples have coordinates but no counts, we predict the score linearly from the coordinates: least squares on the training cells gives *x* ≈ *μ* + *νu* and *u* ≈ *γ*^⊤^*x* + *δ*, and the kernel compares cells by *R*(*x*) = *x* − *μ* − *ν*(*γ*^⊤^*x* + *δ*), for samples and observed cells alike. The maps are fitted once per time course, on the 84,219 training cells of LARRY, the 179,009 of CellTag-multi reprogramming and the 41,251 of CellTag-multi LSK, and the coordinates predict the score of held-out validation cells with *R*^2^ = 0.898, 0.904 and 0.981; no barcode or fate annotation enters them. The bandwidth’s median rule and every chained projection use the same coordinates, whereas the generator, its loss and all scores use the original coordinates.

The normalized row 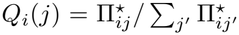 is cell *i*’s target, the distribution of its inferred descendants. In LARRY, day-6 targets are chained through the 12,000 subsampled day-4 training cells, 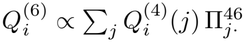, where Π^46^ is the projection of the model’s samples from these day-4 cells onto the day-6 cells. In CellTag-multi reprogramming, targets are chained from day 3 through day 12 to day 21, with uniform source masses because no growth-rate estimates are available for this system (WOT likewise uses uniform masses). There the observed day-21 cells are the 4,387 training cells with an annotated fate outside the calibration clones, the same cells to which WOT couples; at day 12, they are 12,000 training cells, as at the other times. In CellTag-multi LSK, targets are projected directly from day 2.5 to 12,000 day-5.0 training cells using the same KEGG growth-weighted source masses as in LARRY (Supplementary Note 3).

#### Iterative training and hyperparameter selection

We then train a new model from random initialization on

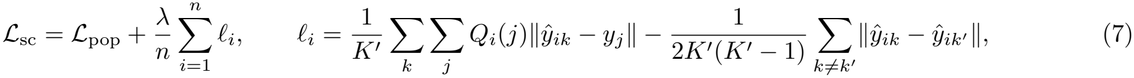

where *ℓ*_*i*_, the per-cell score, is an energy score computed from *K*′ = 8 samples per training step (whereas the projection uses *K* = 64). Training uses the selected *λ*, coordinates z-scored on training cells and the schedule of round 0: the 41.3-million-parameter DiT-S network, batches of 512 source cells and 512 target cells (*K*′ = 8 samples per source), a warmup–cosine learning rate peaking at 3 × 10^−4^ and at most 20,000 training steps, with the checkpoint selected by validation energy distance after 1,000 steps and a patience of 2,000 steps. The AdamW settings and gradient clipping are those of pretraining, and the warmup is that of fine-tuning (see Pretraining and fine-tuning). Round 1’s targets come from the round-0 model, and round 2’s from the round-1 model. Test cells never enter the training projection. For the pretrained start (Fig. 5b), every round is initialized from the pretrained dynamics; rounds 1 and 2 take their targets from the previous round of the same start, and all other settings are unchanged.

We chose the weight *λ* for each time course from {0.3, 1, 3} with one seed and without barcodes. Among the values whose validation population energy distance stayed within 1.5 seed standard deviations of round 0’s, we kept the one whose round-2 samples best matched the round-2 targets. On LARRY and CellTag-multi LSK, we judged the match by energy distance over validation sources and selected *λ* = 1 and *λ* = 3, respectively. On CellTag-multi fibroblast reprogramming, judging the match over training and validation sources without test cells selected *λ* = 0.3 (Supplementary Note 3). A barcode-free stopping rule selected round 2 on LSK before test scoring (Supplementary Note 3). The bandwidth, the number of projection samples per source (*K* = 64) and the maximum number of rounds were fixed in advance, and every setting was chosen without barcodes. Three mathematical properties connecting self-coupling to strictly proper scoring rules, expectation–maximization and WOT are derived in Supplementary Note 2. The target sensitivity grid (Extended Data Fig. 7a), exact refits (Extended Data Fig. 7b) and component ablations (Extended Data Fig. 7c) are detailed in Supplementary Note 3.

### Pretraining and fine-tuning

We pretrained the dynamics for 28,400 training steps, each on 1,024 source cells with *K* = 8 samples. Time series were weighted by the square root of their number of ordered time pairs (*α* = 0.5), and ordered pairs of time points were sampled uniformly within each chosen time series, with intervals of up to 19 days. Pretraining used AdamW ((*β*_1_, *β*_2_) = (0.9, 0.95), weight decay 0.01) with gradient clipping at 1 and a warmup–cosine schedule that peaks at a learning rate of 3 × 10^−4^. Training ran data-parallel on two NVIDIA RTX PRO 6000 Blackwell GPUs and took 6.3 hours. scCouple (pretrained) starts from these dynamics.

Fine-tuning ran for 20,000 steps, with batches of 512 source cells and *K* = 8 samples. Its warmup–cosine schedule raises the learning rate linearly to its peak over the first 1,000 steps. We kept the checkpoint with the lowest standardized validation energy distance after warmup. For each model and time course, we chose the learning rate from {10^−4^, 3 × 10^−4^, 10^−3^} by the same criterion with one seed and then ran three seeds at the chosen rate. Each fine-tuning step takes about 0.8 s on one of these GPUs.

scCouple (from scratch) has the same architecture, batch size and learning-rate grid and starts from random initialization. scCouple (small) differs from it only in its network, a DiT of hidden size 64, depth 3 and one head. This network has 575,428 parameters, fewer than the 626,561 of the largest baseline network, WFR-MFM. Training and learning-rate selection followed the same procedure.

For the fine-tuning budgets of Fig. 2e, we evaluated the checkpoints saved after 250, 500, 1,000 and 2,000 steps of the same 20,000-step runs, with three seeds per model at its selected learning rate.

For the frozen backbone (Fig. 2f), a zero-initialized residual adapter (24,832 parameters, 0.06% of the backbone’s 41.3 million) takes the standardized source state *z*, the standardized backbone displacement 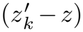 and the scaled elapsed time Δ*/*19, passes them through one hidden layer of width 64 with a SiLU activation and adds its rescaled output to the backbone’s predicted state 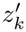, as in parameter-efficient fine-tuning of pretrained models^61,62,113^. Because an untrained random backbone with an active rotation head *S* produces large random displacements, we evaluated paired three-seed adapter controls alongside the pretrained backbone (6,000 steps): an adapter-only control (identity backbone, 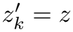, isolating pure adapter capacity; Fig. 2f), a rotation-free, noise-matched random backbone (setting *S*_*θ*_ = 0 and matching *σ*_*θ*_ to the pretrained backbone’s noise scale; Supplementary Note 3), and the full untrained initialization of scCouple (from scratch; Fig. 2f). We trained each adapter on cached backbone outputs (32 noise samples per training cell and elapsed time) for 6,000 steps under a warmup–cosine schedule using the three population-matching terms of equation (5) (energy distance, MMD^2^ and the drifting-field loss, with learned log variances clamped to [−5, 5] and omitting the downhill regularizer, which is constant for a frozen backbone). Its learning rate was chosen on validation cells from {3 × 10^−4^, 10^−3^, 3 × 10^−3^, 10^−2^. To test longer training, we repeated the comparison with 12,000 to 96,000 steps at the same learning rate (Extended Data Fig. 4a). The 14-fold held-out time-point benchmark (Extended Data Fig. 3d) is detailed in Supplementary Note 3.

### Baselines

For population prediction, we retrained five published models, PI-SDE^5^, PRESCIENT^4^, WFR-MFM^12^, OT-MFM^11^ and OT-CFM^10^, on the encoder’s states with three seeds each. Four were run from their authors’ released code at a pinned commit. For WFR-MFM, whose code is not public, we reimplemented the published algorithm on the released code of its predecessor, WFR-FM; rescoring WFR-MFM with importance weights changed population energy distance by at most 0.032 without affecting any ranking (Supplementary Note 3). Training settings were fixed before any comparison (Supplementary Table 2). The baseline networks have 0.20 to 0.63 million parameters.

Two naive forecasts in the main benchmark (Fig. 2a), which need no training, carry forward the observed cells of the previous time point or of the first time point (leaving the source cells unmoved).

For per-cell fate, the four snapshot baselines (OT-CFM, PRESCIENT, PI-SDE and scDiffEq) predict 64 samples per source, as scCouple does. On real data, scDiffEq^6^ enters only this comparison. WOT (default)^20^ solves WOT’s unbalanced transport problem on median-normalized squared distances, with an entropic regularization parameter of 0.05, marginal penalties of 1 and 50 and the same Sinkhorn solver as the projection. Source masses are 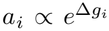 and target masses uniform, and couplings are chained through day 4. Its day-4 and day-6 target pools on LARRY are 12,000 train-split cells per step drawn outside every test clone (the same clone-disjoint target pool used by CoSpar), and the test progenitors enter only as sources of its transport problem.

CoSpar^66^ (version 0.5.0; CoSpar (default) in figures and tables) infers separate day-2-to-day-4 and day-2-to-day-6 transition maps with its state-only method and package defaults, on the same cells and representation as WOT. We ran it with its default shortest-path distances, separately for test and calibration sources, excluded the cells of test clones from its target pool and obtained its fate predictions as for WOT.

CADENCE^114^, a recent model of individual dynamics, was not included because its training code was not publicly available.

Baseline checkpoint selection, the ZESTA learning-rate adjustment for PRESCIENT, growth-weight-matched PRESCIENT (+KEGG), scDiffEq training and positive-control verification, the lineage-supervised regression, WOT (inductive), the seven-gene marker score, clone-size-stratified dispersion, the 128-dimensional SDE diffusion-scale diagnostic and CellTempo are detailed in Supplementary Note 3.

### Population metrics

We scored population predictions against the test cells of each target time. The sources are all test-split cells of the source time; baselines give one prediction per source and scCouple eight. For each target time, the target cells (test split, at most 20,000) and the predictions of every method and seed are subsampled without replacement to one common size, that of the smallest of these sets, so that all methods are scored on equally many cells although scCouple draws eight samples per source. The energy distance is the U-statistic of equation (4). As in BranchSBM^14^, MMD^2^ is the biased V-statistic with Gaussian kernels of bandwidths *σ* ∈ *{*0.01, 0.1, 1, 10, 100*}* on all 128 dimensions. The Wasserstein distance *W*_2_ is the square root of the exact optimal-transport cost under a squared Euclidean ground cost. The variance ratio divides the total predicted variance by the total target variance. In the main benchmark, every later observed time is predicted from the test cells of the earliest, and scores are averaged over target times. The models have seen the training cells of these later times, so this benchmark scores predictions for held-out cells at observed time points, whereas the held-out time points of Extended Data Fig. 3d are withheld from dynamics training. The contraction-sensitivity test (Extended Data Fig. 3b) is described in Supplementary Note 3.

### Per-cell fate metrics

Each test progenitor receives 64 samples at the target time, drawn in a single step with Δ equal to the interval from the source time (4 days for LARRY day 6, 2 days for LARRY day 4, 18 days for CellTag-multi reprogramming day 21 and 2.5 days for CellTag-multi LSK day 5) using the best-validation checkpoint and noise seeded by the training seed. A 20-nearest-neighbour classifier fitted on annotated reference cells in training-split z-scored coordinates assigns each sample a fate class. On LARRY, the reference cells are the 84,219 training-split cells of all three days (with the 11 published annotations collapsed to six fate classes: Undifferentiated, Neutrophil, Monocyte, Baso/Mast/Eos, Meg/Erythroid and Lymphoid/Ccr7_DC/pDC), and the classifier reached an accuracy of 0.931 on 30,792 held-out annotated cells; on CellTag-multi reprogramming, the reference cells are the annotated target-time cells of training clones; and on CellTag-multi LSK, they are the 34,467 annotated day-5.0 training-split cells, reaching an accuracy of 0.938 on 4,499 held-out annotated validation cells. The predicted fate distribution is smoothed as 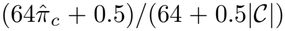. For transport methods, the fate distribution comes from the annotations of the later cells to which each source is coupled, smoothed in the same way.

For a test clone *c* with *m*_*c*_ relatives of annotated fates 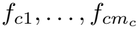, the information gain^63,64^ over the population composition *π*_0_ is

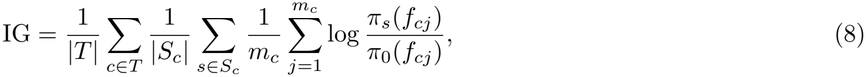

in nats per clonal relative. Here *S*_*c*_ is the set of the clone’s test progenitors, *π*_*s*_ the calibrated predicted fate distribution of source *s* and *T* the set of test clones, each weighted equally. On LARRY, *π*_0_ is the later fate composition of the clone of each barcoded day-2 training source outside the test and calibration clones, averaged over these sources (1,033 sources in 837 clones at day 6 and 1,345 in 1,041 at day 4), so that each source, rather than each later cell, carries equal weight. It is smoothed in the same way as the predictions and is not recalibrated. On CellTag-multi reprogramming, *π*_0_ is defined in the same way from the day-3 cells of training clones with annotated day-21 relatives (625 cells in 252 clones), and on CellTag-multi LSK from the barcoded day-2.5 training sources outside the test and calibration clones (1,017 sources in 852 clones).

To place all methods on one probability scale, we recalibrated every method’s predictions as 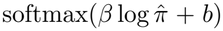, with a temperature *β* ∈ [0, 10]^115^ and |*C*| − 1 class biases (*b*_0_ = 0) fitted per method and seed on the calibration clones by minimizing clone-weighted cross-entropy plus 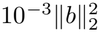 with L-BFGS-B. Extended Data Table 2 also reports the information gain without recalibration, equation (8) with the smoothed predicted distribution in place of *π*_*s*_. The shuffle control of Fig. 3c permutes the calibrated predictions across the 250 day-2 test progenitors scored at day 6 in LARRY (1,000 permutations, shared by all methods and seeds; each seed, Extended Data Fig. 6d). Such permutations leave every population score unchanged. Actual minus shuffled is the information gain minus its mean over permutations.

The area under the receiver operating characteristic curve (AUC) measures how well the predicted fate bias, 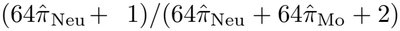, ranks neutrophil-biased above monocyte-biased clones among the 168 of the 250 test progenitors scored at day 6 whose clones have neutrophil or monocyte relatives at day 4 or 6. The Pearson correlation *r* relates it to clonal fate bias, the share of neutrophils among a clone’s neutrophil and monocyte relatives, over the sets of progenitors described below. Both are computed from each seed’s uncalibrated predictions 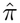 and averaged over seeds.

Two of the three sets of progenitors scored in Fig. 4c follow the definitions of Weinreb and colleagues^3^, 204 Cd34^+^ and 331 day-2 progenitors, the latter being the test progenitors whose clones have neutrophil or monocyte relatives at day 4 or 6, and the third is CoSpar’s 252 cells^66^. All three use the clonal fate bias defined above. The rounds from the pretrained start, the generator–objective pairs of Fig. 5a and the changed models of Extended Data Fig. 7c were scored on the same sets and by the same AUC (Extended Data Figs. 6a and 7c). PRESCIENT correlation verification is given in Supplementary Note 3.

For the single-fate collapse (labelled All samples in one fate (%) in Fig. 5e), we drew min(*m*, 64) samples without replacement 20 times for each test progenitor, where *m* is the number of relatives in its clone. We compared the share of sources whose samples all fall in one fate with the same share among the clones’ relatives. Resolution, dominant-fate accuracy, expected calibration error and diffusion-pseudotime maturity terciles (Extended Data Table 2 and Extended Data Fig. 6c,e,g) are defined in Supplementary Note 3.

### Toy double well and downstream analyses

The toy double-well benchmark (Fig. 3a,b and Extended Data Fig. 5), example bipotent progenitor selection (Fig. 5d and Extended Data Fig. 8a), nearest-cell spatial and layout displays (Fig. 2d and Extended Data Figs. 2 and 8), potential-landscape and decoded-expression analyses (Fig. 6a,b) and CellTag-multi reprogramming correlations (Extended Data Fig. 6f) are detailed in Supplementary Note 4.

### Gene analyses

For each of the 6,452 genes detected in at least 5% of the 939 day-2 test progenitors, we computed the Spearman correlation of its day-2 expression with the predicted fate bias of round 2 and with clonal fate bias, both over the 331 sources whose clones had neutrophil or monocyte relatives at day 4 or 6. Round 0 and WOT were treated the same way. The two resulting gene rankings were compared by rank correlation, with 200 clone-bootstrap resamples. Fig. 6c shows all genes and colours the 50 with the most positive and the 50 with the most negative correlation with the predicted fate bias; named are the genes of the marker score and the transcription factors of Fig. 6f among them, and *Cd74* and *Ccr2*, the two genes with the most negative correlation. Extended Data Fig. 6h shows the same for round 0 and WOT.

For Fig. 6d, we grouped the test clones by the fates of their day-6 relatives (monocytes but no neutrophils, neutrophils but no monocytes, both or neither) and evaluated equation (8) at day 6 for round 0 and for round 2 with *T* restricted to each class. The 95% CIs resample the clones of a class, and the difference between the two rounds is paired over the same resamples.

For Fig. 6f and Extended Data Fig. 7d,e, we perturbed the 939 day-2 test progenitors in silico. For a source with state *z* and a gene *g*, the decoder gives the gene’s expression as 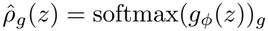. We moved *z* along the unit vector of 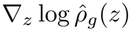 by a distance *η*, raising the gene’s decoded expression, or by −*η*, lowering it, with *η* equal to 0.5, 1 or 2 times the median nearest-neighbour distance of the day-2 cells (1 in Fig. 6f). For Extended Data Fig. 7e, we instead set the gene’s count so that its normalized expression equals the 50th, 90th or 99th percentile over the training cells that detect the gene (the 99th shown) and encoded the perturbed counts with the frozen encoder, which adapts the perturbation of scDiffEq^6^ to counts. Rounds 2 and 0 (three seeds each) drew 64 day-6 samples from the perturbed and from the original state with the same noise, and the 20-nearest-neighbour classifier of the per-cell evaluation assigned their fates. The effect of a perturbation is the change in the predicted fate bias, averaged over seeds and then over sources. The difference between rounds is the effect in the expected direction in round 2 minus that in round 0, paired over sources and averaged over the ten factors. Before scoring, we listed ten transcription factors with an expected direction: seven from perturbation studies, *Gfi1*^67,116,117^ and *Cebpe*^68,118^ towards neutrophils and *Klf4*^119,120^, *Spi1*^67,121^, *Irf8*^69,122^, *Mafb*^70,123^ and *Egr2*^67^ towards monocytes, and *Lmo4, Dach1* and *Mxd1* towards neutrophils, as perturbed in PRESCIENT^4^. We also listed the seven genes of the marker score. As a null distribution, we perturbed 192 random genes matched to the listed genes in day-2 mean expression and detection rate. Direction counts were tested by exact one-sided binomial tests (null probability 0.5), and CIs are percentiles over 2,000 bootstrap resamples of sources.

### Statistics

Day 6, the last sampled day, was fixed in advance as the primary per-cell endpoint. Per-cell CIs are two-sided 95% paired percentile bootstraps over test clones (2,000 resamples, except 200 resamples for the gene-ranking correlations in Gene analyses) on seed-averaged scores, and per-cell *P* values are normal approximations based on the bootstrap standard error. All *P* values are one-sided and test whether scCouple, the named component or pretraining improves the score, except the two-sided paired *t*-tests of the frozen-backbone adapter comparison and where two-sided *P* values are explicitly stated (Supplementary Note 3); *P* values are not adjusted for multiple comparisons except where a Holm adjustment is stated. Because CIs are two-sided 95% intervals (marked by asterisks in figures when they exclude zero) while these *P* values are one-sided, a one-sided *P <* 0.05 can accompany a 95% CI that includes zero. Exact binomial tests of perturbation direction counts use a null probability of 0.5. For Extended Data Fig. 6b, a joint bootstrap resamples clones, seeds and calibration clones together. Correlations on the three sets of progenitors use the same 2,000 clone resamples, and CoSpar’s set, which is scored by cell, resamples cells; differences between rounds, starts or variants are paired over the same resamples.

Population scores are reported as individual seed values with their mean (Fig. 2a,b,e,f), as the range across three seeds (Figs. 2c, 3c and 5c) or as mean ± s.d. over three seeds (Extended Data Table 2 and Supplementary Table 3). We compared scCouple (pretrained) and scCouple (from scratch), as well as the energy distances of the ablations against round 1 (Fig. 5c and Extended Data Fig. 7c), by 95% paired *t* intervals over seeds, pairing seed *k* with seed *k*, because scCouple runs with the same seed share the order of training batches and the noise draws. scCouple models were compared with the best published model of Fig. 2a by one-sided unpaired Welch *t*-tests over the three seeds. Frozen-backbone adapter arms (pretrained versus adapter only, rotation-free noise-matched random, and full random backbones; Fig. 2f and Supplementary Note 3) were compared by two-sided paired *t*-tests over the three seeds, Holm-adjusted across the three time courses for each control. At longer adapter budgets, pretrained and full random backbones were compared by paired *t* intervals over the three seeds. The frozen adapter’s comparisons with full fine-tuning and with the best baseline use normal intervals. Complete test methods, test statistics, degrees of freedom where applicable, effect sizes with 95% CIs, and exact *P* values (one-sided, two-sided or both, as applicable) for all statistical tests reported in this paper are provided in the Source Data.

### Use of large language models

Large language models (Claude, Anthropic; GPT models, OpenAI) were used to draft and edit the text and to write code, including the scripts that render the figures from the data. The authors checked all outputs and take full responsibility for the content of this article.

### Reporting summary

Further information on research design is available in the Nature Portfolio Reporting Summary linked to this article.

## Data availability

All data analysed in this study are public. LARRY (Weinreb et al.^3^) is available from the Gene Expression Omnibus (GEO) under accession GSE140802, and Veres et al.^53^ under GSE114412. ZESTA^54^ is available from STOmicsDB (STDS0000057), with raw data in the CNGB Sequence Archive (CNP0002220). CellTag-multi^18^ is available from GEO under accessions GSE216518 (fibroblast reprogramming) and GSE216606 (LSK haematopoiesis), both part of SuperSeries GSE216521, and Watermelon (Oren et al.^55^) under GSE150949. The other additional time courses are available from GEO under GSE196632 (NOTCH1), GSE147405 (EMT) and GSE213069 (RENGE) and from STOmicsDB under STDS0000058 (MOSTA). The six pretraining time-series files (with accessions) and 15 lineage-tracing studies obtained from scLTdb^81^ are listed in Extended Data Table 1. The pretraining corpus file lists, processed datasets (128-dimensional states, cell tables and splits for ten time courses across nine studies—the nine population benchmarks and CellTag-multi fibroblast reprogramming—plus molecule counts for LARRY and Veres, with download scripts in the code repository for studies whose raw counts are not redistributed; CellTag-multi LSK is encoded directly from GEO GSE216606, with its evaluation outputs archived on Hugging Face), evaluation splits with calibration clones, per-method predictions and figure inputs are publicly available on Hugging Face at *https://huggingface.co/datasets/MufanQiu/scCouple*. The trained count-splitting encoder, pretrained dynamics weights and per-cell fate models for LARRY and CellTag-multi fibroblast reprogramming (rounds 0 to 2, three seeds each) are publicly available on Hugging Face at *https://huggingface.co/MufanQiu/scCouple*. Source data are provided with this paper.

## Code availability

Code for scCouple, its training and evaluation, baseline settings and retrieval scripts, a CPU smoke test and commands that reproduce all data figures and tables are publicly available at *https://github.com/MufanQiu/scCouple*. The trained count-splitting encoder, pretrained dynamics weights and per-cell fate models for LARRY and CellTag-multi fibroblast reprogramming (rounds 0 to 2, three seeds each) are publicly available on Hugging Face at *https:// huggingface*.*co/MufanQiu/scCouple*.

## Acknowledgements

We thank the authors of the public single-cell time-course and lineage-tracing studies and the maintainers of GEO, STOmicsDB and scLTdb for making their datasets publicly available. Computational experiments were supported in part by computing resources at the Department of Computer Science, University of North Carolina at Chapel Hill.

## Author contributions

M.Q. and T.C. conceived the study. M.Q. developed the method, wrote the software, performed the experiments and analyses, prepared the figures and wrote the manuscript. R.Z. designed and prepared the figures, co-wrote the manuscript, curated the datasets, and performed the analyses. G.Z. curated the datasets used for pretraining. Y.X., K.T. and Y.C. reviewed and edited the manuscript. Y.D., Q.L. and T.C. supervised the work. All authors approved the final manuscript.

## Additional information

Correspondence and requests for materials should be addressed to Tianlong Chen or Qi Long.

---

**Extended Data Fig. 1.**
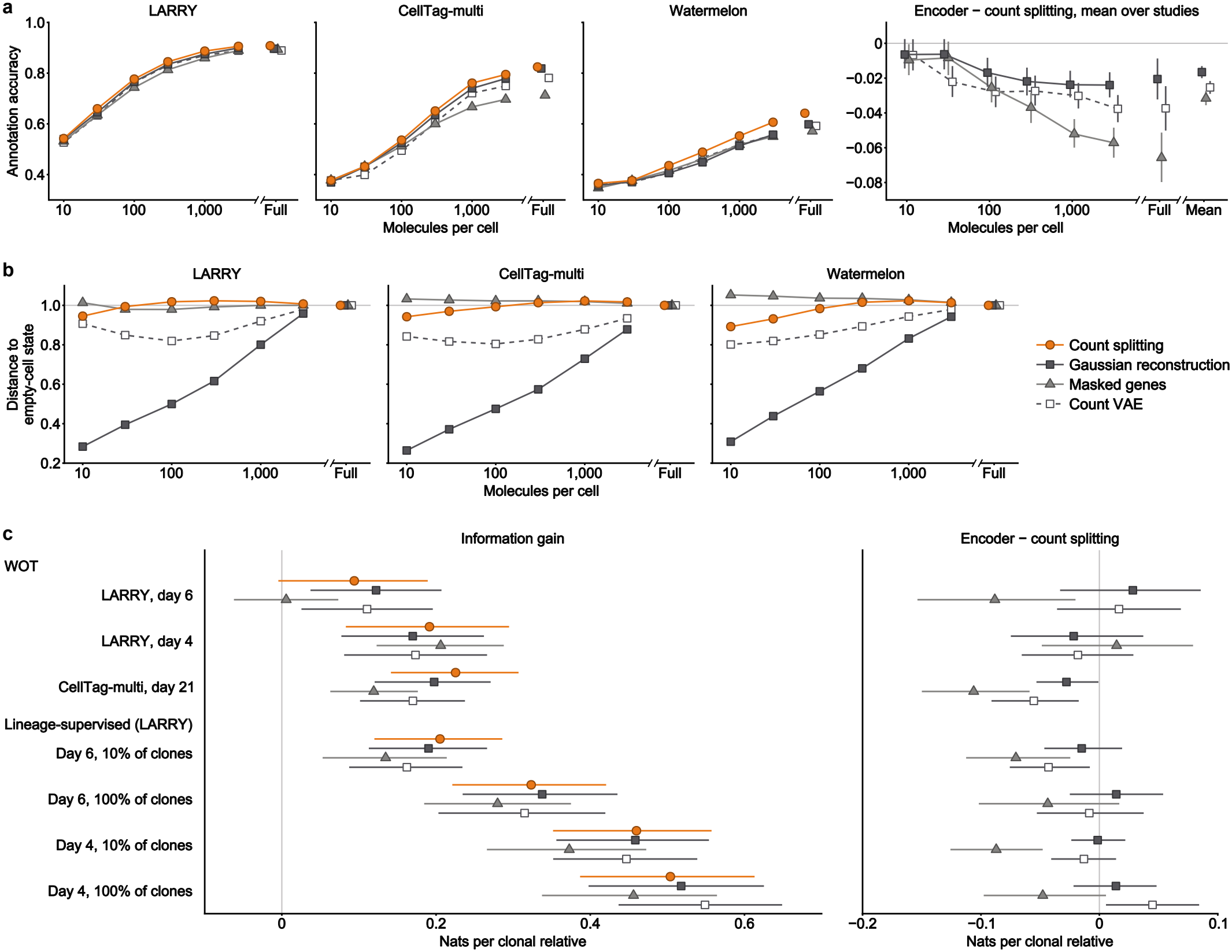
Encoder objectives. Four encoders of identical architecture were trained on the encoder corpus, with one training run per objective (Extended Data Table 1 and Supplementary Note 1). Count splitting is scCouple’s objective, and Count VAE is a negative binomial variational autoencoder. Error bars show 95% bootstrap confidence intervals (CIs) over cells (**a**) or test clones (**c**), with paired CIs for the differences on the right. **a**, Nearest-neighbour annotation accuracy of held-out cells thinned binomially in five repeats (log depth axis). Full denotes unthinned cells (5,163, 27,965 and 10,719 molecules on average for LARRY, CellTag-multi reprogramming and Watermelon). The right panel shows the mean difference from count splitting across the three studies, with Mean averaging the six thinned depths. **b**, Distance from each cell’s state to the empty-cell state relative to full depth, where 1 indicates no collapse. **c**, Information gain of WOT and the lineage-supervised regression in each encoder space (left) and differences from count splitting (right). Most differences have 95% CIs that include zero; seven of the eight that exclude zero favour count splitting, including all three alternative encoders on CellTag-multi reprogramming.

**Extended Data Fig. 2.**
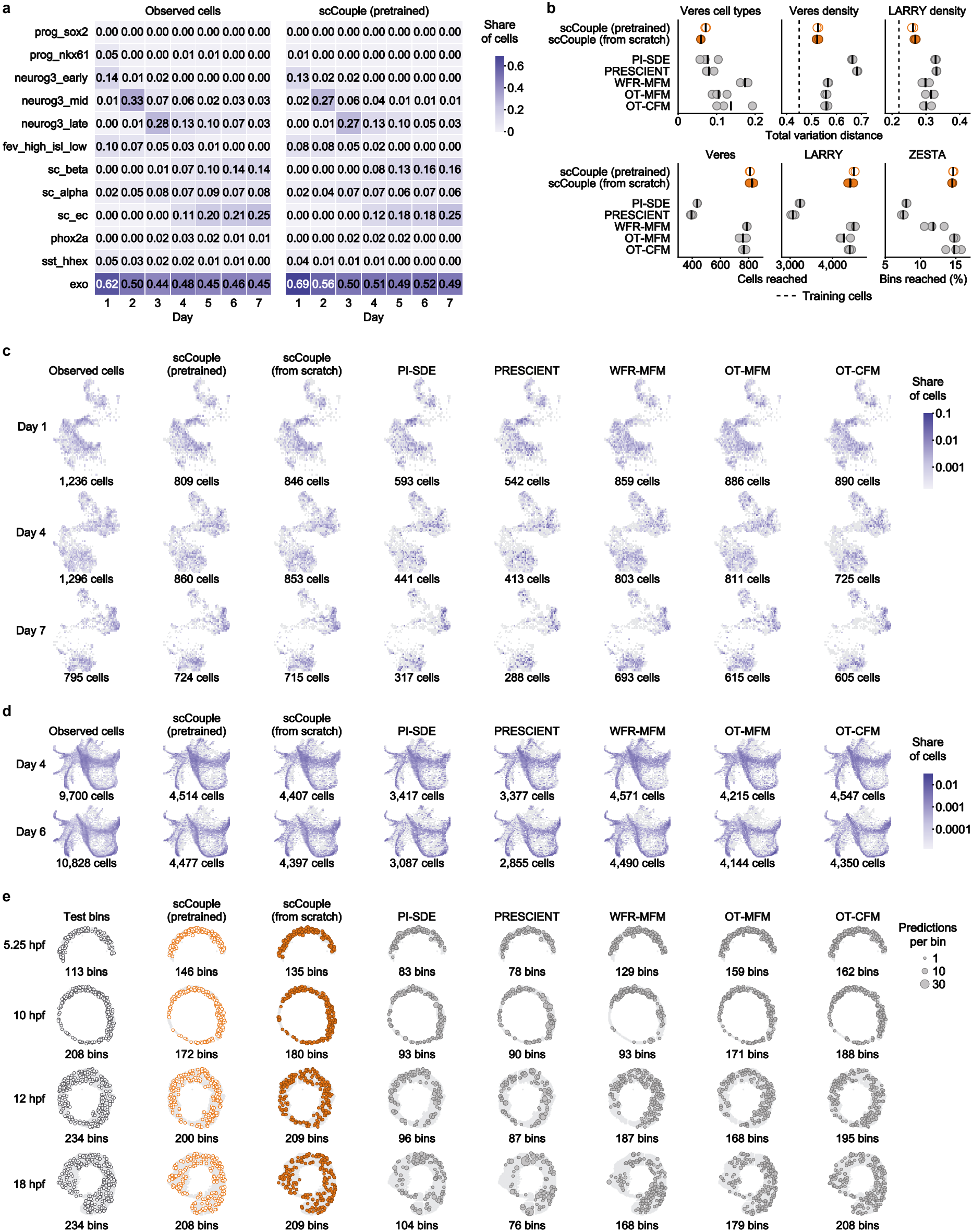
Population predictions drawn as cells. **a**, Veres cell-type composition (days 1–7) for test cells (Observed cells) and scCouple (pretrained) predictions (mean of three seeds), using the dataset’s cluster labels (sc_beta, sc_alpha, sc_ec and exo denote stem-cell-derived *β*-like, *α*-like, enterochromaffin-like and exocrine cells). Both are assigned the majority label of their 20 nearest same-day training cells, which labels more test cells “exo” than their own annotation does. **b**, Top, day-averaged total variation distance for Veres cell types and the densities in **c** and **d**, with dashed lines showing the training cells of each day scored as a prediction. Bottom, cells reached and percentage of ZESTA spatial bins reached averaged over 5.25–18 hours post fertilization (hpf), with 24 hpf in Fig. 2d. Dots show *n* = 3 seeds and ticks show means. **c,d**, Prediction densities (seed 0) on the Veres t-SNE (**c**) and LARRY SPRING (**d**) layouts, with each prediction placed on its nearest same-day training cell (Supplementary Note 4). Grey marks grid cells holding any cell of that day. scCouple’s samples are subsampled to the baselines’ count (1,238 and 5,650), and numbers show test cells or distinct cells reached. **e**, ZESTA sections at 5.25–18 hpf (seed 0), showing scored test bins (all 113 and 208 at 5.25 and 10 hpf; 234 subsampled at 12 and 18 hpf) and 234 predictions per model (a random 234 of 1,872 samples for scCouple). Predictions are placed at their nearest observed spatial bins, so the maps show states rather than spatial positions, and numbers show test bins or bins reached.

**Extended Data Fig. 3.**
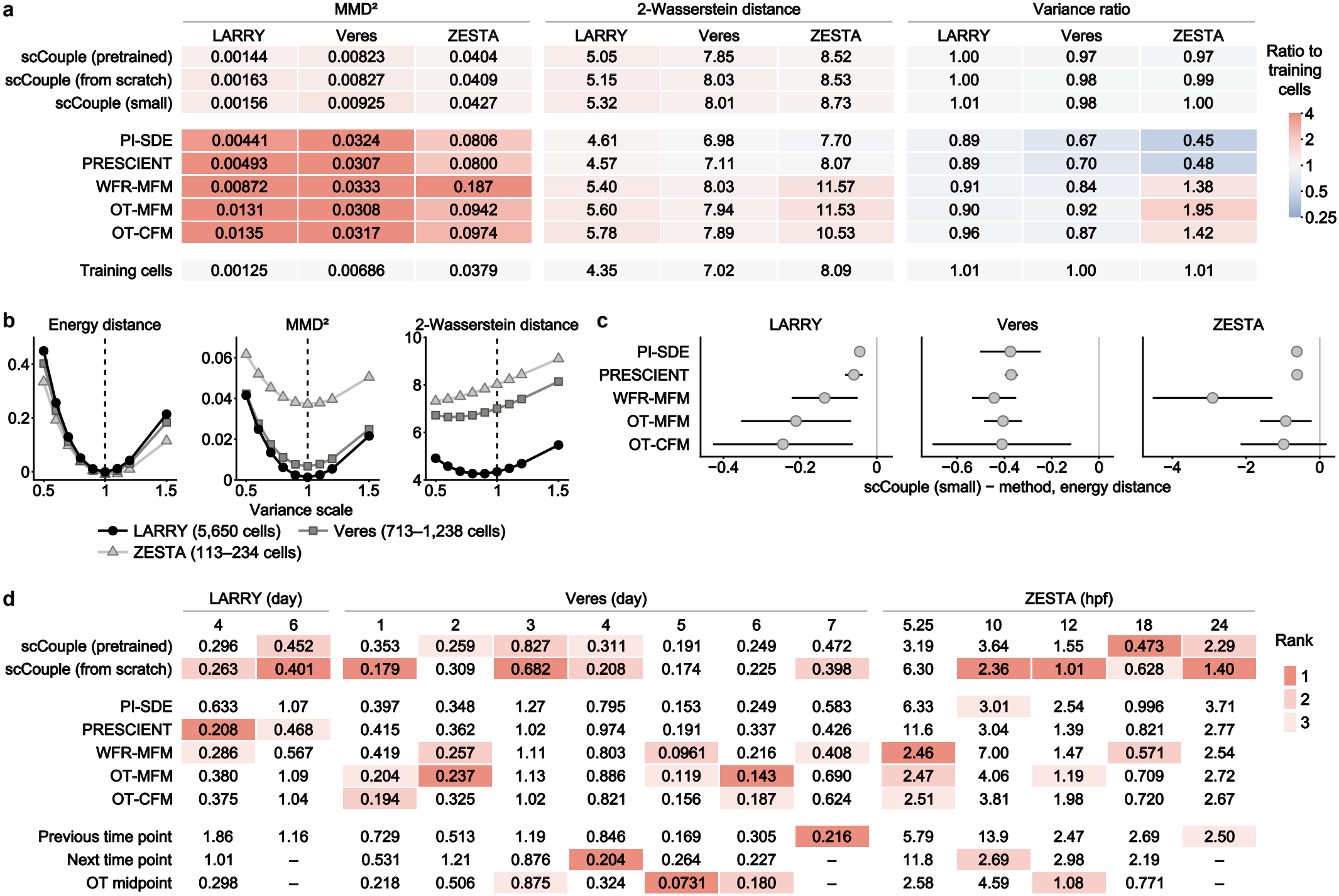
Secondary population scores, a parameter-matched control and held-out time points. **a**–**c**, Population configuration as in Fig. 2a. **a**, Squared maximum mean discrepancy (MMD^2^), 2-Wasserstein distance and variance ratio between predicted and test cells (means of three seeds). The Training cells row scores each target time’s training set as a prediction. Colour shows the ratio to that row (log scale, capped at 0.25 and 4). **b**, Training cells of each target time, not model predictions, are scaled about their mean by variance scale *c*^2^ (Supplementary Note 3) and scored against test cells. Dashed lines mark the observed scale. **c**, Energy distance of scCouple (small) minus each published model from Fig. 2a. Dots show means and horizontal lines show paired *t* 95% confidence intervals over three seeds. **d**, Held-out time points (14 folds), where each withheld time point is predicted from the previous one. Values show mean energy distance over three seeds, and shading marks the top three ranks per time point, including naive forecasts (OT, optimal transport). Dashes indicate no later time point.

**Extended Data Fig. 4.**
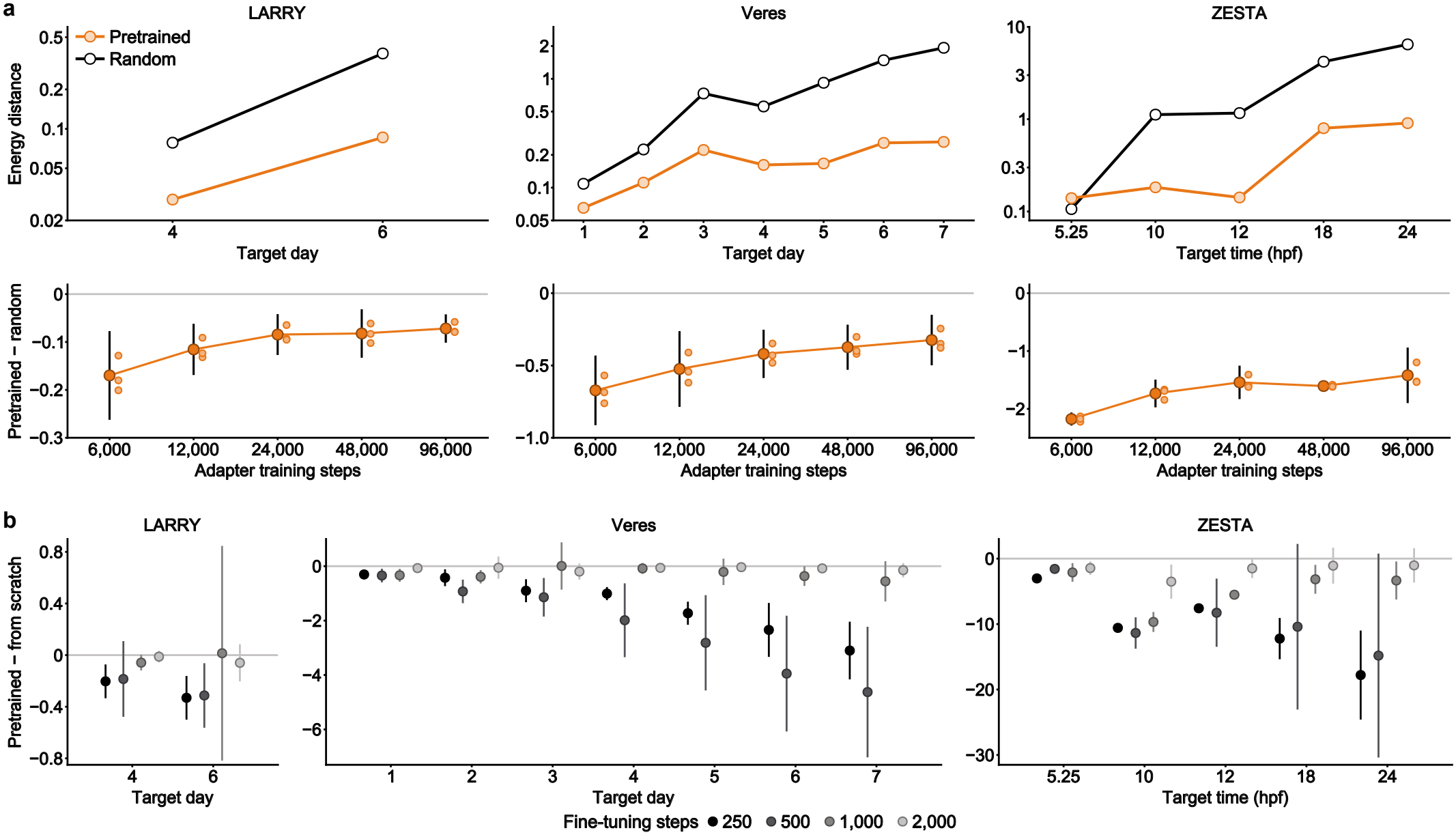
Fine-tuning and frozen backbones in detail. All panels summarize *n* = 3 seeds, and vertical lines show paired *t* 95% confidence intervals. **a**, Frozen pretrained or random backbone with an adapter (Fig. 2f). Top, mean energy distance at each target time after 6,000 adapter training steps (log *y* axis). Bottom, pretrained minus random averaged over target times (log step axis), with large dots showing means and small dots showing individual seeds. **b**, Pretrained minus from scratch at each target time across fine-tuning steps (Fig. 2e), with dots showing mean differences.

**Extended Data Fig. 5.**
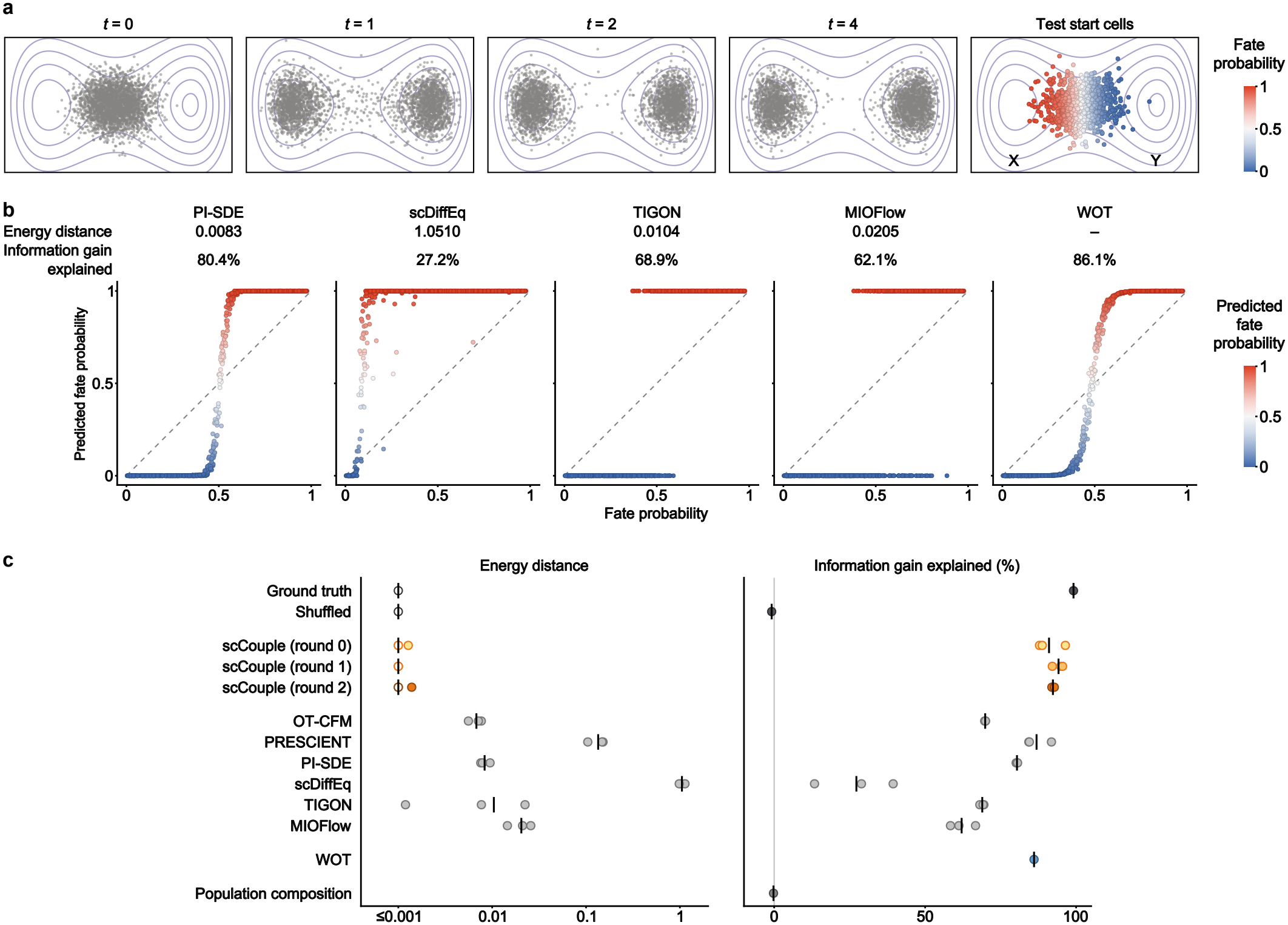
Toy double well. **a**, Double-well potential contours (Supplementary Note 4), training snapshots (grey) and *n* = 1,000 test start cells near the saddle, coloured by their ground-truth probability of reaching well X by *t* = 4. **b**, As in Fig. 3b for the remaining models: points show seed 0 (256 samples per start cell) and values above show seed means. Here WOT is unbalanced entropic transport chained across the snapshots (Supplementary Note 4), and a dash indicates that it generates no cells. **c**, All models and controls, with energy distances on a log scale (values below 0.001 plotted at 0.001) and percentage of attainable information gain explained; Shuffled permutes the ground-truth samples across start cells. Dots show seeds and ticks show means. Population composition assigns every start cell the population’s share of well X.

**Extended Data Fig. 6.**
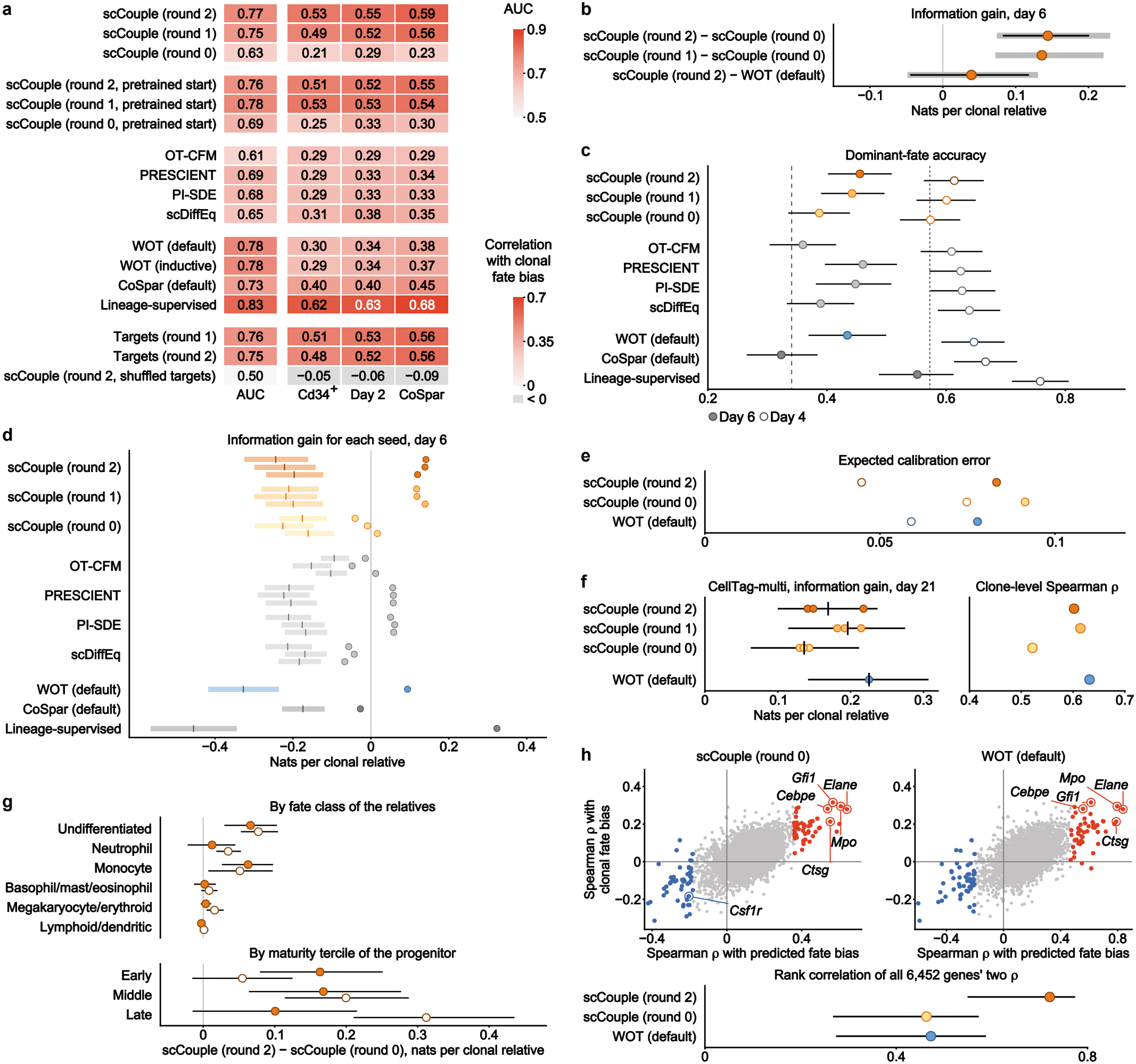
Robustness of the per-cell comparison. Unless stated, panels show LARRY data and intervals are 95% clone-bootstrap confidence intervals (CIs) as in Fig. 4. **a**, AUC (*n* = 168 progenitors) and correlation with clonal fate bias as in Fig. 4a,c. Additional rows show the rounds from a pretrained start, the targets of rounds 1 and 2 scored as predictions (a diagnostic, Fig. 5f), round 2 retrained on shuffled targets (the Shuffled targets control of Fig. 5c, applied to round 2) and WOT (inductive), solved without test progenitors. **b**, Day-6 information gain differences with CIs over clones, seeds and calibration clones jointly (thick bars) or clones only (thin lines, as in Fig. 4a). **c**, Dominant-fate accuracy (Supplementary Note 3; filled circles, day 6; open circles, day 4). Dashed (day 6) and dotted (day 4) lines mark the accuracy of always predicting the most common fate. **d**, Per-seed shuffle control from Fig. 3c at day 6, showing actual information gain (dots) with the 2.5th–97.5th percentile range (bars) and mean (ticks) over 1,000 shuffles. Single runs show one line. **e**, Expected calibration error of recalibrated predictions, with days marked as in **c. f**, CellTag-multi reprogramming at day 21 (*n* = 115 test clones). Left, information gain across seeds (dots), seed means (ticks) and CIs. Right, seed-mean Spearman correlation with clonal reprogramming share. **g**, Round 2 minus round 0 in information gain, decomposed into frequency-weighted additive contributions by fate class (summing to the overall gain) and subgroup means by maturity tercile (Supplementary Note 3), with days marked as in **c. h**, As in Fig. 6c for round 0 and WOT (default), coloured and labelled by each model’s own *ρ* (ringed points label key markers and regulators). Bottom, rank correlation of all 6,452 genes’ two *ρ* values (95% CIs over 200 clone-bootstrap resamples; Methods).

**Extended Data Fig. 7.**
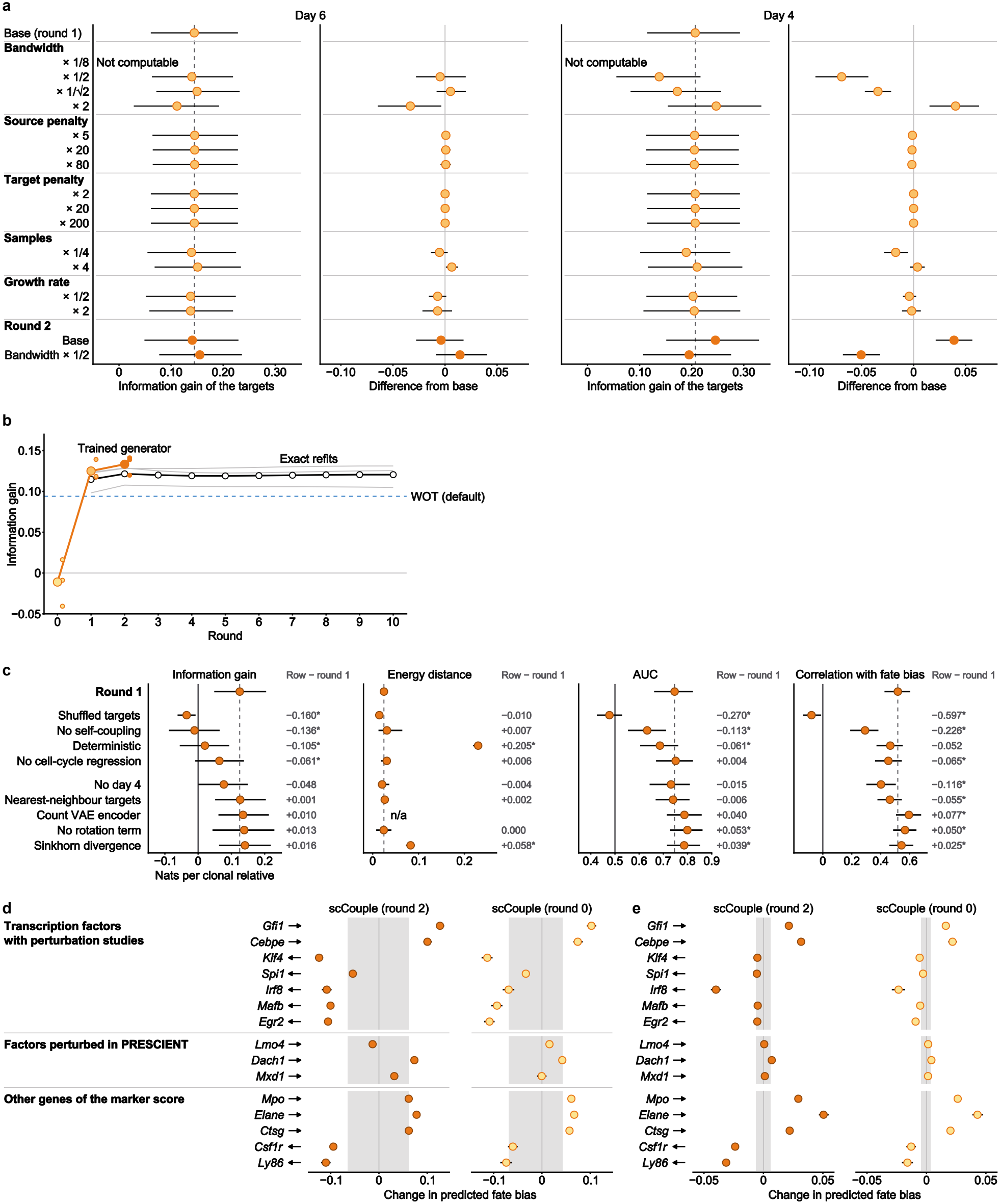
Projection sensitivity, component ablations and in silico perturbations. Data are from LARRY, and intervals are 95% clone-bootstrap confidence intervals (CIs) unless stated. **a**, Information gain of round 1’s targets (Fig. 5f) when one projection setting is varied (Supplementary Note 3; dashed lines, base; source and target penalties are multiples of WOT’s (1, 50) parameters, spanning ×1*/*4 to ×4 around *λ*_1_ = 20 and ×1*/*10 to ×10 around *λ*_2_ = 1,000). Bottom rows show round 2’s targets at base and half bandwidth (latter versus round 2’s base). At 1/8 bandwidth, a coupling row loses all mass (Not computable). **b**, Information gain across rounds for the trained generator and exact refits (Supplementary Note 3; dashed line, WOT (default)). Small dots and grey lines show seeds, and large dots and open circles show seed means. **c**, As in Fig. 5c, adding five ablations (Supplementary Note 3), plus AUC (*n* = 168 progenitors) and correlation with clonal fate bias (*n* = 331 day-2 progenitors). Solid lines mark the population composition, chance and zero, and n/a denotes another representation. **d**, Raising each gene as in Fig. 6f for round 2 and round 0 (0.64 unperturbed), with per-round grey bands. In each round, 9 of 10 transcription factors (*P* = 0.011) and 7 of 7 marker-score genes (*P* = 0.0078) moved as expected; round 2 enlarged the ten factors’ mean shift over round 0 by 0.016 (95% progenitor-bootstrap CI 0.011 to 0.021). **e**, As in **d**, setting each gene’s count to its 99th percentile and re-encoding (Methods). In each round, 10 of 10 transcription factors (*P* = 9.8 × 10^−4^) and 7 of 7 marker-score genes (*P* = 0.0078) moved as expected, by at most 0.051.

**Extended Data Fig. 8.**
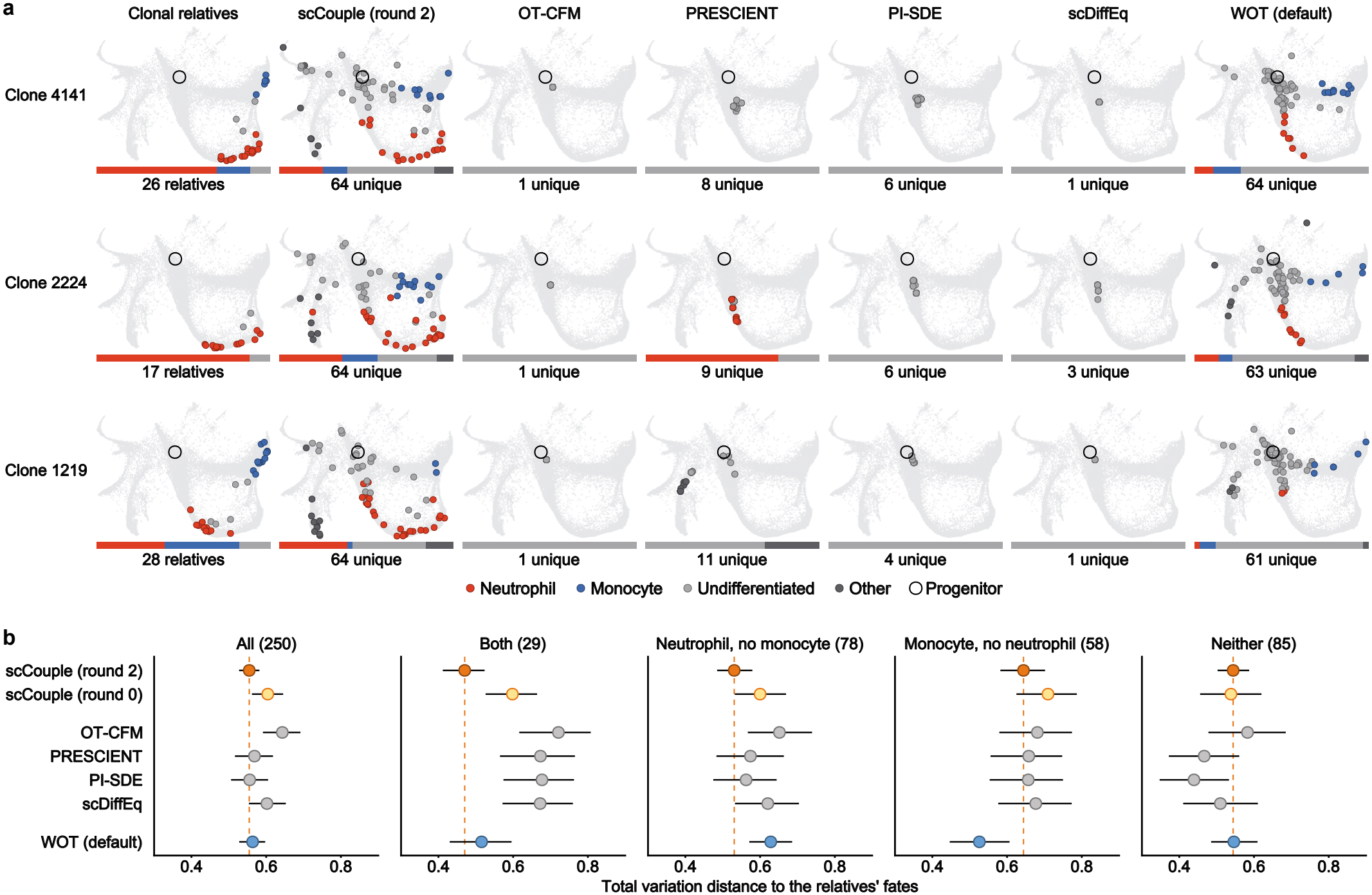
Three bipotent progenitors across models. LARRY day-2 test progenitors are scored at day 6. **a**, Three top-ranked bipotent progenitors ranked by their combined day-4 and day-6 relatives (Supplementary Note 4; clone 2224’s monocyte relatives occur at day 4), showing day-6 relatives and 64 samples per model (seed 0) as in Fig. 5d (which shows clone 4141). For WOT (default), the 64 dots are draws from the progenitor’s transport row rather than generated cells. Bars show the fate composition of the dots, and Other groups the remaining annotated classes. **b**, Mean total variation distance between the fate compositions of 64 samples and day-6 relatives across all *n* = 250 progenitors and the groups of Fig. 6d (progenitor counts in parentheses). Horizontal lines show 95% clone-bootstrap confidence intervals (CIs), and dashed lines mark scCouple (round 2). With few relatives, this distance favours single-fate predictions.

**Extended Data Table 1.**
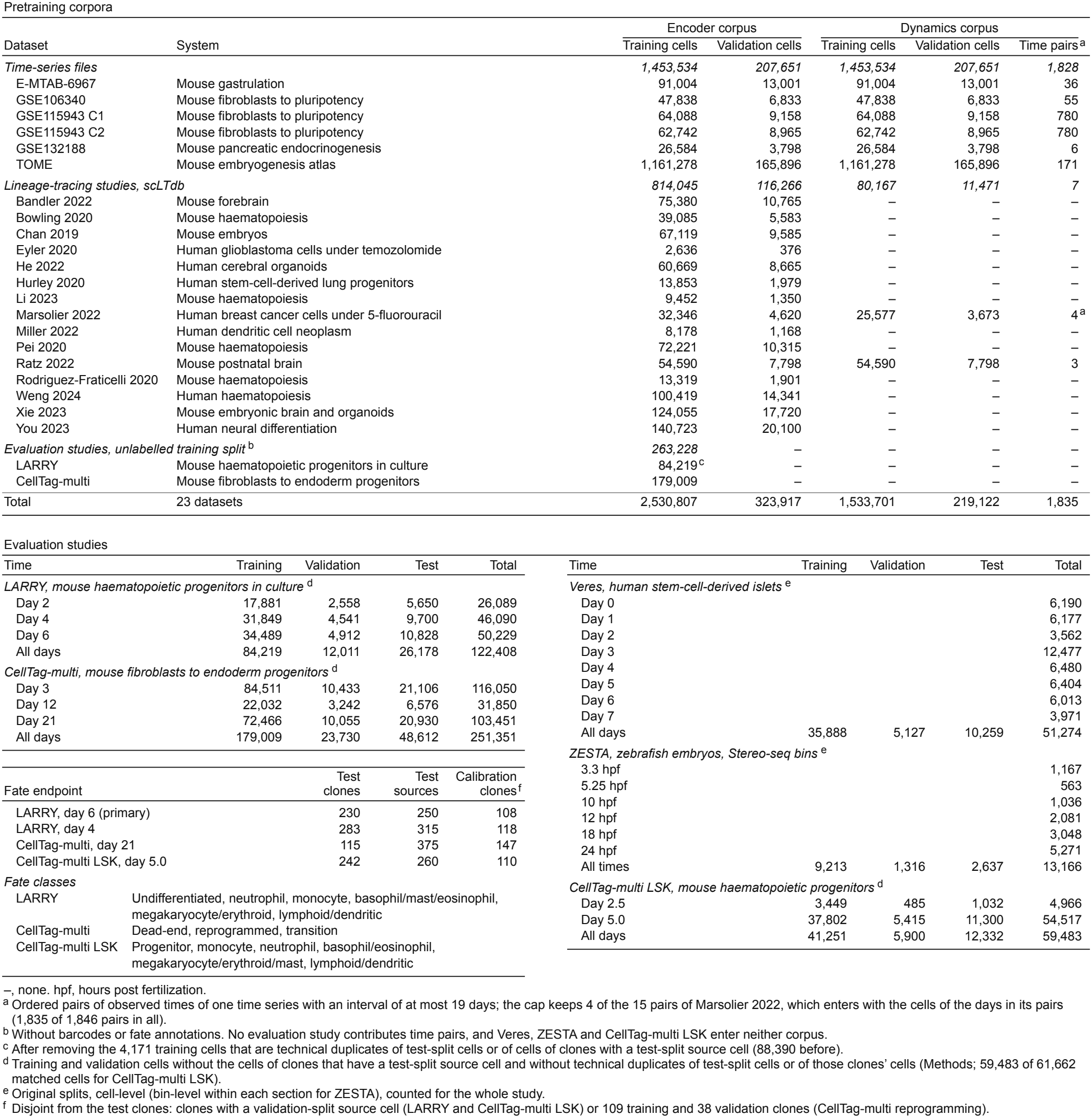
Pretraining corpora and evaluation data. Cell and time-pair counts for the encoder and dynamics pretraining corpora, together with the splits of the five evaluation studies and the per-cell fate endpoints (Methods). Italic rows show group sums. Validation cells come from each time-series file’s validation split or, for scLTdb studies, from one in eight cells of each study, withheld from training. LSK, Lin^−^Sca-1^+^c-Kit^+^.

| Pretraining corpora |  |  |  |  |  |  |
|  |  | Encoder corpus |  | Dynamics corpus |  |  |
| Dataset | System | Training cells | Validation cells | Training cells | Validation cells | Time pairs<sup>a</sup> |
|---|---|---|---|---|---|---|
| *Time-series files* |  | *1,453,534* | *207,651* | *1,453,534* | *207,651* | *1,828* |
| E-MTAB-6967 | Mouse gastrulation | 91,004 | 13,001 | 91,004 | 13,001 | 36 |
| GSE106340 | Mouse fibroblasts to pluripotency | 47,838 | 6,833 | 47,838 | 6,833 | 55 |
| GSE115943 C1 | Mouse fibroblasts to pluripotency | 64,088 | 9,158 | 64,088 | 9,158 | 780 |
| GSE115943 C2 | Mouse fibroblasts to pluripotency | 62,742 | 8,965 | 62,742 | 8,965 | 780 |
| GSE132188 | Mouse pancreatic endocrinogenesis | 26,584 | 3,798 | 26,584 | 3,798 | 6 |
| TOME | Mouse embryogenesis atlas | 1,161,278 | 165,896 | 1,161,278 | 165,896 | 171 |
| *Lineage-tracing studies, scLTdb* |  | *814,045* | *116,266* | *80,167* | *11,471* | *7* |
| Bandler 2022 | Mouse forebrain | 75,380 | 10,765 | – | – | – |
| Bowling 2020 | Mouse haematopoiesis | 39,085 | 5,583 | – | – | – |
| Chan 2019 | Mouse embryos | 67,119 | 9,585 | – | – | – |
| Eyler 2020 | Human glioblastoma cells under temozolomide | 2,636 | 376 | – | – | – |
| He 2022 | Human cerebral organoids | 60,669 | 8,665 | – | – | – |
| Hurley 2020 | Human stem-cell-derived lung progenitors | 13,853 | 1,979 | – | – | – |
| Li 2023 | Mouse haematopoiesis | 9,452 | 1,350 | – | – | – |
| Marsolier 2022 | Human breast cancer cells under 5-fluorouracil | 32,346 | 4,620 | 25,577 | 3,673 | 4<sup>a</sup> |
| Miller 2022 | Human dendritic cell neoplasm | 8,178 | 1,168 | – | – | – |
| Pei 2020 | Mouse haematopoiesis | 72,221 | 10,315 | – | – | – |
| Ratz 2022 | Mouse postnatal brain | 54,590 | 7,798 | 54,590 | 7,798 | 3 |
| Rodriguez-Fraticelli 2020 | Mouse haematopoiesis | 13,319 | 1,901 | – | – | – |
| Weng 2024 | Human haematopoiesis | 100,419 | 14,341 | – | – | – |
| Xie 2023 | Mouse embryonic brain and organoids | 124,055 | 17,720 | – | – | – |
| You 2023 | Human neural differentiation | 140,723 | 20,100 | – | – | – |
| *Evaluation studies, unlabelled training split* <sup>b</sup> |  | *263,228* | – | – | – | – |
| LARRY | Mouse haematopoietic progenitors in culture | 84,219<sup>c</sup> | – | – | – | – |
| CellTag-multi | Mouse fibroblasts to endoderm progenitors | 179,009 | – | – | – | – |
| Total | 23 datasets | 2,530,807 | 323,917 | 1,533,701 | 219,122 | 1,835 |
| Evaluation studies |  |  |  |  |  |  |
| Time | Training | Validation | Test | Total |  |  |
| *LARRY, mouse haematopoietic progenitors in culture* <sup>d</sup> |  |  |  |  |  |  |
| Day 2 | 17,881 | 2,558 | 5,650 | 26,089 |  |  |
| Day 4 | 31,849 | 4,541 | 9,700 | 46,090 |  |  |
| Day 6 | 34,489 | 4,912 | 10,828 | 50,229 |  |  |
| All days | 84,219 | 12,011 | 26,178 | 122,408 |  |  |
| *CellTag-multi, mouse fibroblasts to endoderm progenitors* <sup>d</sup> |  |  |  |  |  |  |
| Day 3 | 84,511 | 10,433 | 21,106 | 116,050 |  |  |
| Day 12 | 22,032 | 3,242 | 6,576 | 31,850 |  |  |
| Day 21 | 72,466 | 10,055 | 20,930 | 103,451 |  |  |
| All days | 179,009 | 23,730 | 48,612 | 251,351 |  |  |
| Fate endpoint |  | Test clones | Test sources | Calibration clones<sup>f</sup> |  |  |
| LARRY, day 6 (primary) |  | 230 | 250 | 108 |  |  |
| LARRY, day 4 |  | 283 | 315 | 118 |  |  |
| CellTag-multi, day 21 |  | 115 | 375 | 147 |  |  |
| CellTag-multi LSK, day 5.0 |  | 242 | 260 | 110 |  |  |
| *Fate classes* |  |  |  |  |  |  |
| LARRY | Undifferentiated, neutrophil, monocyte, basophil/mast/eosinophil, megakaryocyte/erythroid, lymphoid/dendritic |  |  |  |  |  |
| CellTag-multi | Dead-end, reprogrammed, transition |  |  |  |  |  |
| CellTag-multi LSK | Progenitor, monocyte, neutrophil, basophil/eosinophil, megakaryocyte/erythroid/mast, lymphoid/dendritic |  |  |  |  |  |
| Time | Training | Validation | Test | Total |  |  |
| *Veres, human stem-cell-derived islets* <sup>e</sup> |  |  |  |  |  |  |
| Day 0 |  |  |  | 6,190 |  |  |
| Day 1 |  |  |  | 6,177 |  |  |
| Day 2 |  |  |  | 3,562 |  |  |
| Day 3 |  |  |  | 12,477 |  |  |
| Day 4 |  |  |  | 6,480 |  |  |
| Day 5 |  |  |  | 6,404 |  |  |
| Day 6 |  |  |  | 6,013 |  |  |
| Day 7 |  |  |  | 3,971 |  |  |
| All days | 35,888 | 5,127 | 10,259 | 51,274 |  |  |
| *ZESTA, zebrafish embryos, Stereo-seq bins* <sup>e</sup> |  |  |  |  |  |  |
| 3.3 hpf |  |  |  | 1,167 |  |  |
| 5.25 hpf |  |  |  | 563 |  |  |
| 10 hpf |  |  |  | 1,036 |  |  |
| 12 hpf |  |  |  | 2,081 |  |  |
| 18 hpf |  |  |  | 3,048 |  |  |
| 24 hpf |  |  |  | 5,271 |  |  |
| All times | 9,213 | 1,316 | 2,637 | 13,166 |  |  |
| *CellTag-multi LSK, mouse haematopoietic progenitors* <sup>d</sup> |  |  |  |  |  |  |
| Day 2.5 | 3,449 | 485 | 1,032 | 4,966 |  |  |
| Day 5.0 | 37,802 | 5,415 | 11,300 | 54,517 |  |  |
| All days | 41,251 | 5,900 | 12,332 | 59,483 |  |  |

–, none. hpf, hours post fertilization.
<sup>a</sup> Ordered pairs of observed times of one time series with an interval of at most 19 days; the cap keeps 4 of the 15 pairs of Marsolier 2022, which enters with the cells of the days in its pairs (1,835 of 1,846 pairs in all).
<sup>b</sup> Without barcodes or fate annotations. No evaluation study contributes time pairs, and Veres, ZESTA and CellTag-multi LSK enter neither corpus.
<sup>c</sup> After removing the 4,171 training cells that are technical duplicates of test-split cells or of cells of clones with a test-split source cell (88,390 before).
<sup>d</sup> Training and validation cells without the cells of clones that have a test-split source cell and without technical duplicates of test-split cells or of those clones’ cells (Methods; 59,483 of 61,662 matched cells for CellTag-multi LSK).
<sup>e</sup> Original splits, cell-level (bin-level within each section for ZESTA), counted for the whole study.
<sup>f</sup> Disjoint from the test clones: clones with a validation-split source cell (LARRY and CellTag-multi LSK) or 109 training and 38 validation clones (CellTag-multi reprogramming).

**Extended Data Table 2.** Per-cell results in full. Values are from LARRY’s per-cell fate configuration (Fig. 1e) at days 6 (pre-specified primary endpoint) and 4, underlying Figs. 3c and 4a (Methods). Brackets show 95% clone-bootstrap confidence intervals of seed means, and dashes indicate no generated cells. WOT (default), CoSpar (default), CellTempo (zero-shot) and Lineage-supervised are single runs, whereas other rows summarize three seeds. Energy distance (mean ± s.d.) scores predictions from all 5,650 day-2 test cells against the test cells of the target day. Fig. 2a scores the population configuration, so its values differ. Information gain over the population composition covers 250 progenitors (230 clones) at day 6 and 315 (283) at day 4. Methods are compared by Actual (recalibrated predictions); Actual − shuffled is a shuffle control that subtracts the mean over 1,000 shuffles of predictions among progenitors, and Uncalibrated uses smoothed predictions before recalibration. AUC (day 6) separates neutrophil- from monocyte-biased clones across 168 progenitors. Resolution is the discrimination term of the recalibrated logarithmic score (0.023 at day 6 and 0.015 at day 4 for a constant prediction; Supplementary Note 3).

| Day 6 |  |  |  |  |  |  |
|  |  | Information gain (nats per clonal relative) |  |  |  |  |
| Method | Energy distance | Actual | Actual − shuffled | Uncalibrated | AUC | Resolution |
|---|---|---|---|---|---|---|
| scCouple (round 2) | 0.026 ± 0.021 | 0.133 [0.055, 0.213] | 0.354 [0.276, 0.428] | 0.064 [−0.045, 0.165] | 0.773 [0.696, 0.842] | 0.171 [0.124, 0.247] |
| scCouple (round 1) | 0.025 ± 0.007 | 0.125 [0.048, 0.205] | 0.334 [0.261, 0.407] | −0.024 [−0.154, 0.102] | 0.747 [0.662, 0.822] | 0.164 [0.118, 0.238] |
| scCouple (round 0) | 0.031 ± 0.029 | −0.011 [−0.088, 0.065] | 0.177 [0.105, 0.244] | −0.668 [−0.851, −0.493] | 0.633 [0.554, 0.711] | 0.069 [0.047, 0.116] |
| OT-CFM | 0.283 ± 0.097 | −0.017 [−0.077, 0.042] | 0.100 [0.054, 0.144] | −1.650 [−1.893, −1.416] | 0.614 [0.540, 0.685] | 0.055 [0.038, 0.096] |
| PRESCIENT | 0.099 ± 0.023 | 0.057 [−0.024, 0.135] | 0.270 [0.193, 0.342] | −1.153 [−1.415, −0.918] | 0.686 [0.604, 0.761] | 0.112 [0.075, 0.163] |
| PI-SDE | 0.039 ± 0.005 | 0.057 [−0.020, 0.132] | 0.242 [0.172, 0.309] | −1.163 [−1.418, −0.910] | 0.680 [0.600, 0.752] | 0.109 [0.072, 0.175] |
| scDiffEq | 0.845 ± 0.146 | −0.056 [−0.130, 0.014] | 0.133 [0.072, 0.192] | −1.485 [−1.713, −1.262] | 0.655 [0.580, 0.727] | 0.051 [0.031, 0.091] |
| CellTempo (zero-shot) | 1.996 | 0.029 [−0.017, 0.074] | 0.114 [0.074, 0.153] | −0.183 [−0.276, −0.095] | 0.558 [0.470, 0.643] | 0.067 [0.044, 0.117] |
| WOT (default) | – | 0.094 [−0.005, 0.189] | 0.421 [0.323, 0.517] | −0.078 [−0.215, 0.052] | 0.778 [0.694, 0.853] | 0.159 [0.107, 0.236] |
| CoSpar (default) | – | −0.027 [−0.099, 0.046] | 0.147 [0.087, 0.206] | −0.465 [−0.617, −0.314] | 0.732 [0.653, 0.809] | 0.073 [0.049, 0.127] |
| Lineage-supervised | – | 0.323 [0.221, 0.421] | 0.778 [0.674, 0.881] | 0.335 [0.235, 0.430] | 0.829 [0.764, 0.887] | 0.351 [0.283, 0.451] |
| Day 4 |  |  |  |  |  |  |
|  |  | Information gain (nats per clonal relative) |  |  |  |  |
| Method | Energy distance | Actual | Actual − shuffled | Uncalibrated | Resolution |  |
| scCouple (round 2) | 0.018 ± 0.015 | 0.228 [0.143, 0.305] | 0.525 [0.438, 0.606] | 0.172 [0.075, 0.262] | 0.258 [0.195, 0.339] |  |
| scCouple (round 1) | 0.021 ± 0.016 | 0.203 [0.124, 0.278] | 0.455 [0.377, 0.526] | 0.087 [−0.022, 0.185] | 0.232 [0.174, 0.311] |  |
| scCouple (round 0) | 0.017 ± 0.011 | 0.040 [−0.038, 0.118] | 0.223 [0.155, 0.288] | −0.438 [−0.598, −0.281] | 0.091 [0.056, 0.150] |  |
| OT-CFM | 0.074 ± 0.025 | 0.056 [−0.020, 0.133] | 0.239 [0.176, 0.303] | −0.813 [−1.027, −0.599] | 0.104 [0.066, 0.162] |  |
| PRESCIENT | 0.070 ± 0.007 | 0.088 [−0.012, 0.188] | 0.422 [0.330, 0.511] | −0.611 [−0.832, −0.402] | 0.154 [0.096, 0.221] |  |
| PI-SDE | 0.061 ± 0.007 | 0.109 [0.016, 0.202] | 0.374 [0.295, 0.454] | −0.603 [−0.826, −0.384] | 0.159 [0.100, 0.228] |  |
| scDiffEq | 0.363 ± 0.058 | 0.063 [−0.015, 0.138] | 0.292 [0.224, 0.358] | −0.606 [−0.796, −0.425] | 0.107 [0.069, 0.175] |  |
| CellTempo (zero-shot) | 1.160 | 0.155 [0.107, 0.201] | 0.260 [0.218, 0.301] | 0.062 [0.000, 0.118] | 0.196 [0.156, 0.259] |  |
| WOT (default) | – | 0.191 [0.083, 0.295] | 0.619 [0.516, 0.716] | 0.027 [−0.112, 0.148] | 0.246 [0.169, 0.335] |  |
| CoSpar (default) | – | 0.077 [−0.039, 0.192] | 0.480 [0.385, 0.571] | 0.022 [−0.100, 0.137] | 0.183 [0.117, 0.260] |  |
| Lineage-supervised | – | 0.504 [0.387, 0.613] | 1.353 [1.231, 1.468] | 0.533 [0.425, 0.634] | 0.547 [0.473, 0.645] |  |

