## Supplementary Information for "Learning each cell’s fate from unpaired single-cell snapshots with a self-coupled generative model"


### Supplementary Note 1 | Gene vocabulary, technical duplicate removal, additional time courses and encoder comparison

#### Orthologue gene vocabulary and symbol mapping

All datasets are projected onto a fixed canonical vocabulary of 16,485 mouse genes with one-to-one human orthologues (ordered by the corpus unified gene list). Source genes are matched case-insensitively to canonical mouse symbols, one-to-one human orthologue symbols and recorded aliases; raw counts of multiple source symbols mapping to the same vocabulary slot are summed, unmatched vocabulary slots are set to zero, and library-size normalization to $10^4$ is computed over the mapped vocabulary prior to $\log(1+\cdot)$ transformation. Under this rule, human islet data (Veres) fill 13,715 of 16,485 slots, zebrafish embryo sections (ZESTA) fill 9,547 slots, and mouse CellTag-multi LSK data fill 15,603 slots (Supplementary Note 3).

#### Technical duplicate removal in LARRY

The duplicates arise in LARRY's public data, where cells from two sequencing libraries of the same experiment, day and culture well can share a cell barcode. In most such pairs, the molecules of one cell were split between the two libraries. We removed every training cell paired in this way with an excluded cell (4,171 cells); CellTag-multi reprogramming has no such pairs. In all, 8,479 training and validation cells were removed, leaving the 122,408 of LARRY's 130,887 cells counted in Extended Data Table 1.

#### Additional zero-shot time courses

Before seeing any result, we chose the additional time courses (Supplementary Table 3) from public time courses with raw counts at three or more time points keeping at least 100 test cells after quality control and no cell in either pretraining corpus; one audited candidate, PC9 lung cancer cells treated with erlotinib (Aissa et al., GEO GSE134839), was excluded before training under this time-point rule. Watermelon follows PC9 lung adenocarcinoma cells treated with osimertinib on days 0, 3, 7 and 14 (GEO GSE150949; 56,419 cells)[1]; its day-14 cells were sequenced in three sorted fractions, so that day's composition is set by the sorting. NOTCH1 wild type and NOTCH1 knockout follow wild-type and homozygous *NOTCH1*-knockout human induced pluripotent stem cells differentiating into cardiomyocytes on days 0, 2, 5, 10, 14 and 30 (GEO GSE196632; 12,436 and 12,564 cells)[2], each genotype as a separate time course; the released matrix holds Seurat-normalized values, from which we recovered integer counts exactly with each cell's total count, and it omits mitochondrial genes. EMT follows A549 lung adenocarcinoma cells induced by TGFB1 to undergo epithelial-to-mesenchymal transition at 0 and 8 hours and 1, 3 and 7 days (GEO GSE147405; 3,133 cells)[3]; the samples taken after TGFB1 withdrawal were not used. RENGE follows human induced pluripotent stem cells in a single-cell CRISPR knockout screen of 23 pluripotency transcription factors, 2, 3, 4 and 5 days after transduction (GEO GSE213069; 25,293 cells)[4]; each day's cells were pooled over guide RNAs. MOSTA follows mouse embryos from embryonic day 9.5 to 16.5, one Stereo-seq section a day, in 363,045 bins of $50 \times 50$ spots (CNGB STOmicsDB STDS0000058)[5], which are predicted bin by bin as for ZESTA. Each time course was encoded zero-shot, split per time point into 70% training, 10% validation and 20% test cells (bins for MOSTA), and run with the protocol of Veres and ZESTA. This protocol comprises scCouple (pretrained) and scCouple (from scratch) with learning rates chosen on validation cells, three seeds, the same baselines and settings, and test cells scored only after every run had finished.

#### Encoder comparison and depth-downsampling evaluation

To compare encoders (Extended Data Fig. 1), we trained the same architecture with the same schedule on the encoder corpus under four objectives, once each. The objectives are Gaussian reconstruction of log-normalized expression, prediction of masked genes[6,7], the evidence lower bound of a negative binomial variational autoencoder[8] and count splitting. We evaluated each encoder on held-out cells in the top quartile of molecule counts from LARRY, CellTag-multi reprogramming and Watermelon, a lineage-traced cancer study absent from the corpus[1]. These cells were thinned binomially, in five repeats, to an expected 3,000, 1,000, 300, 100, 30 and 10 molecules.

Nearest-neighbour annotation accuracy, a common readout of single-cell representations[7,9], is the share of cells whose Euclidean nearest neighbour among cells at the same depth has the same annotation (cell type, fate class or sorting bin). Collapse is the distance of a cell's state at each depth from the state of an empty cell, relative to that distance at full depth; lower values mean stronger collapse. Confidence intervals (CIs) were computed from 2,000 bootstrap resamples of cells for annotation accuracy and of test clones for per-cell information. We measured per-cell information in each encoder space (Extended Data Fig. 1c) with two methods run in that space, WOT (default) and the lineage-supervised regression trained on 10% or 100% of the training clones.

### Supplementary Note 2 | Mathematical properties of the generator and self-coupling

#### Universal approximation of smooth drifts by the potential–rotation form

The potential–rotation form can approximate any smooth drift. For $z \neq 0$, every smooth drift $v$ can be written as $v = -\nabla U + S(z)z$. To see this, set $U(z) = -\int_0^1 v(sz)^\top z\,ds$ and $w = v + \nabla U$, which satisfies $w^\top z = 0$. The matrix $S(z) = (wz^\top - zw^\top)/\|z\|^2$ then gives $S(z)z = w$, and hence $v = -\nabla U + S(z)z$. This matrix has rank at most two and fits the 16-column form with $\Phi_1 = w/\|z\|^2$, $\Psi_1 = z$ and the other columns zero. Because $w(0) = 0$, multiplying $S$ by a smooth cut-off near the origin changes the drift by an arbitrarily small amount. Given sufficient network capacity to represent $U$, $\Phi$ and $\Psi$, the potential–rotation functional form therefore approximates any smooth drift uniformly on bounded sets.

#### Three mathematical properties of self-coupling

Three properties connect self-coupling to proper scoring rules, expectation–maximization and WOT. First, $\mathbb{E}\,\ell_i = \frac{1}{2} D_E\big(q_\theta(\cdot \mid z_i), Q_i\big) + \text{const}$, and because the energy score is strictly proper[10,11], the expected per-cell score is lowest exactly when the cell's predicted distribution equals its target. Second, as $\lambda_1 \to 0$ and $\lambda_2 \to \infty$, the projection becomes $\Pi^\star_{ij} = b_j k_{ij} / \sum_{i'} k_{i'j}$. If $k_{ij} \propto q_\theta(y_j \mid z_i)$, the column-normalized weights $\Pi^\star_{ij}/b_j = k_{ij} / \sum_{i'} k_{i'j}$ are the expectation-step responsibilities $\gamma_{ij}$ for a model of the observed population as the mixture $\frac{1}{n} \sum_i q_\theta(\cdot \mid z_i)$; row-normalizing into $Q_i(j) \propto b_j \gamma_{ij}$, weighting all sources equally ($1/n$ rather than by posterior row sums $\sum_j b_j \gamma_{ij}$) and fitting each $q_\theta(\cdot \mid z_i)$ with $\ell_i$ plus $\mathcal{L}_{\text{pop}}$ gives an expectation–maximization-like update rather than an exact likelihood-ascending maximization step. Third, for fixed kernel bandwidth $h$, if the model is the identity plus isotropic Gaussian noise of variance $s^2$ in the kernel's coordinates and $K \to \infty$, Methods equation (6) gives the couplings of WOT's entropic unbalanced transport ($\min_{\Pi \geq 0} \langle C, \Pi \rangle - \varepsilon H(\Pi) + \tau_1 \mathrm{KL}(\Pi \mathbf{1} \| a) + \tau_2 \mathrm{KL}(\Pi^\top \mathbf{1} \| b)$, with $H(\Pi) = -\sum_{ij} \Pi_{ij} (\log \Pi_{ij} - 1)$) with squared Euclidean cost in these coordinates and entropic regularization parameter $\varepsilon = 2(s^2 + h^2)$. For $s = 0$, the projection solves exactly WOT's problem; for $s > 0$, convolving the Gaussian kernel multiplies $k_{ij}$ by the constant prefactor $c_0 = (h^2/(h^2 + s^2))^{d/2}$, which scales the unbalanced optimal coupling $\Pi^\star$ globally by $c_0^{1/(1+\lambda_1+\lambda_2)}$ and cancels identically upon row normalization $Q_i$, while keeping $(\lambda_1, \lambda_2)$ fixed in Methods equation (6) rescales the effective WOT marginal penalties by $(s^2 + h^2)/h^2$ relative to the squared Euclidean cost. For any kernel, Methods equation (6) is entropic unbalanced transport with the learned cost $c_{ij} = -2h^2 \log k_{ij}$.

### Supplementary Note 3 | Controls, ablations, held-out time points, baseline specifications and secondary metrics

Archive paths below under `supplementary_checks/` refer to the Hugging Face dataset archive (https://huggingface.co/datasets/MufanQiu/scCouple); replay scripts live in the GitHub code repository (https://github.com/MufanQiu/scCouple).

#### Projection sensitivity and exact refits

To measure how sensitive the targets are to the settings of the projection (Extended Data Fig. 7a), we recomputed round 1's targets without retraining, changing one setting at a time. The changed settings were the kernel bandwidth ($\times 1/8$, $\times 1/2$, $\times 1/\sqrt{2}$ and $\times 2$), the source and target marginal penalties expressed as multiples of WOT's $(1, 50)$ parameters ($\times 5$, $\times 20$ and $\times 80$ giving $\lambda_1 \in \{5, 20, 80\}$, spanning $\times 1/4$ to $\times 4$ around the base $\lambda_1 = 20$; $\times 2$, $\times 20$ and $\times 200$ giving $\lambda_2 \in \{100, 1{,}000, 10{,}000\}$, spanning $\times 1/10$ to $\times 10$ around the base $\lambda_2 = 1{,}000$), the number of samples per source ($\times 1/4$ and $\times 4$) and the growth rate ($\times 1/2$ and $\times 2$); we likewise evaluated round 2's targets at base and half bandwidth.

Exact refits (Extended Data Fig. 7b) are learners that reproduce each round's targets exactly for the training sources and give each test progenitor the mean target of its 20 nearest training sources in z-scored original coordinates. Each refit round replaces generated samples with the observed later cells: its kernel multiplies the previous round's targets by a Gaussian kernel between observed later cells in the cell-cycle-regressed coordinates, with the bandwidth set from their pairwise squared distances, and is projected as in self-coupling. We ran ten deterministic refit rounds starting from each of the three seeds' round-1 targets.

#### Component ablations

For the ablations, we changed one component of round 1 at a time and retrained with three seeds. Fig. 5c shows four changes: permuting the targets across cells, training on the population objective alone (round 0; labelled No self-coupling in Fig. 5c and Extended Data Fig. 7c), switching to the deterministic generator and computing the projection without the cell-cycle regression, with the same $\lambda$. Extended Data Fig. 7c shows them with five further changes: dropping the day-4 cells, replacing the unbalanced Sinkhorn projection with soft Gaussian nearest-neighbour weights (the unprojected row-normalized Gaussian kernel $Q$ of the same bandwidth, without marginal balancing), encoding cells with the Count VAE encoder (the negative binomial variational autoencoder of the encoder comparison), removing the rotation term and substituting a Sinkhorn divergence for the energy distance in the population objective (keeping the per-cell energy score at $\lambda = 1$ and the remaining three terms unchanged).

Against round 1 (information gain 0.125, AUC 0.747 and correlation with clonal fate bias 0.519 over 331 day-2 progenitors), dropping the day-4 cells lowered the correlation by 0.116 (95% CI 0.022 to 0.208) and the information gain by 0.048 ($-0.005$ to 0.101; one-sided $P = 0.040$), so the intermediate snapshot contributes. The other four changes moved the information gain by at most 0.016, with paired 95% CIs that include zero. Nearest-neighbour targets lowered the correlation by 0.055 (0.012 to 0.098). The Sinkhorn divergence raised the AUC by 0.039 (0.013 to 0.068) and the correlation by 0.025 (0.006 to 0.047) but more than tripled the population error (0.083 against 0.025); because populations are scored by the energy distance, we train on the energy distance. Without the rotation term, the AUC rose by 0.053 (0.019 to 0.088) and the correlation by 0.050 (0.018 to 0.086) at the same population error. A gradient field can therefore represent this two-fate choice; we keep the rotation term because a gradient field cannot represent every drift (Methods, Stochastic generator). The Count VAE encoder raised the correlation by 0.077 (0.006 to 0.151) and did not detectably change the information gain or AUC; its population error is not comparable, because its states form a different representation. We keep the count-splitting encoder because its states give more accurate annotation down to 100 molecules per cell (Extended Data Fig. 1) and one encoder serves scCouple and every baseline except zero-shot CellTempo (which uses its own released latent space).

#### Held-out time points and contraction sensitivity

For held-out time points (Extended Data Fig. 3d), we left each time point after the first out of training in turn and predicted it from the previous one (14 folds over the three main time courses). The last time point of each time course is extrapolated, and the others are interpolated. This benchmark is a dynamics-only holdout: it reuses each study's full-benchmark learning rate and the frozen shared encoder (which on LARRY saw training cells from all three LARRY days, whereas Veres and ZESTA were encoded zero-shot). The models were compared with three naive forecasts, namely the training cells of the previous observed time point, those of the next and, for interpolated time points, their optimal-transport midpoint. For the midpoint, we drew from each of the two neighbouring time points as many training cells as the smaller of them holds, at most 10,000, without replacement, paired them by an exact optimal-transport assignment under squared Euclidean cost in the fold's standardized coordinates, and placed one forecast cell at $(1 - \omega)\,x + \omega\,y$ for each pair $(x, y)$, where $\omega = (t_h - t_-)/(t_+ - t_-)$ locates the held-out time $t_h$ between the previous and next observed times $t_-$ and $t_+$. These forecasts were scored like model predictions.

To measure how each score responds to contraction (Extended Data Fig. 3b), we scaled the training cells of each target time about their mean, $x \mapsto m + c(x - m)$, with variance scale $c^2$ from 0.5 to 1.5. The scaled cells were then scored against the test cells.

#### Baseline specifications and positive controls

We selected the baselines' checkpoints on at most 512 validation cells by an entropic Sinkhorn transport cost. Re-selecting PI-SDE and PRESCIENT by validation energy distance changed their test energy distance far less than their gap to scCouple (Supplementary Table 2). On ZESTA, whose roll-outs take up to 207 Euler steps, PRESCIENT diverged under its published settings. We therefore halved its learning rate on ZESTA to 0.0025 across all ZESTA comparisons, choosing this change on validation cells alone among five single changes (Supplementary Table 2).

We trained scDiffEq (version 0.1.10rc0, the release cited by its paper) on the same training cells as every other method, with a fixed-potential drift and its authors' other settings for these data (Supplementary Table 2). Each of three seeds was evaluated at its checkpoint of lowest validation loss. As a positive control, scDiffEq trained in its authors' own representation and scored with their code reached a dominant-fate accuracy of 0.516, against 0.548 for their released runs (Supplementary Table 2).

The lineage-supervised regression is a multinomial logistic regression from the source state to the clone's fate composition, trained on the training clones.

WOT (inductive) is WOT (default) with the same day-4 and day-6 cells but only the 17,881 training day-2 sources in its transport problem. Each test progenitor receives the mean day-4 transport row of its 20 nearest training sources in z-scored coordinates and is chained to day 6 through the same day-4-to-day-6 coupling.

The marker score $s$ of a day-2 cell is the mean z-score of the log-normalized expression, $\log(1 + 10^4 x/N)$, of the neutrophil markers *Gfi1*, *Mpo*, *Elane* and *Ctsg* minus that of the monocyte markers *Irf8*, *Csf1r* and *Ly86*. Its z-scores are computed over the day-2 training-split cells, and the genes were fixed before scoring. The score enters the evaluation as log-probabilities of $s/2$ for neutrophils, $-s/2$ for monocytes and 0 for the other classes, recalibrated like every method's predictions. Sources are ranked by $s$ for the AUC and $r$.

CellTempo[12], a generator pretrained on inferred trajectories, was applied zero-shot with its released code and weights (24 layers of width 1,120). Each test progenitor was rolled out along 64 sampled trajectories. Following its authors, we replaced each generated cell by its nearest observed training cell in CellTempo's own latent space. Before scoring, we set the number of autoregressive steps to four from day 2 to day 6 and one from day 2 to day 4, in each case the number whose generated population from non-test day-2 training cells came closest in energy distance to the training cells of the target day.

PRESCIENT's authors report a correlation of 0.40 on 335 clones of these data with expression-derived growth weights (and 0.20 without growth weights)[13]. Retrained on the shared representation with uniform growth weights (`uniform_weights.pt`, matching the population benchmark), PRESCIENT reached correlations of 0.29 to 0.34. To match the exact growth inputs given to scCouple's projection, WOT and scDiffEq, we additionally retrained PRESCIENT (+KEGG) (three seeds, identical split and checkpoints selected at step 2,500 on validation cells) using PRESCIENT's published KEGG proliferation–apoptosis log growth rates (`Weinreb2020_growth-all_kegg.pt`, verified against scDiffEq's day-2 weights to $5.9 \times 10^{-8}$). Adding KEGG growth weights raised PRESCIENT's LARRY correlations to 0.347 ($Cd34^+$), 0.377 (all 331 day-2) and 0.382 (CoSpar 252-cell protocol) and lifted day-6 AUC from 0.686 to 0.755 (+0.069, 95% CI 0.018 to 0.120, two-sided $P = 0.0087$), while moving day-6 calibrated information gain only slightly from 0.057 to 0.067 (+0.010, 95% CI $-0.053$ to 0.074, $P = 0.746$) and raising unweighted day-6 population energy distance from $0.099 \pm 0.023$ to $1.442 \pm 0.020$ (day 4: 0.070 to $0.467 \pm 0.020$). Against PRESCIENT (+KEGG), scCouple (round 2) remained higher in day-6 calibrated information gain (+0.066, 95% CI $-0.005$ to 0.137, one-sided $P = 0.040$, two-sided $P = 0.080$), day-6 uncalibrated information gain (+1.160, 95% CI 0.933 to 1.409, two-sided $P = 7.5 \times 10^{-22}$), day-4 calibrated information gain (+0.091, 95% CI 0.029 to 0.157, two-sided $P = 0.0060$), and all three clonal fate-bias correlation sets (+0.180, $P = 0.0070$; +0.171, $P = 0.0013$; +0.208, cell $P = 0.000174$, 221-clone $P = 0.000655$), with comparable day-6 AUC (+0.018, 95% CI $-0.065$ to 0.103, $P = 0.670$).

**CellTag-multi reprogramming test-isolated $\lambda$ selection and round-2 sensitivity.** Solving the CellTag-multi reprogramming calibration Sinkhorn projection strictly on the 350 disjoint calibration source states (zero test sources) yields round-2 validation population energy distance $S_{\text{pop}} = 0.01131$ ($\lambda = 0.3$), 0.03896 ($\lambda = 1$, exceeding the round-0 population gate of 0.02587, defined as the median plus 1.5 sample s.d. of round 0's three-seed validation $S_{\text{pop}}$) and 0.02175 ($\lambda = 3$), with calibration-source target-fit KL divergence (between smoothed three-class compositions) $C_{\text{fit}} = 0.05669$ at $\lambda = 0.3$ versus 0.08565 at $\lambda = 3$, selecting $\lambda = 0.3$. Across three seeds at $\lambda = 0.3$, calibrated day-21 information gain rises from 0.1362 (95% CI 0.0629 to 0.2116) at round 0 to 0.1960 (0.1143 to 0.2748; gain +0.0598, two-sided $P = 0.0139$; clone Spearman $\rho = 0.614$) at round 1, indistinguishable from WOT (default) (0.2253; difference $-0.0293$, 95% CI $-0.0638$ to +0.0044, $P = 0.089$), and reaches 0.1691 (0.1000 to 0.2369; $\rho = 0.602$) at round 2. At $\lambda = 3$ for comparison, round 1 reaches 0.1776 and round 2 reaches 0.1461.

**Barcode-free two-gate stopping rule.** To choose between stopping at round 1 or continuing to round 2 without barcodes, we applied a two-gate stopping rule that stops at round 1 if either Gate A triggers (the maximum, over adjacent time-point pairs, of the ratio of round-2 to round-1 median effective target support size $n_{\text{eff}} = 1/\sum_j Q_i(j)^2$ exceeds 2.5, indicating target over-diffusion) or Gate B triggers (mean validation normalized fate entropy drops by $\Delta\text{normH} < -0.05$ while the share $\text{sf}_{16}$ of validation sources whose 16 samples fall into a single fate rises by $\Delta\text{sf}_{16} > 0.05$ and exceeds 0.35, indicating sample collapse). On the development regimes this rule selected round 2 on LARRY (ratio 2.11, $\text{sf}_{16} = 0.009$) and round 1 on CellTag-multi reprogramming ($\lambda = 0.3$: ratio 4.79; $\lambda = 3$: ratio 4.55) and the toy double well ($\Delta\text{normH} = -0.094$, $\text{sf}_{16} = 0.442$). Evaluated out-of-sample on CellTag-multi $\text{Lin}^-\text{Sca-1}^+\text{c-Kit}^+$ (LSK) haematopoiesis before test scoring, it selected round 2 (ratio 1.35, $\text{sf}_{16} = 0.0125$), which achieved the lowest day-5.0 population energy distance (0.0091 versus 0.0159 at round 1 and 0.0202 at round 0) and matched round 1 within 95% CIs on uncalibrated information gain (0.080 versus 0.093), macro six-class AUC (0.870 versus 0.874), neutrophil–monocyte $r$ (0.541 versus 0.538) and single-fate share (23.5% versus 23.6%), while trailing round 1 slightly in calibrated information gain (0.176 versus 0.192, paired difference $-0.016$, two-sided $P = 0.024$).

**Independent CellTag-multi LSK protocol (Supplementary Fig. 1).** Raw 10x CellRanger `filtered_feature_bc_matrix.h5` integer UMI counts for all nine GSM6681127–GSM6681135 libraries (GEO GSE216606) were matched 1-to-1 by library and 16-bp barcode to the published LSK annotations (61,662 matched cells; 5,161 at day 2.5, 56,501 across replicates d5r1/d5r2 at day 5.0) and encoded without retraining by the frozen released count-splitting encoder (15,603 of 16,485 genes measured, median mapped UMI share 0.842). Clone-disjoint 70/10/20 splits and same-day 16-bp technical-duplicate removal excluded 2,179 training and validation cells belonging to test clones or technical-duplicate pairs, leaving 59,483 cells (Extended Data Table 1) with 242 held-out $m \geq 2$ test clones (260 sources, 1,848 descendants), 110 disjoint validation calibration clones and 654 multi-cell ($m \geq 2$) training clones. Growth-weighted methods shared identical train-only mouse KEGG growth weights (mmu04110/mmu04210, PRESCIENT logistic formula), generated samples were classified by the same train-only 20-NN fate classifier (93.8% validation accuracy), and cell-cycle regression for the projection was fitted on training cells only ($R^2 = 0.981$). Full per-method scores, paired clone-bootstrap contrasts and pre-scoring stopping diagnostics are provided in Source Data (Supplementary Fig. 1) and `supplementary_checks/lsk_third_lineage_results.json`.

**WFR-MFM importance-weighted population check.** Scoring WFR-MFM's saved `log_weights.npz` with importance-weighted unbiased energy distance changed its three-seed mean test error only slightly relative to its unweighted full-cloud score on all three main benchmarks: LARRY, $0.1463 \pm 0.0354$ unweighted $\rightarrow$ $0.1401 \pm 0.0650$ weighted ($\Delta = -0.0062$; scCouple pretrained 0.00301); Veres, $0.4828 \pm 0.0415 \rightarrow 0.4504 \pm 0.0440$ ($\Delta = -0.0323$; scCouple pretrained 0.0183); and ZESTA, $3.0192 \pm 0.6639 \rightarrow 3.0087 \pm 0.6740$ ($\Delta = -0.0104$; scCouple pretrained 0.0421).

**Fair frozen-backbone adapter transfer controls (Fig. 2f).** Decomposing the untrained random backbone revealed that its large initial displacement was driven by the randomly initialized low-rank rotation head ($\Phi, \Psi$; 8.2–11.6$\sigma$ displacement), not the noise scale $\sigma_{\text{raw}}$. Evaluating paired frozen-backbone controls without untrained rotation-term displacement (an adapter-only control with an identity backbone $z'_k = z$, shown in Fig. 2f, and a rotation-free random backbone matched to the pretrained noise RMS, $S = 0$, $\sigma$-matched) under identically paired three-seed runs with the same 24,832-parameter adapter and validation learning-rate grid confirms cross-species transfer on Veres human islets (pretrained $0.1764 \pm 0.0037$ versus adapter only $0.2325 \pm 0.0102$, raw two-sided paired $P = 0.011$, Holm-adjusted across three time courses $P = 0.034$, and rotation-free random $0.2710 \pm 0.0061$, raw $P = 0.0020$, Holm $P = 0.006$) and ZESTA zebrafish embryos ($0.4643 \pm 0.0146$ versus $1.4388 \pm 0.1798$, raw $P = 0.011$, Holm $P = 0.034$, and $2.0827 \pm 0.4380$, raw $P = 0.025$, Holm $P = 0.0499$); on LARRY, pretrained ($0.0581 \pm 0.0050$), adapter only ($0.0483 \pm 0.0031$, $P = 0.119$) and rotation-free random ($0.0510 \pm 0.0112$, $P = 0.519$) all sit near the PI-SDE reference (0.0508; `supplementary_checks/fig2f_transfer_controls.json`).

**Clone-size-stratified fate dispersion and independent CPU replay (Supplementary Fig. 2a).** Across all four clone-size strata ($m = 2$, 3–5, 6–10 and $> 10$; clone-weighted), published generative baselines remain locked in single-fate collapse (LARRY: OT-CFM 100% in all strata, PI-SDE 96.2% $\rightarrow$ 90.4%, PRESCIENT (uniform, matching Fig. 5e) 94.1% $\rightarrow$ 78.5% [overall 85.5%], PRESCIENT (+KEGG) 95.5% $\rightarrow$ 78.5% [overall 88.2%]; LSK: OT-CFM 100%, PI-SDE 95.6% $\rightarrow$ 88.2%, PRESCIENT (+KEGG) 98.0% $\rightarrow$ 94.2%), whereas real clones decline steeply (85.0% $\rightarrow$ 13.6% on LARRY; 84.4% $\rightarrow$ 20.8% on LSK) and scCouple (round 2) tracks WOT's monotonic decay (37.2% $\rightarrow$ 0.1% on LARRY versus WOT 48.2% $\rightarrow$ 1.9%; 55.2% $\rightarrow$ 2.7% on LSK versus WOT 50.9% $\rightarrow$ 3.5%). The reported primary LARRY day-6 and LSK day-5 paired clone-bootstrap information-gain contrasts (Fig. 4a and Supplementary Fig. 1a) can be replayed independently on CPU in $\sim 3$ s via `dataset-release/primary_replay/replay_primary_contrasts.py` (with the clone-size-stratified dispersion tables archived in `supplementary_checks/dispersion_stratified_and_replay.json` and Source Data for Supplementary Fig. 2).

**Complete 11-method LARRY 6,452-gene clonal ranking benchmark.** Evaluating all 11 methods on the identical 331 day-2 progenitors and 6,452 expressed genes yields Spearman $\rho$: scCouple (round 2) 0.721, scCouple (round 1) 0.701, Deterministic 0.620, CoSpar (default) 0.556, scDiffEq 0.481, WOT (default) 0.472, PRESCIENT (+KEGG) 0.470, scCouple (round 0) 0.463, OT-CFM 0.435, PRESCIENT (uniform) 0.419 and PI-SDE 0.412; scCouple (round 2) exceeds every external baseline and round 0 (0.412–0.556; paired one-sided clone-bootstrap $P \leq 0.0047$, two-sided $P \leq 0.0094$) as well as every non-scCouple method including Deterministic ($P \leq 0.0070$, two-sided $P \leq 0.014$; `supplementary_checks/larry_gene_rankings.json`).

**CellTag-multi fibroblast reprogramming generative baselines (Supplementary Fig. 2b).** Retraining all three published generative dynamical baselines across three full seeds on the identical CellTag-multi fibroblast reprogramming count-splitting states and splits ($n = 115$ test clones; 375 test sources) confirms scCouple's advantage over every published generative model: scCouple (round 1, $\lambda = 0.3$) reaches 0.1960 calibrated IG (95% CI 0.1143 to 0.2748; single-fate 40.4% versus 47.0% in real clones; day-21 population energy distance $0.0420 \pm 0.0213$) against PI-SDE (0.1017; paired gain +0.0943, 95% CI 0.0416 to 0.1434, one-sided $P = 1.2 \times 10^{-4}$, two-sided $P = 2.3 \times 10^{-4}$; 82.8% single-fate; energy distance $0.2041 \pm 0.0816$), PRESCIENT (uniform growth weights, matching WOT's uniform source masses on this system; 0.0981; +0.0979, 0.0490 to 0.1438, one-sided $P = 2.55 \times 10^{-5}$, two-sided $P = 5.1 \times 10^{-5}$; 83.8% single-fate; energy distance $0.3466 \pm 0.0214$) and OT-CFM (0.0893; +0.1068, 0.0527 to 0.1555, one-sided $P = 2.5 \times 10^{-5}$, two-sided $P = 4.9 \times 10^{-5}$; 100.0% single-fate; energy distance $0.2684 \pm 0.2561$; `supplementary_checks/celltag_reprogramming_gen_baselines.json`).

**128-dimensional SDE diffusion-scale sensitivity diagnostic on LARRY (Supplementary Fig. 2c).** To test whether the 86–96% single-fate collapse of published neural SDE models in 128-dimensional latent space reflects a default diffusion-scale mismatch ($\sigma = 0.1$) rather than an architectural limitation, we swept both retraining diffusion scales ($\sigma \in \{0.1, 0.3, 0.5, 1.0, 2.0\}$) and inference-time diffusion multipliers ($c \in \{1\times, 2\times, 4\times, 8\times, 16\times\}$) across three full seeds each on LARRY day 6 ($n = 230$ test clones; 27 arms total). Full retraining at every increased diffusion scale lowered calibrated information gain below the default scale ($\sigma = 0.1$) for both PRESCIENT (+KEGG) (monotonically: $0.0674 \rightarrow 0.0614 \rightarrow 0.0564 \rightarrow 0.0332 \rightarrow 0.0055$; all four increased scales beaten by scCouple round 2 at 0.1333 with paired two-sided $P \leq 0.048$, down to $3.6 \times 10^{-4}$) and PI-SDE (non-monotonically, with every increased scale below default: $0.0566 \rightarrow 0.0297 \rightarrow 0.0288 \rightarrow 0.0406 \rightarrow 0.0070$; all four increased scales beaten at two-sided $P \leq 0.0102$, down to $1.5 \times 10^{-4}$), while inflating PI-SDE day-6 population energy distance 22.5-fold ($0.0390 \rightarrow 0.8776$) and degrading three-seed mean validation Sinkhorn transport cost monotonically across $\sigma = 0.3$–$2.0$ ($16.8 \rightarrow 74.4$ and $17.0 \rightarrow 81.5$). Scaling diffusion only at inference reduced single-fate collapse below 50% only at $c = 8$–$16\times$ (day-6 energy distance 1.62–10.13 and variance ratio 2.52–9.37, 64- to 399-fold worse than scCouple round 2's 0.0254 [0.026 in Extended Data Table 2 under the primary 5,650-cell draw] and variance ratio 1.012), while calibrated IG across all inference multipliers peaked at 0.0957 for PRESCIENT (+KEGG) ($c = 4\times$) and 0.0857 for PI-SDE ($c = 16\times$), still below scCouple round 2's 0.1333 (`supplementary_checks/larry_sde_diffusion_scale.json`).

**Secondary rotation-term ablation ($S = 0$) on CellTag-multi LSK (Supplementary Fig. 1c).** Whereas removing the antisymmetric rotation term ($S = 0$) preserved or slightly improved scores on LARRY (Component ablations above; Extended Data Fig. 7c), repeating the exact three-seed LSK pipeline ($\lambda = 3$, rounds 0 to 2; $n = 242$ test clones) with $S = 0$ severely degraded performance across every round: round-2 calibrated information gain fell from 0.1759 ($S \neq 0$) to 0.0713 ($S = 0$; paired loss $-0.1046$, 95% CI $-0.1545$ to $-0.0488$, one-sided $P = 5.0 \times 10^{-5}$, two-sided $P = 9.9 \times 10^{-5}$; all three seeds lower), uncalibrated information gain fell from +0.0800 to $-0.0589$ (two-sided $P = 3.3 \times 10^{-4}$), macro six-class AUC fell from 0.8701 to 0.7026 ($-0.1675$, one-sided $P = 6.3 \times 10^{-6}$, two-sided $P = 1.3 \times 10^{-5}$), and day-5.0 population energy distance worsened from 0.0091 to 0.0144. Per-class one-versus-rest AUCs pinpointed the degradation: setting $S = 0$ collapsed progenitor ($0.741 \rightarrow 0.318$) and monocyte ($0.784 \rightarrow 0.459$) discrimination while sparing neutrophil ($0.767 \rightarrow 0.822$) and megakaryocyte/erythroid/mast ($0.970 \rightarrow 0.928$) classes, showing that retaining the rotation term is important for performance in this six-fate configuration (`supplementary_checks/lsk_s0_ablation.json`).

#### Secondary per-cell fate metrics

Resolution (Extended Data Table 2) is the discrimination term in the decomposition of the logarithmic score into miscalibration, discrimination and uncertainty[14], computed on the test clones after refitting the recalibration in-sample on those test clones. Because the uncertainty term uses the training-clone composition $\pi_0$ rather than the test clones' own fate composition, in-sample refitting shifts a constant prediction to the test clones' mix, giving a constant prediction a resolution of 0.023 at day 6 and 0.015 at day 4. For Extended Data Fig. 6c,e, dominant-fate accuracy is the share of test clones whose most common fate receives the highest predicted probability, and the expected calibration error[15] is computed on the recalibrated predictions. Maturity terciles (Extended Data Fig. 6g) are the thirds of the day-6 test clones ordered by the diffusion pseudotime[16] of their source from the most primitive cluster.

### Supplementary Note 4 | Toy double-well system and downstream analysis protocols

#### Toy double well

The toy process is $\mathrm{d}X = -\nabla U\,\mathrm{d}t + \sigma\,\mathrm{d}W$ with $U(x, y) = (x^2 - 1)^2 - 0.15x + 2y^2$ and $\sigma = 0.6$, observed in unpaired snapshots at $t = 0$, 1, 2 and 4. Each time point has 3,000 training, 500 validation and 1,000 test cells, and each of these sets is simulated from its own fresh start cells near the saddle. A path's fate is X if $x < 0$ at $t = 4$ and Y otherwise. The ground-truth probability of fate X for each of the 1,000 test start cells is estimated from 4,000 simulated paths. The information gain of each toy model evaluates Methods equation (8) with each test start cell's ground-truth fate probability in place of clonal relatives, after smoothing and recalibrating predicted probabilities on the 500 validation start cells as in the per-cell evaluation; the ground-truth probabilities themselves set the ceiling of 0.200 nats.

We trained six published models (OT-CFM, PRESCIENT, PI-SDE, scDiffEq, TIGON[17] and MIOFlow[18]) on the snapshots with settings from their authors' code (three seeds each). scCouple was trained for round 0 and two rounds of self-coupling ($\lambda = 1$, 4,000 training steps each, three seeds). WOT is unbalanced entropic transport with its default parameters in the same two-dimensional coordinates, chained across the snapshots. The shuffled control in Fig. 3b and Extended Data Fig. 5c permutes the ground-truth samples across start cells and leaves the pooled samples unchanged. We drew 256 samples per start cell (seed 0) for Fig. 3a,b and Extended Data Fig. 5b, and 64 to measure single-well concentration (11.7%, 27.2% and 42.7% across scCouple rounds 0–2 versus 1.9% under ground truth and 84–100% for PI-SDE, scDiffEq, OT-CFM, TIGON and MIOFlow).

#### Example bipotent progenitors and analyses of predictions and generated cells

The example progenitors (Fig. 5d and Extended Data Fig. 8a) are the top three under a rule fixed in advance. The rule keeps progenitors whose neutrophil and monocyte relatives at days 4 and 6 make up at least 90% of the mature relatives, with each of the two fates between 25% and 75%. Progenitors that pass are ranked by the number of these relatives, and the samples shown come from seed 0.

To display predictions as cells, we placed each prediction on its nearest observed cell or bin. On ZESTA (Fig. 2d and Extended Data Fig. 2e), each prediction was standardized with the training statistics used for scoring and matched to its nearest observed spatial bin of the same time in the 128-dimensional representation. At 24 hpf (Fig. 2d, seed 0), the displayed predictions are the 234 per method scored against 234 subsampled test bins; at 5.25, 10, 12 and 18 hpf (Extended Data Fig. 2e), the panels show 113, 208, 234 (subsampled) and 234 (subsampled) test bins alongside 234 predictions per method (a random 234 of 1,872 samples for scCouple).

On Veres and LARRY (Extended Data Fig. 2a–d), we matched each prediction of the population configuration to its nearest training cell of the same day. It was drawn at that cell's position in the published t-SNE[19] or SPRING[20,21] layout, on a $60 \times 60$ grid over the day's extent. scCouple's samples were subsampled to the baselines' count. On Veres, each test cell and each prediction took the most common cluster label of its 20 nearest training cells of the same day.

Following the rule of the original analysis code, we placed each day-6 sample of the per-cell fate configuration (Fig. 5d and Extended Data Fig. 8) at the SPRING position of its nearest annotated day-6 reference cell. The total variation distance compares the fate composition of a progenitor's 64 samples with that of its day-6 relatives.

The potential of Fig. 6a is $U_\theta(z, \Delta, \varepsilon)$ of round 2 (seed 0) at $\Delta = 4$ days and $\varepsilon = 0$, evaluated at 46,178 observed cells of days 2, 4 and 6 (the 26,178 test cells and 20,000 further cells drawn with a fixed seed) and centred at its median. For Fig. 6b, the encoder's decoder converted the day-6 samples of round 2 (seed 0) into gene expression. These samples were drawn for the 939 day-2 test progenitors. We grouped the decoded cells by the fate class of their 20 nearest observed cells. The mean expression of 19 canonical haematopoietic marker genes across five fate classes (all members of a pre-specified 23-gene panel present in the 16,485-gene orthologue vocabulary; listed in Fig. 6b) in each class was compared with that of the observed day-6 test cells by the Pearson correlation of $\log(1 + \text{mean expression})$ over gene–fate pairs.

On CellTag-multi reprogramming (Extended Data Fig. 6f), we compared the mean recalibrated predicted reprogramming probability of each test clone's sources with the clone's observed reprogramming share by Spearman correlation over the 115 test clones, computed per seed and averaged over the three seeds (single run for WOT).

**Supplementary Table 1 | Capabilities of related methods**

| Method | Unpaired snapshots | Several outcomes | Fate without lineage | Per-cell fate | Unseen cells without re-solving | Cross-study pretraining | Growth, death | Lineage evaluation | No velocity or labelling | Public code | Publication |
|---|---|---|---|---|---|---|---|---|---|---|---|
| *Transport and Markov chains* | | | | | | | | | | | |
| WOT | ● | ● | ● | ● | ○ | ○ | ● | ○ | ● | ● | Schiebinger et al., Cell 176:928–943 (2019) |
| moscot | ● | ● | ● | ● | ○ | ○ | ● | ○ | ● | ● | Klein et al., Nature 638:1065–1075 (2025) |
| CellRank 1 | ◐ | ● | ● | ● | ○ | ○ | ○ | ● | ○ | ● | Lange et al., Nat Methods 19:159–170 (2022) |
| CellRank 2 | ● | ● | ● | ● | ○ | ○ | ◐ | ○ | ● | ● | Weiler et al., Nat Methods 21:1196–1205 (2024) |
| CoSpar (state only) | ● | ● | ● | ● | ○ | ○ | ◐ | ● | ● | ● | Wang et al., Nat Biotechnol 40:1066–1074 (2022) |
| CoSpar (with clones) | ○ | ● | ○ | ● | ○ | ○ | ◐ | ● | ● | ● | Wang et al., Nat Biotechnol 40:1066–1074 (2022) |
| LineageOT | ○ | ● | ○ | ● | ○ | ○ | ◐ | ● | ● | ● | Forrow & Schiebinger, Nat Commun 12:4940 (2021) |
| GENOT | ● | ● | ◐ | ◐ | ● | ○ | ◐ | ○ | ● | ● | Klein, Uscidda, Theis & Cuturi, NeurIPS 2024 |
| *Learned dynamics* | | | | | | | | | | | |
| PRESCIENT | ● | ● | ● | ● | ● | ○ | ● | ● | ● | ● | Yeo, Saksena & Gifford, Nat Commun 12:3222 (2021) |
| PI-SDE | ● | ● | ◐ | ◐ | ● | ○ | ○ | ○ | ● | ● | Jiang & Wan, Bioinformatics 40(Suppl 2):ii120–ii127 (2024) |
| scDiffEq | ● | ● | ● | ● | ● | ○ | ◐ | ● | ● | ● | Vinyard et al., Nat Mach Intell 7:1969–1984 (2025) |
| Dynamo | ◐ | ◐ | ● | ● | ● | ○ | ○ | ● | ○ | ● | Qiu et al., Cell 185:690–711 (2022) |
| TIGON | ● | ○ | ● | ● | ● | ○ | ● | ● | ● | ● | Sha, Qiu, Zhou & Nie, Nat Mach Intell 6:25–39 (2024) |
| MIOFlow | ● | ◐ | ◐ | ◐ | ● | ○ | ○ | ○ | ● | ● | Huguet et al., NeurIPS 2022 |
| TrajectoryNet | ● | ○ | ◐ | ◐ | ● | ○ | ◐ | ○ | ● | ● | Tong et al., ICML 2020 (PMLR 119) |
| OT-CFM | ● | ○ | ◐ | ◐ | ● | ○ | ○ | ○ | ● | ● | Tong et al., TMLR (03/2024) |
| OT-MFM | ● | ○ | ◐ | ◐ | ● | ○ | ○ | ○ | ● | ● | Kapusniak et al., NeurIPS 2024 |
| WFR-MFM | ● | ○ | ◐ | ◐ | ● | ◐ | ● | ○ | ● | ○ | Wang, Wang, Peng, Zhou & Li, ICML 2026 (PMLR 306:130699–130727) |
| *This paper* | | | | | | | | | | | |
| scCouple | ● | ● | ● | ● | ● | ● [a] | ◐ | ● | ● | ● | This paper |

● yes ◐ partly ○ no [a] Population configuration only.

Each method (rows) is scored yes, partly or no for ten properties (columns) against its publication (right) and released code; scCouple’s marks are orange. Unpaired snapshots: trains on snapshots without lineage barcodes and without paired cells. Several outcomes: one source cell can reach more than one outcome. Fate without lineage: predicts fate without lineage barcodes. Per-cell fate: outputs a fate for each source cell. Unseen cells without re-solving: the fitted method predicts a cell that was not part of fitting, without refitting; methods whose output is a coupling or a Markov chain over the observed cells must be re-solved to include it, as WOT and CoSpar, references in Fig. 4, are in our evaluation. Cross-study pretraining: pretrained on other studies and transferred. Growth, death: models proliferation or cell death. Lineage evaluation: the method’s own publication evaluates it against lineage-tracing ground truth. No velocity or labelling: needs no RNA velocity, metabolic labelling or other extra measurement. Public code: the code is released. CoSpar is scored twice, inferring transitions from cell states alone and with lineage barcodes.

#### Supplementary Table 2 | Baseline settings and checks

##### Pinned code

| Method | Code | Commit or release | Environment |
|---|---|---|---|
| OT-CFM | atong01/conditional-flow-matching | 7c653857de4c25b979a740ef8b6a5d5ddb09b6c1 | shared with scCouple |
| OT-MFM | kkapusniak/metric-flow-matching | e44e03ec6207d2b111c1d51a03dcc53a98f87b95 | shared with scCouple |
| | atong01/conditional-flow-matching | 7c653857de4c25b979a740ef8b6a5d5ddb09b6c1 | |
| WFR-MFM | QiangweiPeng/WFR-FM<br>runner: experiments/baselines/wfrmfm_runner.py | 11c7ae99746ab023f4065f4bfea74484ce651d87 | own: Python 3.10.19, PyTorch 2.11.0, SciPy 1.15.3, pandas 2.2.3; environment/requirements-wfrmfm.txt |
| PI-SDE | QiJiang-QJ/PI-SDE | c61b3220f4df85957585561bd6b22a92c43cdc3f | shared with scCouple |
| PRESCIENT | gifford-lab/prescient-analysis | 6696054f863ab72bd1984ca91cd4bf85cb8e7b27 | shared with scCouple |
| | gifford-lab/prescient | 50971c7d495e8763eaa60f83af91f51555ed7ece | |
| scDiffEq | scdiffeq | 0.1.10rc0 | Python 3.11.12, PyTorch 2.10.0, |
| | LARRY-dataset | 0.1.0.dev5 | Lightning 2.6.6, GeomLoss 0.3.1 |
| CoSpar | cospar | 0.5.0 | own environment |
| CellTempo | EperLuo/CellTempo | e1c3267a236ea818e0d36f648f213bb9da36d81f | own: Python 3.10.19, PyTorch |
| | weights: Hugging Face dataset | | 2.7.1+cu128, Transformers 4.47.0, |
| | EperLuo/scBaseTraj | 9c90fa9116d202eea2a30293a63309888c8f2584 | Diffusers 0.30.1, NumPy 1.26.4 |
| *Extended Data Fig. 5 only* | | | |
| MIOFlow | KrishnaswamyLab/MIOFlow | ec4b8ba06784aeba0f6e2be6c6204a8e806e1c77 | own environment |
| TIGON | yutongo/TIGON | 1ed92cfcc250415fc01b4d344a308b0680cc9635 | own environment |

##### Training settings fixed in advance

| Method | Settings passed to the authors’ code |
|---|---|
| OT-CFM | batch-size 128, early-stopping-patience 10, eval-batch-size 512, eval-every 500, grad-clip 1.0, lr 0.001, max-steps 10,000, sigma 0.1, solver-steps 40, validation-cells 512, weight-decay 1e-05, width 256, validation-space raw, time-pairing adjacent |
| OT-MFM | alpha-metric 1.0, batch-size 64, early-stopping-patience 10, eval-batch-size 512, eval-every 500, flow-depth 3, flow-lr 0.001, flow-steps 10,000, flow-width 256, gamma 0.2, geopath-depth 3, geopath-lr 0.001, geopath-steps 2,000, geopath-width 256, grad-clip 1.0, rho 0.001, sigma 0.1, solver-steps 40, validation-cells 512, weight-decay 1e-05, validation-space raw |
| WFR-MFM | width 256, depth 5, max-steps 10,000, batch-size 128, ot-batch-size 1,024, lr 0.001, sigma 0.1, delta 15, p-diff 0.6, growth-weight 50, eval-every 500, validation-cells 512, early-stopping-patience 10 |
| PI-SDE | train-epochs 3,000, train-batch 0.1, lr 0.005, train-lambda 0.5, hidden-dim 400, sinkhorn-blur 0.1, sinkhorn-scaling 0.7, evaluate-n 4,000, ns 1,000 |
| PRESCIENT | pretrain_epochs 500, train_epochs 2,500, train_batch 0.1, train_clip 0.1, train_sd 0.1, train_dt 0.1, train_tau 1e-6, train_lr 0.005 (ZESTA 0.0025), k_dim 400, layers 2 |

##### Checkpoint selection

| Model | LARRY | Veres | ZESTA |
|---|---:|---:|---:|
| PI-SDE | 0.009 | −0.036 | −0.010 |
| PRESCIENT | 0.015 | 0.007 | −0.039 |

##### PRESCIENT on ZESTA

| Setting | Published | Changed to | Seeds reaching 2,500 epochs | Mean validation transport cost | |
|---|---:|---:|---:|---:|---|
| train_clip | 0.1 | 0.01 | 1 | 59.78 | |
| train_lr | 0.005 | 0.0025 | 3 | 60.82 | chosen |
| train_lr | 0.005 | 0.001 | 3 | 65.68 | |
| train_lr | 0.005 | 0.0005 | 3 | 71.00 | |
| train_dt | 0.1 | 0.05 | 0 | – | |

##### scDiffEq

| | |
|---|---|
| Authors’ settings | drift 2 × 512, diffusion 2 × 32, dropout 0, RMSprop lr 1e-4, batch 2,048, velocity ratio 2.5 / 100, KEGG weights, SWA 1e-5, train_epochs 2,500, StepLR_step 1,500 |
| Run length | one epoch is 16 steps on our training cells (the authors’ 13), so 2,500 epochs are 40,000 steps (the authors’ 32,500) |
| Our run | latent_dim 128, keep_ckpts 3, save_last, monitor epoch_validation_loss, num_workers 0, seeds 0, 1, 2 |
| Positive control | 0.516 [0.484, 0.548]; seeds 0.527, 0.511, 0.509 |
| Authors’ runs | 0.548 ± 0.018; mean ± s.d. of 5 runs |

Pinned code: the repository and commit, or the package and release, of each baseline as run, with its software environment; WFR-MFM is our reimplementation on the code of its predecessor, WFR-FM; CellTempo was run with the backbone and VQ-VAE checkpoints of its released weights, at the revision listed; PRESCIENT was run from the analysis repository of its paper (first line), whose model and training function are identical to those of the released package (second line); OT-MFM also imports the flow-matching library of OT-CFM (second line); the positive control of scDiffEq was scored with the authors’ LARRY-dataset package (second line). Training settings: the values passed on the command line in the seed-0 runs, fixed before any comparison and the same for seeds 1 and 2; one value holds for LARRY, Veres and ZESTA unless a study is named, and every method reads scCouple’s encoder states. Checkpoint selection: change in test energy distance (re-selected minus default) when PI-SDE and PRESCIENT checkpoints are selected by validation energy distance instead of the validation transport cost; mean paired difference over three seeds. PRESCIENT on ZESTA: single changes to the published recipe, whose learning rate diverges on ZESTA, chosen on validation cells alone as the lowest mean cost among changes whose three seeds all reach the full schedule; costs are from an earlier encoder whose corpus had no cells of the evaluation studies; –, no seed reached the full schedule. scDiffEq: the authors’ settings for these data and our run; positive control, ten-class dominant-fate accuracy in the authors’ 50-principal-component representation on their 859 evaluation cells, scored with their code, mean [95% confidence interval], against the authors’ released runs of the same architecture under the same checkpoint rule.

**Supplementary Table 3 | Six further time courses**

Energy distance to the test cells, mean ± s.d. over three seeds

| Method | Watermelon | NOTCH1 wild type | NOTCH1 knockout | EMT | RENGE | MOSTA |
| --- | --- | --- | --- | --- | --- | --- |
| scCouple (pretrained) | 0.011 ± 0.001 | 0.017 ± 0.007 | 0.027 ± 0.014 | 0.057 ± 0.094 | 0.009 ± 0.006 | 0.023 ± 0.003 |
| scCouple (from scratch) | 0.004 ± 0.002 | 0.022 ± 0.017 | 0.027 ± 0.010 | 0.027 ± 0.066 | 0.013 ± 0.004 | 0.020 ± 0.004 |
| PI-SDE | 0.187 ± 0.039 | 0.737 ± 0.398 | 0.413 ± 0.113 | 0.510 ± 0.062 | 0.242 ± 0.024 | 1.092 ± 0.097 |
| PRESCIENT | 0.408 ± 0.080 | 0.528 ± 0.061 | 0.517 ± 0.044 | 0.720 ± 0.083 | 0.277 ± 0.019 | 1.020 ± 0.075 |
| WFR-MFM | 1.898 ± 0.545 | 1.835 ± 0.475 | 1.598 ± 0.041 | 0.940 ± 0.203 | 0.184 ± 0.019 | 2.357 ± 0.248 |
| OT-MFM | 0.517 ± 0.090 | 1.014 ± 0.231 | 0.930 ± 0.234 | 0.320 ± 0.127 | 0.277 ± 0.107 | 2.046 ± 0.683 |
| OT-CFM | 0.466 ± 0.094 | 0.929 ± 0.290 | 0.775 ± 0.124 | 0.355 ± 0.151 | 0.161 ± 0.064 | 2.100 ± 0.552 |

scCouple (pretrained) − best published model, paired by seed

| | Watermelon | NOTCH1 wild type | NOTCH1 knockout | EMT | RENGE | MOSTA |
| --- | --- | --- | --- | --- | --- | --- |
| Best published model | PI-SDE | PRESCIENT | PI-SDE | OT-MFM | OT-CFM | PRESCIENT |
| Difference | −0.176 | −0.511 | −0.386 | −0.263 | −0.152 | −0.997 |
| 95% CI | [−0.272, −0.079] | [−0.647, −0.374] | [−0.636, −0.137] | [−0.640, 0.113] | [−0.314, 0.009] | [−1.185, −0.809] |

Six time courses chosen before any result and run with the protocol of Fig. 2a: the test cells of the first time point generate every later observed time point, and the energy distance between predicted and test cells is averaged over the later time points (lower is better). Methods as in Fig. 2a, retrained on the same encoder states. Best published model, the lowest mean among PI-SDE, PRESCIENT, WFR-MFM, OT-MFM and OT-CFM. Difference, scCouple (pretrained) minus that model, paired by seed, with a $t$ 95% confidence interval (CI) over the three seeds (2 degrees of freedom), which reflects training-seed variation only.

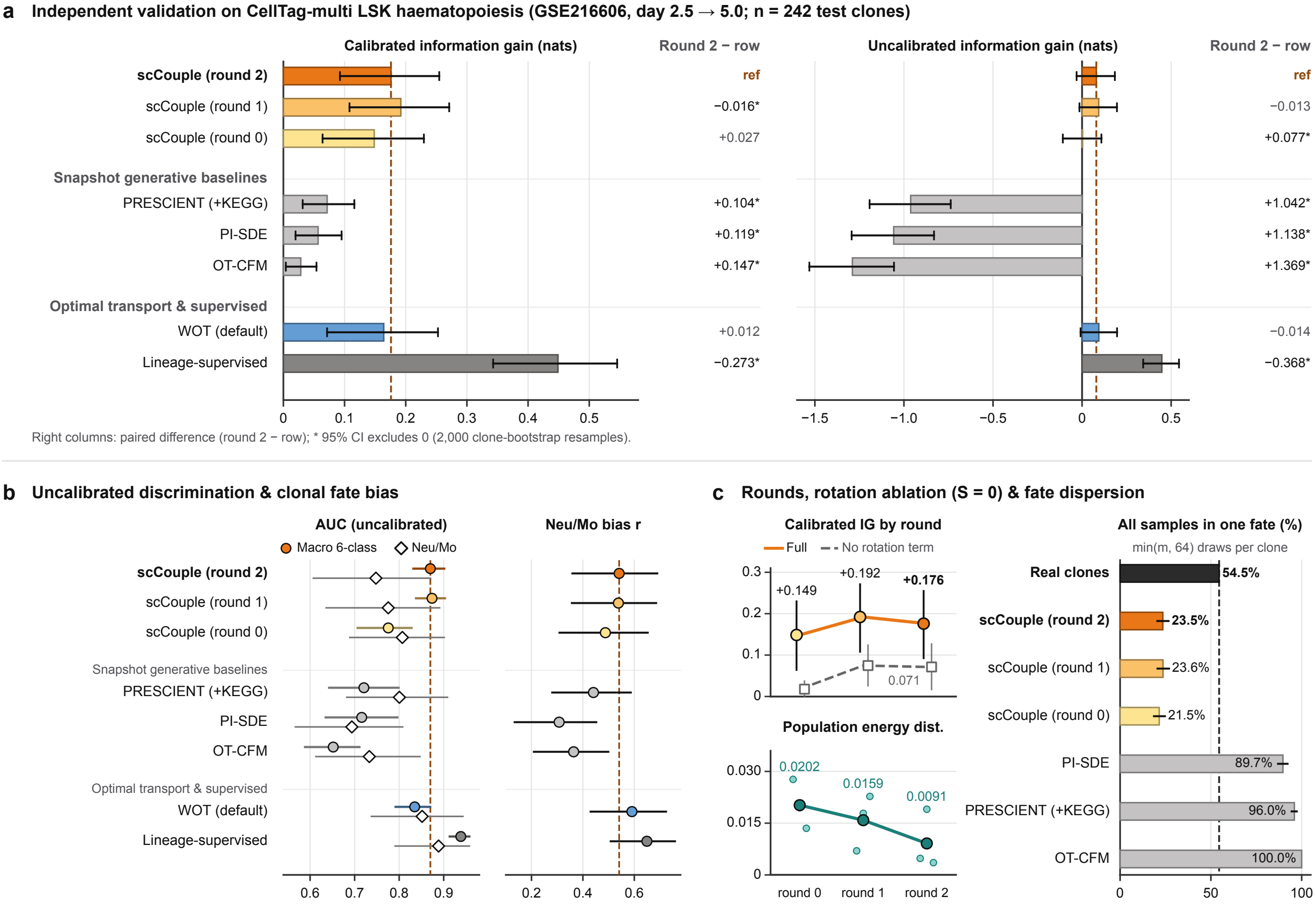



**Supplementary Fig. 1 | Independent validation on CellTag-multi LSK haematopoiesis excluded from pretraining (GSE216606).** All design choices for mouse $Lin^-Sca\text{-}1^+c\text{-}Kit^+$ (LSK) haematopoietic progenitors (dataset selection, standard scCouple architecture with rotation term $S$, frozen count-splitting encoder, validation-only $\lambda = 3$, barcode-free stopping rule selecting round 2, and primary day-5.0 endpoint) were fixed prior to single-shot test-clone scoring ($n = 242$ held-out test clones, $m \geq 2$, across six canonical fates; 110 disjoint validation calibration clones; 2,000 paired clone-bootstrap resamples; three seeds per trained model). **a**, Day-5.0 calibrated information gain (left) and uncalibrated information gain without lineage-barcode recalibration (right). Bars show seed means, error bars 95% clone-bootstrap CIs and right-hand columns paired differences (round 2 minus each row; asterisks mark 95% CIs excluding zero). **b**, Uncalibrated discrimination (macro six-class AUC, circles; neutrophil-versus-monocyte AUC, diamonds, $n = 204$ clones; left) and neutrophil–monocyte clonal fate-bias Pearson correlation $r$ ($n = 210$ clones; right). **c**, Left top, calibrated information gain across rounds 0, 1 and 2 for the full model (orange circles, 95% CIs) versus the secondary No rotation term ablation ($S = 0$, dashed grey squares; round 2 falls by 0.105 nats to 0.071, paired one-sided $P = 5.0 \times 10^{-5}$). Left bottom, day-5.0 population energy distance across rounds ($0.0202 \to 0.0159 \to 0.0091$, versus 0.067–0.169 for published generative baselines). Right, percentage of clones with all samples in one fate ($\min(m, 64)$ draws across rounds 0 to 2 and baselines; dashed line marks 54.5% in real test clones).

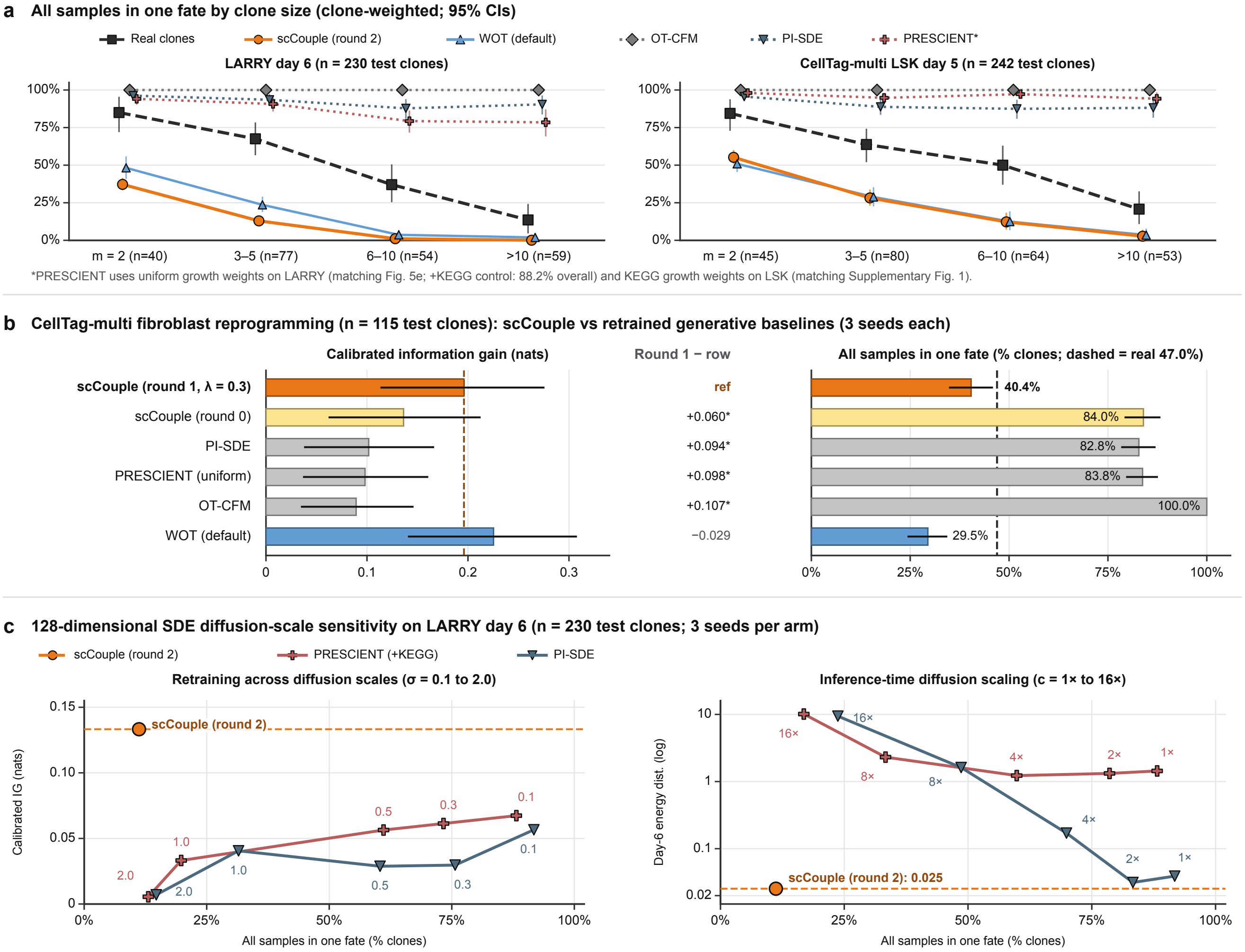



**Supplementary Fig. 2 | Clone-size-stratified fate dispersion, reprogramming generative baselines and 128-dimensional SDE diffusion-scale sensitivity.** **a**, Percentage of clones with all samples in one fate by clone size ($m = 2$, 3–5, 6–10 and $> 10$; clone-weighted with 95% bootstrap CIs) on LARRY day 6 ($n = 230$ clones; left) and CellTag-multi LSK day 5 ($n = 242$ clones; right). PRESCIENT uses uniform growth weights on LARRY (matching Fig. 5e; +KEGG control: 88.2% overall) and KEGG growth weights on LSK (matching Supplementary Fig. 1). Published generative baselines collapse at 78.5–100% across all strata, whereas scCouple tracks WOT's monotonic decline with clone size. **b**, CellTag-multi fibroblast reprogramming ($n = 115$ test clones): calibrated information gain (left; right column shows paired difference, round 1 minus each row, asterisks mark 95% CIs excluding zero) and clone-weighted percentage of clones with all samples in one fate (right; dashed line marks 47.0% in real test clones) comparing scCouple (round 1, $\lambda = 0.3$) against all three retrained published generative baselines (PI-SDE, PRESCIENT with uniform growth weights, and OT-CFM; three seeds each), alongside round 0 and WOT (default). **c**, 128-dimensional SDE diffusion-scale sensitivity on LARRY day 6 ($n = 230$ clones; three seeds per arm) comparing PRESCIENT (+KEGG) and PI-SDE against scCouple (round 2; orange dashed reference: calibrated IG 0.133, single-fate 11.2%, day-6 energy distance 0.025). Left, full retraining across diffusion scales ($\sigma = 0.1$ to 2.0) degrades calibrated information gain below the default scale at every increased $\sigma$ (monotonically for PRESCIENT (+KEGG) and across all increased scales for PI-SDE). Right, inference-time diffusion scaling ($c = 1\times$ to $16\times$) reduces single-fate collapse below 50% only at $8\times$–$16\times$, exploding day-6 population energy distance 64- to 399-fold (1.62–10.13 versus 0.025).
